# An integrated type VI secretion / type I fimbriae system coordinates attachment and secretion as part of a two-component-system-controlled bacterial lifestyle switch

**DOI:** 10.64898/2026.12.19.775443

**Authors:** Kira Götz, Natalie Roh, Katherine Pintor, Silvia Gonzalez Sierra, Daniel Schindler, Anke Treuner-Lange, Timo Glatter, Andreas Diepold

**Affiliations:** Department of Applied Biology, Institute of Applied Biosciences, Karlsruhe Institute of Technology (KIT), Karlsruhe, Germany; Department of Ecophysiology, Max Planck Institute for Terrestrial Microbiology, Marburg, Germany; Flow Cytometry and Imaging Facility, Max Planck Institute for Terrestrial Microbiology, Marburg, Germany; Center for Molecular Biology of Heidelberg University (ZMBH), Heidelberg University, Heidelberg, Germany; Max Planck Institute for Terrestrial Microbiology, Marburg, Germany; Core Facility for Mass Spectrometry and Proteomics, Max Planck Institute for Terrestrial Microbiology, Marburg, Germany

## Abstract

Type VI secretion systems (T6SS) allow bacteria to inject effector proteins into neighboring cells, but require direct contact with their targets. Attachment is therefore essential for effector injection, yet how bacteria coordinate secretion and attachment remains poorly understood. The single T6SS of *Yersinia enterocolitica* is encoded across two neighboring operons, both of which harbor type I fimbriae (T1F) genes. The system is inactive under standard laboratory conditions, but a spontaneous mutation in the histidine kinase of a two-component system leads to its constitutive expression and assembly. Beyond the integrated T6SS/T1F locus, this mutation strongly upregulates further attachment systems and drastically downregulates flagella and chemotaxis, indicating a switch from a motile, planktonic lifestyle to an adherent, secretion-active state. Electron and fluorescence microscopy revealed abundant extracellular fimbriae and a dense arrangement of T6SS structures. Proteomics analyses delineated the involved regulons and identified a secreted RNase-fold effector. As this genetic arrangement is conserved across diverse bacteria, the integration of secretion and attachment systems described here may represent a common strategy for adapting to changing conditions.

## Introduction

Bacteria can influence their surrounding with a variety of intricate secretion systems (Costa *et al*. 2015). One of the most widespread and versatile of these systems is the type VI secretion system (T6SS) (Pukatzki *et al*. 2006), a contractile nanomachine used by about a quarter of bacterial species (Allsopp and Bernal 2023; Unni *et al*. 2022) to manipulate surrounding cells (Cianfanelli *et al*. 2016; Wohlfarth *et al*. 2026). Assembly of the T6SS starts at the inner membrane (IM) with the formation of a membrane complex (TssJLM) and the attachment of a cytosolic baseplate (TssEFGK), onto which an extended sheath (TssBC) surrounding a tube (Hcp) capped by a spike (VgrG, PAAR) is assembled (**Fig. 1b**) (Cherrak *et al*. 2019). Rapid contraction of the sheath leads to the expulsion and injection into neighboring cells of the distal part of the tube and the spike structure, both of which can carry effector proteins. These effectors are often potent toxins, such as lipases and nucleases, whose function is inhibited in the attacker by co-encoded immunity proteins (Russell *et al*. 2014; Allsopp and Bernal 2023). Due to the generic nature of the T6SS firing mechanism, it can target a wide variety of cells, ranging from bacteria to animal and plant cells (Coulthurst 2013). In any case, however, these target cells have to be in direct contact with the attacking bacterium. Attachment to host cells therefore not only determines host specificity, but is obligatory for successful use of the T6SS. Despite this importance, little is known about the coordination and integration of type VI secretion and attachment.

**Fig. 1:**
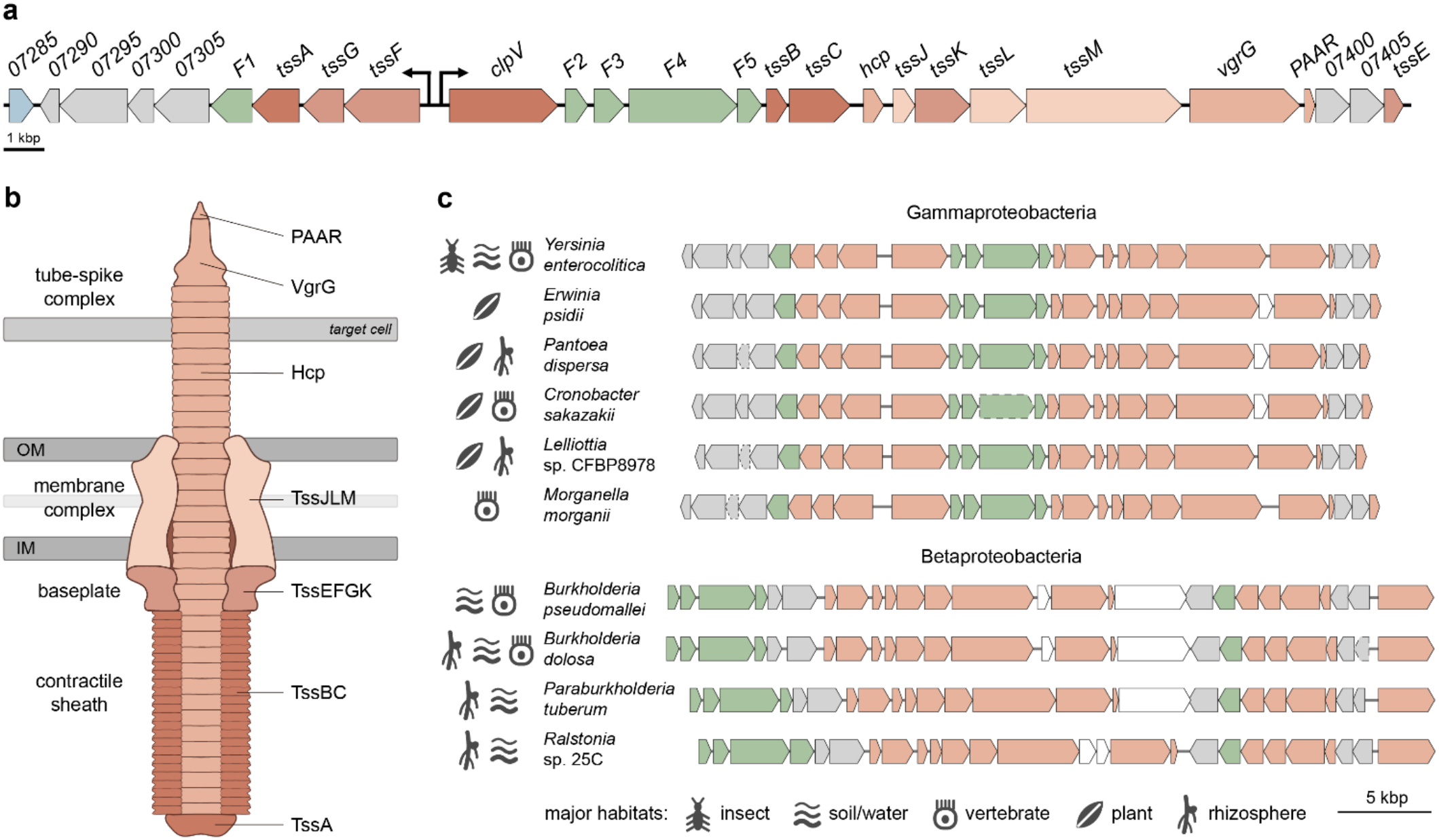
*Y. enterocolitica* features a joint T6SS/T1F gene cluster, which is conserved among various species. **a)** Schematic representation of the *Ye*T6SS/T1F gene cluster. Black arrows represent predicted promoters. Orange, T6SS core component genes; green, T1F genes; grey, uncharacterized genes (numbers correspond to NCBI locus tags in GenBank entry CP011286.1); blue, putative transcriptional regulator. **b)** Schematic representation of the T6SS in the contracted state structure. OM/IM, outer/inner membrane. **c)** Genetic organization of the T6SS/T1F locus in selected Gamma- and Betaproteobacteria identified by *Y. enterocolitica* ClpV homology search. Genes are drawn to scale and rows are aligned on *clpV* for upper panel. T6SS core component genes, T1F genes and conserved uncharacterized genes colored as above; genes with no counterpart in the reference locus in white. Dashed outline, pseudogene; short dashed outline, assignment by position; see methods. See **Suppl. Table 2** for additional information on gene conservation; **Suppl. Fig. 2** for assignment of genes in the Betaproteobacteria group.

All human pathogenic Yersiniae possess not only a type III secretion system, which is essential for virulence, but also one or several T6SSs. While multiple copies are present in *Y. pseudotuberculosis* (*Yptb*T6SS 1-4) and *Y. pestis* (*Yp*T6SS-A-C and E-G), *Y. enterocolitica* has one T6SS gene cluster (*Ye*T6SS), which includes all T6SS core components (Jaakkola *et al*. 2015; Yang *et al*. 2018). Interestingly, genes encoding for components of chaperone-usher type I fimbriae (T1F), proteinaceous filaments often used in cell attachment (Geibel and Waksman 2014), are interspersed within the two operons encoding for the *Ye*T6SS, as well as the most closely related *Yptb*T6SS 3 and *Yp*T6SS-E/F gene clusters. A similar arrangement has also been reported for T6SS gene clusters in the opportunistic pathogens *Citrobacter rodentium* (CTS1) and *Enterobacter cancerogenus* (Petty *et al*. 2010; Gueguen and Cascales 2013; Peng *et al*. 2024). The conserved order of T6SS and fimbrial genes in these systems suggests a common evolutionary origin. The presence of the T6SS/T1F system as the only T6SS makes *Y. enterocolitica* a highly suitable model organism to study the role of this system in native environments.

In this study, we investigated the conserved connection between T6SS and adhesion in *Y. enterocolitica* and identified a two-component system (TCS) that regulates the expression of the T6SS and co-encoded T1F. A single nucleotide change in the TCS histidine kinase leads to hyperpiliation and assembly of multiple T6SS per bacterium, which secrete a previously undescribed RNase-fold effector protein. We discovered that beyond this phenotype, which is mediated by an T6SS/T1F-adjacently encoded transcription factor, the active TCS also significantly upregulates adhesion factors encoded elsewhere in the genome, while strongly repressing motility and chemotaxis. Taken together, our findings indicate that genetic integration of adhesion and secretion by a T6SS/T1F system is part of a conserved TCS-mediated lifestyle switch from a motile, T6SS-negative state to an adhesive T6SS-positive state.

## Results

### *Y. enterocolitica* encodes a combined T6SS/T1F secretion/adhesion system

The human pathogenic bacterium *Yersinia enterocolitica* encodes a single T6SS gene cluster (locus tags XM56_07290-XM56_07410), which is organized in two operons (**Fig. 1a**). The gene cluster comprises 25 genes, encoding the highly conserved T6SS core components TssA-M and PAAR (**Fig. 1b**), six genes of unknown function (XM56_07290-07305; 07400-07405) and five genes associated with a chaperone-usher type I fimbrial system (F1-5). Type I fimbriae (T1F) are typically composed of hundreds of FimA subunits forming a helical rod at whose end the adhesin FimH is connected via the adaptor proteins FimF/G, which share the FimA immunoglobulin fold. The outer membrane usher protein FimD and the periplasmic chaperone FimC are required for assembly of the fimbriae (Giese *et al*. 2023; Hospenthal *et al*. 2017; Zeiner *et al*. 2012). To investigate the identity of the F1-F5 proteins, we performed BLASTp and HHPred analyses. These analyses supported the assignment of F1, F3 and F4 as FimH-, FimC- and FimD-like proteins, respectively, whereas F2 and F5 were assigned as FimA/F-like proteins, indicating a complete set of T1F genes (**Suppl. Table 1**). Notably, these fimbrial genes are interspersed in both T6SS operons, indicating a direct genetic integration of the two usually distinct systems.

To assess how widely this arrangement extends, we identified homologues of *Y. enterocolitica* ClpV across 200 species and retrieved and annotated the complete genomic region around each T6SS cluster gene by gene (see Methods). A complete set of T1F genes is integrated into or directly adjoined to the T6SS cluster in 101 of these species, spanning 28 genera of Gamma- and Betaproteobacteria (**Suppl. Table 2**). Within each class the two gene sets are arranged in the same order throughout, with the T6SS core genes complete in every fully recovered locus, which highlights that the integrated T6SS/T1F locus is not a feature of individual strains but a conserved genetic unit (**Fig. 1c**).

The organisms carrying this locus are remarkably diverse in lifestyle and habitat. Besides *Y. pseudotuberculosis* (T6SS-3), *Y. pestis* (T6SS-E/F) and the opportunistic pathogens *Enterobacter cancerogenus* and *Citrobacter rodentium* (Cts1) (**Suppl. Fig. 1**), it is present in apathogenic *Y. mollaretii*, plant pathogens such as *Erwinia psidii*, but also the aphid-associated *Erwinia aphidicola*, the seed and rhizosphere colonizer *Pantoea dispersa*, the plant- and food-borne *Cronobacter sakazakii* and the floral nectar colonizer *Rosenbergiella gaditana*, as well as in the soil bacterium *Burkholderia pseudomallei*, the rhizosphere-associated *Burkholderia dolosa* and the root-nodule symbiont *Paraburkholderia tuberum*. The locus thus occurs across bacteria that colonize soil and water, plant surfaces and roots, insects, and the vertebrate gut, and in species ranging from obligate pathogens to plant symbionts. The betaproteobacterial loci, mostly *Burkholderia* and *Paraburkholderia*, contain the same genes, with the exception of XM56_07290, in joint operons as their gammaproteobacterial counterparts, but in a different arrangement, with the fimbrial genes abutting the T6SS cluster rather than interspersed within it (**Fig. 1c, Suppl. Fig. 2**).

To investigate the function and physiological role of the combined T6SS/T1F gene cluster in *Y. enterocolitica*, we chromosomally fused the small contractile sheath subunit TssB to the fluorescent protein mCherry. This generated a T6SS reporter strain that enabled us to monitor T6SS expression and assembly via fluorescence microscopy (Basler *et al*. 2012). However, analysis of the resulting *Y. enterocolitica* TssB-mCherry reporter strain revealed no T6SS expression under standard cultivation conditions (**Suppl. Fig. 3a**). We therefore tested a range of environmental conditions previously reported to activate T6SSs in other bacterial species, including altered pH and salt concentration, addition of membrane- and cell wall-targeting antibiotics, and different temperatures. None of the tested conditions resulted in detectable T6SS expression in more than 2% of the cells (**Suppl. Fig. 3b**), indicating that the *Y. enterocolitica* T6SS/T1F system is not efficiently expressed or activated under these conditions.

Further analysis revealed that an HTH-domain-containing transcription factor (XM56_07285) is encoded directly upstream of operon 1 (**Fig. 1a, Suppl. Fig. 3c**). As transcription factors are frequently located adjacent to the genes they regulate, we investigated whether XM56_07285, subsequently termed TsaR for **T**ype **s**ix **a**ctivity **R**egulator, contributes to T6SS/T1F activation. We therefore expressed the gene from an inducible expression vector in the TssB-mCherry reporter strain. Fluorescence microscopy indicated that TsaR overexpression increased T6SS/T1F expression (**Suppl. Fig. 3d**), which was further supported by proteome analysis (**Suppl. Fig. 3e, Suppl. Table 3**). Fluorescence intensity was notably heterogeneous across the population, with a small subset of cells in some experiments exhibiting markedly higher fluorescence than the rest of the population. In these highly fluorescent cells, elongated structures resembling extended T6SS sheaths were observed (**Suppl. Fig. 3d**), indicating T6SS sheath assembly.

To enrich and isolate these highly fluorescent cells, we subsequently performed fluorescence-activated cell sorting (FACS) using the TssB-mCherry reporter strain expressing TsaR (**Fig. 2a**). Following sorting, we isolated a single colony that exhibited constitutive T6SS expression and a high number of assembled T6SS sheaths per cell, clearly visible in fluorescence micrographs (**Fig. 2b**). We designated this strain T6SS* and used it for further analyses. Notably, the constitutive assembly of the T6SS was maintained in the absence of induction of *tsaR* expression *in trans* (**Fig. 2b**), indicating that the phenotype is independent of TsaR overexpression.

**Fig. 2:**
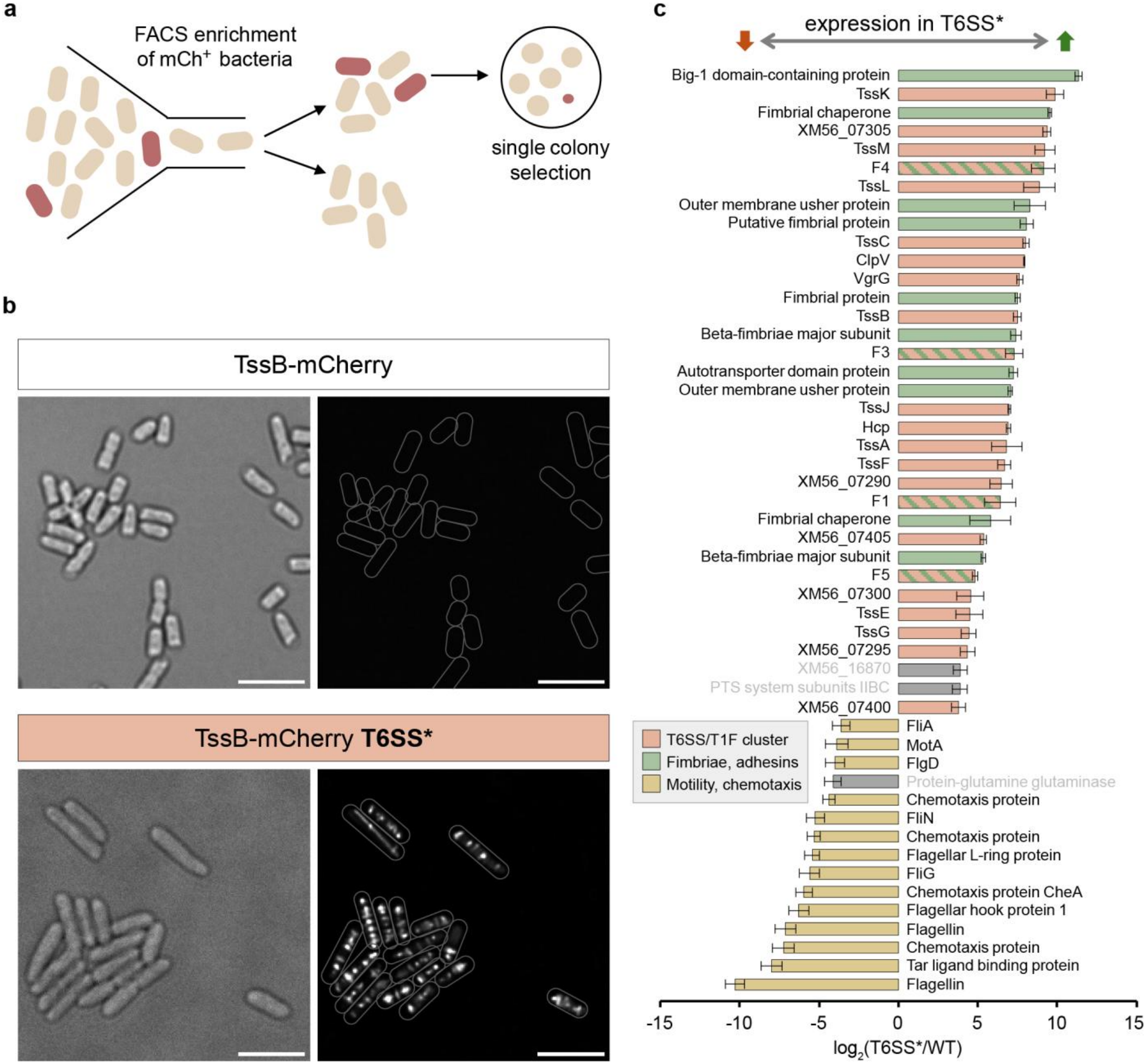
Isolation of a constitutive T6SS-active strain by fluorescence-activated cell sorting (FACS) **a)** Schematic representation of FACS workflow. **b)** Fluorescence microscopy of TssB-mCherry labeled WT and FACS isolated T6SS* strain, showing high T6SS expression and assembly in T6SS*. Both strains include the pBAD::TsaR plasmid; TsaR expression is not induced. Scale bar: 5 µm. **c)** Proteomics analysis of T6SS* compared to WT showing upregulation of the T6SS/T1F system and other fimbrial/adhesion proteins, while motility- and chemotaxis-associated proteins were significantly downregulated. Graph includes all proteins with ≥3 detected peptides and >8-fold up- or downregulation with *p*<0.01; see **Suppl. Table 4** for numerical values.

Proteomic comparison of the T6SS* strain with the WT strain revealed significant upregulation of all detected T6SS and T1F proteins encoded within the T6SS/T1F gene cluster. Interestingly, proteins associated with additional fimbrial and adhesion systems outside the cluster were also strongly upregulated, whereas proteins involved in motility and chemotaxis were significantly downregulated (**Fig. 2c**). Among the most strongly upregulated proteins was a Big-1 (bacterial immunoglobulin-like) domain-containing protein, a domain class typically found in surface-exposed adhesins, suggesting that the switch extends beyond the T6SS-associated fimbrial system to a broader adhesive program.

Together, these changes suggest a global shift in the T6SS* population from a motile lifestyle towards a more sessile, adhesion-associated and T6SS-active state.

### The T6SS/T1F cluster is regulated by the TsaS/TsaA two-component system

To identify the genetic basis underlying the constitutive T6SS/T1F-positive phenotype of the T6SS* strain, we performed whole-genome sequencing of the T6SS* and WT strains. In total, eleven single-nucleotide variants (SNVs) were identified in the T6SS* strain (**Table 1**). Eight SNVs were located within transposase-encoding regions, one within a 23S rRNA gene, one in an intergenic region, and one within the open reading frame (ORF) of an EvgS/BvgS-like histidine kinase (*XM56_07640*). The latter SNV resulted in the substitution of alanine 578 to threonine (A578T) (**Fig. 3a**).

**Table 1:**
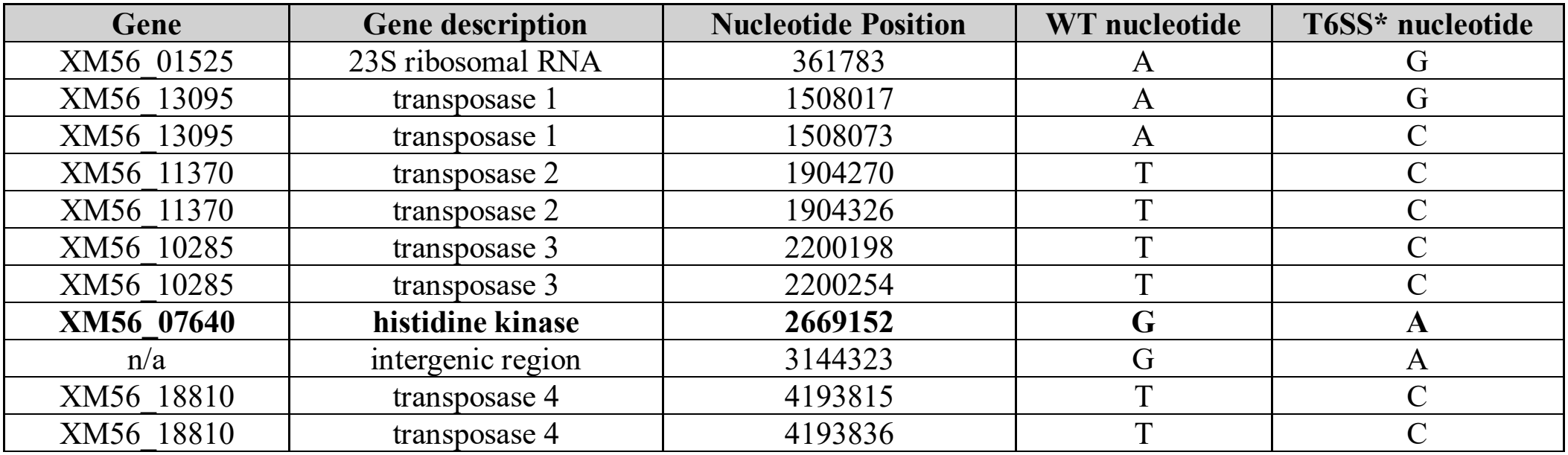
Single-nucleotide differences between the WT and T6SS* genomes. Single-nucleotide differences were identified by whole-genome alignment using Mauve (2.4.0) under default parameters. Genomic positions correspond to the nucleotide coordinates of the WT genome.

**Fig. 3:**
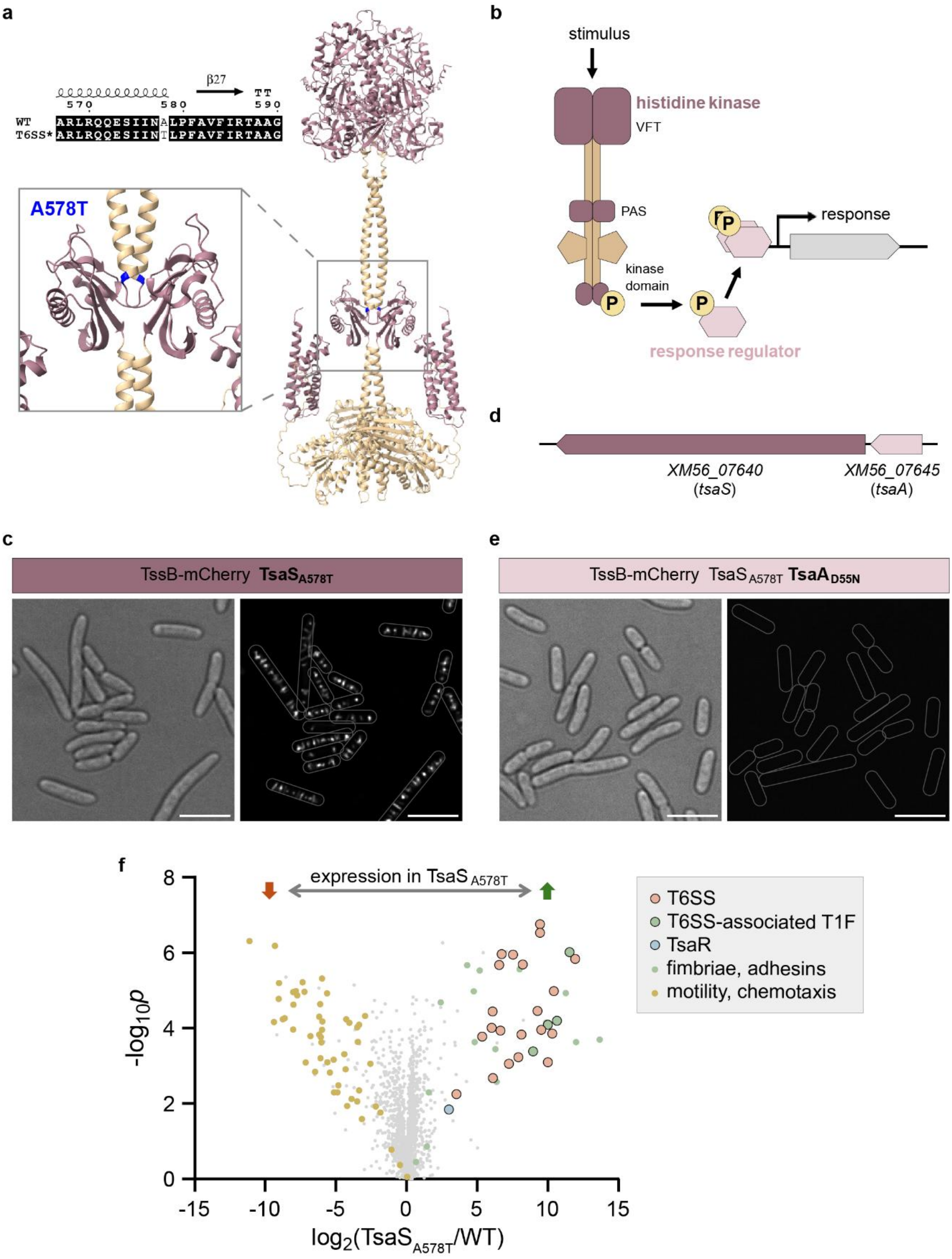
A point mutation in the histidine kinase TsaS is responsible for the T6SS* phenotype. **a)** Amino acid sequence alignment of TsaS in the WT and T6SS* strain shows a missense mutation that leads to a replacement of alanine by threonine at position 578. AlphaFold3 prediction of TsaS dimer including A578T substitution in the histidine kinase PAS domain. **b)** Schematic representation of a two-component signaling system. Sensing of a stimulus with the venus flytrap domain (VFT) leads to autophosphorylation of the histidine kinase. The phosphoryl group is passed to its cognate response regulator, which can then regulate gene expression (adapted from Cruz-Bautista *et al*. 2023). **c)** Brightfield and fluorescence microscopy of the TssB-mCherry labeled TsaS_A578T_ strain reveals that the A578T substitution is responsible for the T6SS* phenotype. Scale bar: 5 µm. **d)** Genetic organization of the histidine kinase TsaS and its putative response regulator TsaA. **e)** Brightfield and fluorescence microscopy of TssB-mCherry labeled TsaS_A578T_ TsaA_D55N_ strain suggests that phosphorylation of TsaA is required for T6SS activation, indicating that the TsaS/A TCS is a main regulator of the T6SS/T1F system. Scale bar: 5 µm. **f)** Volcano plot of proteomics analysis of TsaS_A578T_ compared to WT shows upregulation of T6SS/T1F proteins as well as other fimbrial and adhesin proteins, and concurrent downregulation of motility and chemotaxis proteins.

Histidine kinases can be part of two-component signaling systems (TCS), in which they sense environmental or intracellular signals leading to their autophosphorylation, followed by the transmission of the phosphoryl group to a cognate response regulator. Phosphorylated response regulators can then modulate the expression of target genes in response to the sensed signal (**Fig. 3b**) (Moon *et al*. 2017; Sen *et al*. 2017). The A578T substitution identified in the EvgS/BvgS-like histidine kinase in the T6SS* strain is located directly upstream of a predicted PAS domain, a motif shown to play an important role in sensing and transmission of the signal sensed by these histidine kinases (Dupré *et al*. 2013; Johnson *et al*. 2014), suggesting that this mutation may affect signal sensing or transmission.

To determine whether the A578T substitution is responsible for the constitutive T6SS/T1F phenotype, we introduced the A578T substitution into the ORF of the histidine kinase gene in the original *Y. enterocolitica* TssB-mCherry T6SS reporter strain using two-step allelic exchange. The resulting TsaS_A578T_ strain displayed the same constitutive T6SS expression and assembly phenotype as the FACS-isolated T6SS* strain, demonstrating that the A578T substitution is sufficient to confer constitutive T6SS expression and assembly (**Fig. 3c**). The majority of T6SS assemblies were static over several minutes, although individual contraction events were observed (**Suppl. Fig. 4a**). These findings identify the histidine kinase as a key regulator of the T6SS/T1F gene cluster, and we therefore designated it **T**ype **s**ix **a**ctivity **S**ensor kinase (TsaS).

Genomic analysis revealed that *tsaS* is encoded in an operon together with a response regulator-like protein (XM56_07645) containing an N-terminal receiver domain and a C-terminal helix-turn-helix DNA-binding domain (**Fig. 3d, Suppl. Fig. 5**). The putative response regulator displays a ∼46% amino acid sequence identity with the fimbrial regulator FimZ found in *Escherichia coli* and *Salmonella enterica* (**Suppl. Fig. 5**). The aspartate residue at position 56 in *S. enterica* serves as the phosphorylation site (Zeiner *et al*. 2012), which aligns with aspartate 55 of the putative response regulator in *Y. enterocolitica* (**Suppl. Fig. 5**). Thus, to investigate whether this response regulator-like protein functions as the cognate response regulator of TsaS, we substituted the aspartate residue at position 55 of the protein with asparagine (D55N) in the TsaS_A578T_ background. The resulting strain showed no T6SS assembly, indicating that phosphorylation of the response regulator is required for TsaS-dependent T6SS/T1F activation (**Fig. 3e**). We therefore designated this response regulator **T**ype **s**ix **a**ctivity **A**ctivator (TsaA). Together, these results identify TsaS/TsaA as a two-component regulatory system controlling T6SS activation.

Proteomics analysis of the TsaS_A578T_ strain revealed that the activation of the TsaS/TsaA two-component system in this strain led to a pleiotropic, but highly specific response similar to the one observed in T6SS*: In addition to the upregulation of T6SS and T1F-associated proteins, proteins associated with other fimbrial and adhesion systems were strongly upregulated, whereas proteins involved in motility and chemotaxis were downregulated (**Fig. 3f, Suppl. Table 5**). In line with the microscopy results (**Fig. 3e**), removal of the TsaA phosphorylation site in the TsaS_A578T_ background largely restored WT expression levels in the proteomics analysis (**Suppl. Fig. 5c, Suppl. Table 5**). The levels of TsaS and TsaA themselves were not strongly affected by either of the mutations, indicating that the observed phenotypes were not caused by differences in expression or stability of the proteins (**Suppl. Table 5**). Taken together, TsaS/TsaA activation recapitulates the global proteomic switch observed in the T6SS* strain, suggesting that this two-component system controls the transition from a motile state towards a sessile, adhesive and T6SS-active state in *Y. enterocolitica*.

### The T6SS/T1F-adjacent transcription factor TsaR is required for T6SS/T1F expression, but not sufficient for full expression and assembly

Interestingly, TsaR was also upregulated ∼8-fold in the TsaS_A578T_ strain compared with the WT (**Fig. 3f, Suppl. Table 5**). Since direct TsaR overexpression in the WT background only resulted in a relatively moderate increase in T6SS/T1F expression and almost no T6SS assembly (**Suppl. Fig. 3de**), we investigated whether TsaR acts downstream of the TsaS/TsaA two-component system. Deletion of *tsaR* in the TsaS_A578T_ background completely abolished T6SS/T1F expression, which was restored by *tsaR* complementation *in trans* (**Fig. 4a**). Proteomic analysis of the TsaS_A578T_ Δ*tsaR* strain further showed that deletion of *tsaR* primarily affected proteins encoded within the T6SS/T1F gene cluster, while the additional fimbrial, adhesion- and motility-associated proteins differentially regulated in the TsaS_A578T_ strain remained largely unaffected (**Fig. 4b**). These findings indicate that TsaR is specifically required for the TsaS/TsaA-dependent activation of the T6SS/T1F cluster and support a hierarchical regulatory model in which TsaS/TsaA controls the cellular state required for TsaR-dependent activation of the T6SS/T1F gene cluster.

**Fig. 4:**
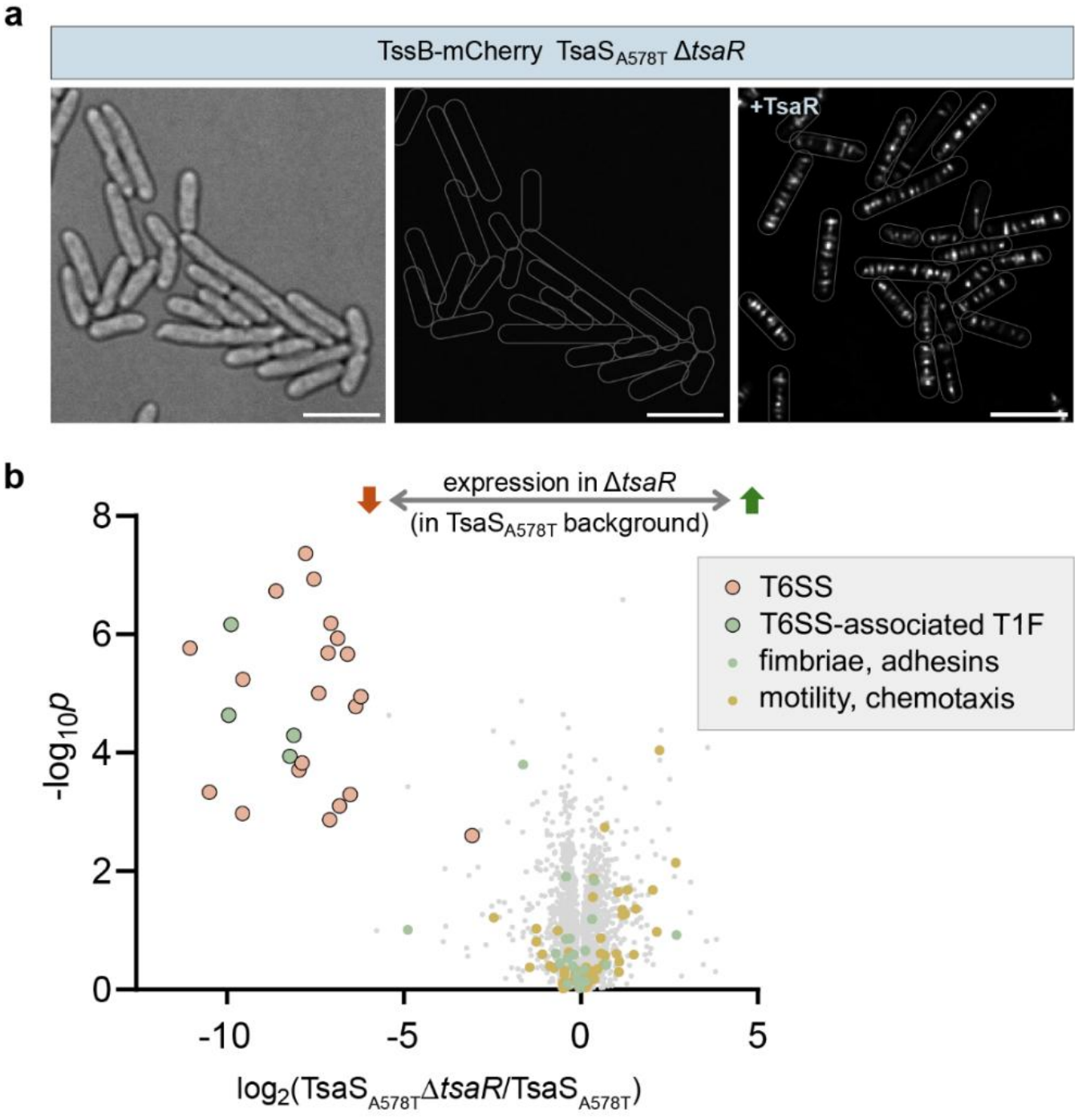
TsaR is required for T6SS/T1F expression in the TsaS_A578T_ strain. **a)** Brightfield and fluorescence microscopy of TssB-mCherry in TsaS_A578T_ Δ*tsaR* and upon *tsaR* complementation *in trans*; Scale bar: 5 µm. **b)** Proteomics comparison of TsaS_A578T_ Δ*tsaR* and TsaS_A578T_ indicating that TsaR specifically regulates expression of the T6SS/T1F operons.

### T6SS expression and assembly depend on growth phase, pH and temperature

Fluorescence microscopy of the TsaS_A578T_ strain showed that activation of the TsaS/TsaA TCS results in T6SS expression and assembly under standard laboratory conditions at 28°C during exponential growth. To further characterize the temporal dynamics, we performed a plate-reader time-course experiment and time-lapse microscopy at different time points and corresponding cell densities over 8-10 h. Both T6SS expression and assembly were already detectable 1 h after inoculation at an OD_600_ of approximately 0.13. Between 1.5 and 4 h of cultivation (OD_600_ 0.2–0.9), cells frequently contained multiple assembled T6SSs; the plate-reader measurements revealed a maximum in TssB expression after approximately 4 h. After 5 h of cultivation, corresponding to an OD_600_ of approximately 2, both the number of assembled T6SSs per cell and T6SS expression decreased (**Fig. 5ab**). These results indicate that T6SS/T1F expression and T6SS assembly are growth-phase dependent, with maximal expression and assembly occurring throughout the exponential growth phase. As culture density and cultivation time co-varied in these experiments, this response could be either growth-phase-intrinsic or a response to cell density.

**Fig. 5:**
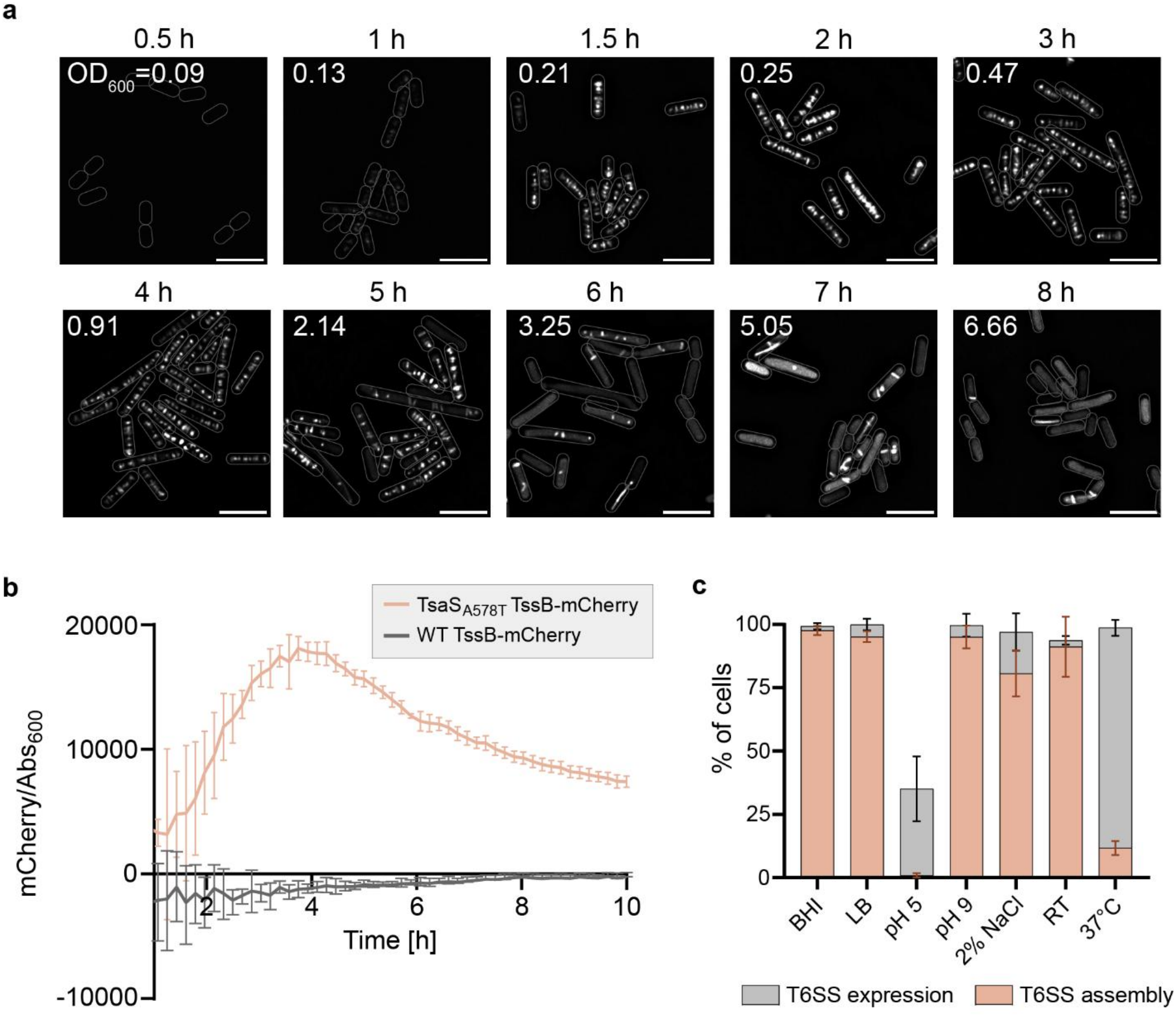
Expression and assembly of the T6SS depend on growth phase, pH and temperature. **a)** Fluorescence micrographs of TssB-mCherry TsaS_A578T_ at different time points (corresponding culture densities, OD_600_, indicated). Scale bar: 5 µm. **b)** T6SS expression analysis over time in WT and TsaS_A578T_ strain backgrounds. **c)** Fraction of TsaS_A578T_ cells expressing or assembling the T6SS at various conditions, including cultivation in BHI medium and LB medium at standard conditions (pH 7, 1% NaCl) and under the indicated conditions. Cells were classified in five different fields of view in three different experiments for all samples. Error bars indicate standard deviation between biological replicates.

We next investigated the influence of environmental conditions on T6SS expression and assembly. Under standard conditions (BHI or LB medium (pH 7, 1% NaCl) at 28°C), T6SS expression was detected in all cells, more than 90% of which contained assembled T6SSs. At pH 5, the proportion of T6SS-expressing cells decreased to approximately 30% and no assembled T6SSs were observed. In contrast, incubation at pH 9 did not affect T6SS expression and assembly. Increased NaCl concentrations (2%) resulted in a slight reduction in the proportion of cells containing assembled T6SSs (**Fig. 5c, Suppl. Fig. 4b**). Interestingly, at 37°C, only a low fraction of the cells displayed assembled T6SSs, although TssB was expressed in all cells. Thus, under the conditions tested, elevated temperature specifically lowered T6SS assembly, whereas low pH resulted in decreased T6SS expression.

### The TsaS_A578T_ strain shows decreased motility and is highly piliated

The proteomic analysis of the TsaS_A578T_ strain revealed significant downregulation of proteins involved in motility and chemotaxis. To determine whether this proteomics phenotype was reflected at the cellular level, we performed a swimming motility assay comparing the TsaS_A578T_ strain with the WT. A TsaS_A578T_ Δ*tssE* strain was included to determine whether the changes are dependent on T6SS assembly. TssE is an essential component of the T6SS baseplate, and its deletion abolishes T6SS assembly and activity (Basler *et al*. 2012; Brunet *et al*. 2013) (**Suppl. Fig. 6**). Consistent with the proteomics data, the TsaS_A578T_ strain exhibited strongly reduced swimming motility compared to the WT (**Fig. 6a**). This reduction in motility was retained in the TsaS_A578T_ Δ*tssE* strain, demonstrating that the motility phenotype is independent of T6SS assembly and activity.

**Fig. 6:**
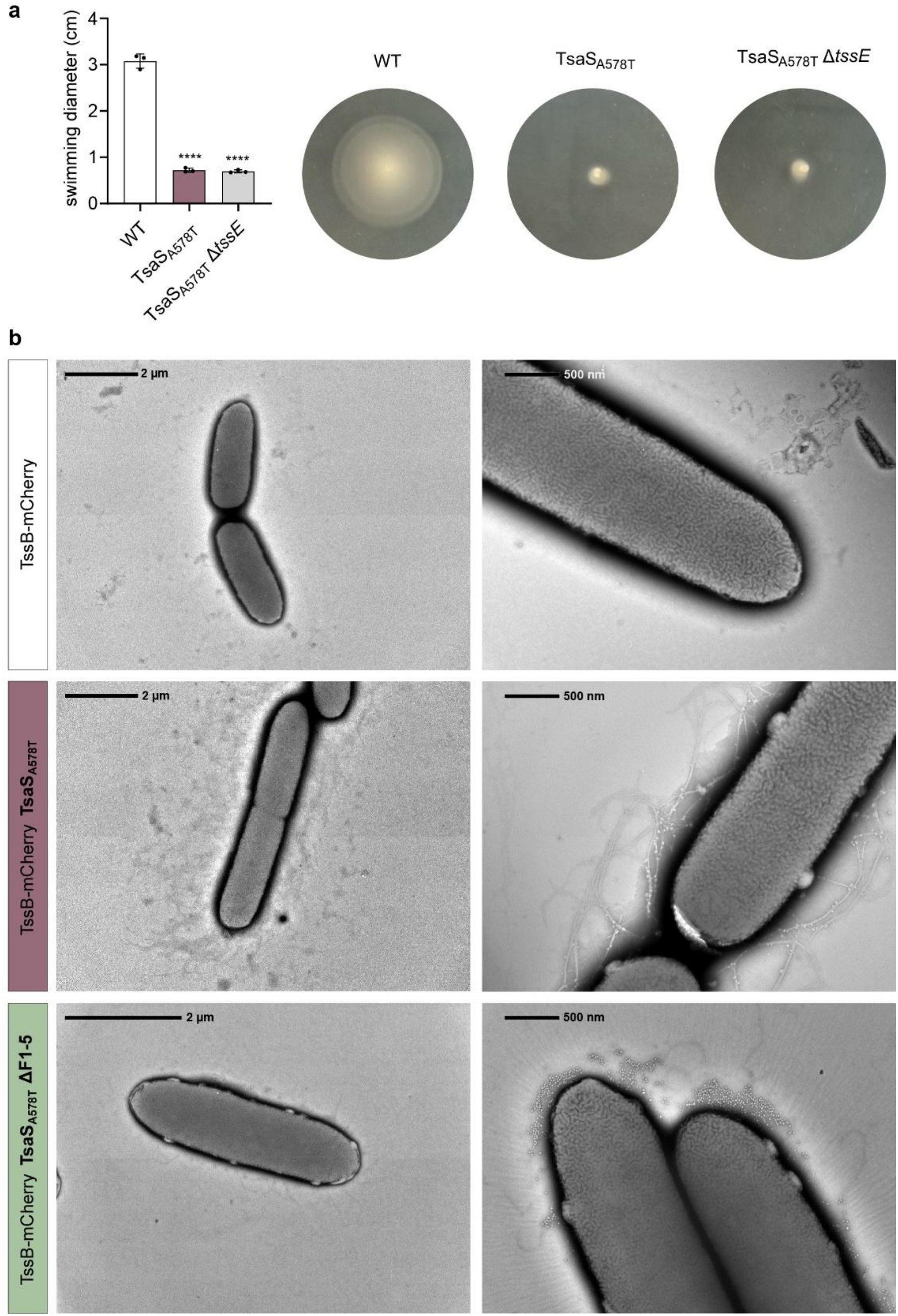
The TsaS_A578T_ strain is non-motile and highly piliated on its cell surface. **a)** Swimming motility assay of WT, TsaS_A578T_ and TsaS_A578T_ *ΔtssE* strains on 0.3% semi-solid agar plates, showing increased diameter for WT only. Pictures were taken after incubation for 24 h at 28°C. ****, *p*<0.0001.**b)** TEM analysis of indicated strains showing strong TsaS_A578T_-dependent piliation, which is reduced in the absence of the T6SS-associated fimbrial genes (ΔF1-5). Samples negative-stained with Nano-W^®^. Scale bars, 2 µm (left), 0.5 µm (right).

The proteomic analysis also showed a strong upregulation of fimbrial and adhesion proteins associated with the T6SS/T1F cluster and other attachment systems. To determine whether this increased abundance was accompanied by assembly of fimbriae on the cell surface, we analyzed the TsaS_A578T_ and WT strains by transmission electron microscopy (TEM). The TsaS_A578T_ strain displayed long filamentous structures all around the cell surface, consistent with assembled T1F, whereas no extracellular appendages were observed on WT cells (**Fig. 6b**). Notably, a strain lacking the T6SS-associated fimbrial genes (F1-F5 in **Fig. 1a**) shows a visibly reduced overall piliation, indicating that the co-encoded T1F is an important, but not the only attachment factor controlled by the TCS-based switch (**Fig. 6b**).

### The *Yersinia enterocolitica* T6SS secretes a BECR-fold effector with antibacterial activity

In addition to the intracellular proteome, we analyzed the secretome of the TsaS_A578T_ strain to assess T6SS functionality and identify potential secreted substrates. As expected, T6SS components, proteins associated with the T6SS-associated T1F system and other fimbrial systems, were upregulated in the supernatant. To discriminate T6SS-dependent secretion from effects caused by cell lysis, we further tested the presence of these proteins in the supernatant of the T6SS secretion-negative strain TsaS_A578T_ Δ*tssE*. Interestingly, besides Hcp, a previously uncharacterized protein, XM56_08150, was also detected exclusively in the TsaS_A578T_ secretome, indicating that the secretion is dependent on T6SS assembly and activity (**Fig. 7ab, Suppl. Table 6**). We therefore tentatively designated XM56_08150 as *Y. enterocolitica* **t**ype **s**ix **e**ffector **1** (*Ye*Tse1, termed Tse1 from here on for simplicity). Structural prediction revealed a C-terminal fold consisting of an α-helix followed by four antiparallel β-strands, resembling the BECR (Barnase/EndoU/Colicin E5-D/RelE) fold (Zhang *et al*. 2012; Gucinski *et al*. 2019; Gerdes 2025) (**Fig. 7c**). As this structural fold is characteristic of ribonucleases, the C-terminal domain of Tse1 may represent an RNase toxin.

**Fig. 7:**
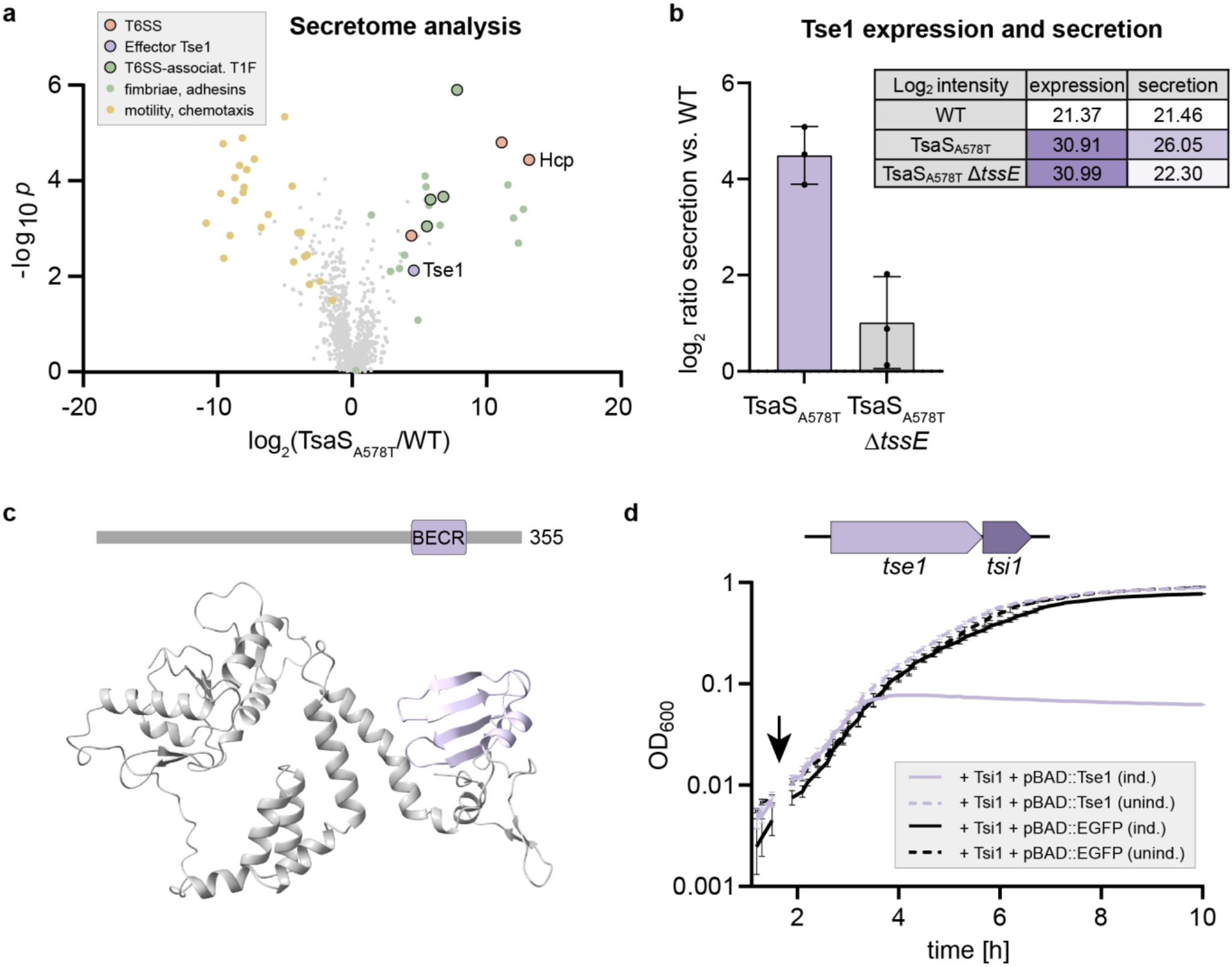
T6SS-dependent secretion and bacteriostatic activity of a BECR-fold effector, Tse1. **a)** Volcano plot of secretome analysis of TsaS_A578T_ compared to WT. Proteins with clear T6SS-dependent secretion (intensity >10-fold decreased in Δ*tssE* in TsaS_A578T_ strain background, see **Suppl. Table 6** for details), Hcp and Tse1 (XM56_08150) are indicated. **b)** Left, relative Tse1 secretion levels in the indicated strains. Right, expression and secretion of Tse1 in WT, TsaS_A578T_ and TsaS_A578T_ Δ*tssE* (see **Suppl. Tables 5, 6** for details). Absence of TssE specifically reduces secretion of Tse1. **c)** Structural prediction of Tse1 (AlphaFold3); BECR-fold RNase domain highlighted in light purple. **d)** Top, genetic organization of Tse1 and Tsi1. Bottom, growth curves showing effect of Tse1 expression in *E. coli* constitutively expressing Tsi1. Arrow denotes the timepoint of induction of expression of Tse1 and EGFP (used as control) by addition of 0.2% arabinose; note that the curves for induced (“ind.”) and uninduced (“unind.”) control and uninduced Tse1 partially overlap. *n*=3, error bars denote standard deviation, which is too small to display where not visible.

T6SS effectors are usually encoded together with cognate immunity proteins that protect the producing cell from self-intoxication. Directly upstream of *tse1*, the gene *XM56_08145* encodes a protein with predicted similarities to nucleic acid-mimicking proteins (**Suppl. Fig. 7a**). These proteins are characterized by a strong negative electrostatic surface potential, which can mimic that of nucleic acids (Wang *et al*. 2014). Based on its genomic proximity and predicted structural properties, we hypothesized that *XM56_08145* encodes the cognate immunity protein of Tse1 and designated it **t**ype **s**ix **i**mmunity protein **1** (Tsi1). AlphaFold3-based structural prediction supported this hypothesis, indicating an interaction between Tse1 and Tsi1, in which Tsi1 binds to the C-terminal predicted RNase domain of Tse1, with a high-confidence ipTM score of 0.91 (**Suppl. Fig. 7b**).

To test the antibacterial activity of Tse1, we first performed interbacterial competition assays between *Y. enterocolitica* and *E. coli*. Recipient survival was reduced in competition with the TsaS_A578T_ strain compared with the Δ*tssE* control, and was unaffected by deletion of the fimbrial genes. However, the difference was not statistically significant and therefore insufficient to establish T6SS-mediated antagonism under the conditions tested (**Suppl. Fig. 8**). We therefore turned to a heterologous toxicity assay in *E. coli*. Initial attempts to clone *tse1* into the arabinose-inducible expression vector pBAD-His B repeatedly failed, suggesting that basal expression of Tse1 already inhibits growth of *E. coli*. We therefore cloned *tsi1* into the pACYC184 plasmid under the control of a constitutive promoter and introduced this plasmid into *E. coli* Top10. Using this constitutive Tsi1-expressing strain, we were subsequently able to construct a pBAD::*tse1* expression vector, further supporting the role of Tsi1 as Tse1 immunity protein.

Induction of Tse1 expression in this background resulted in an abrupt inhibition of bacterial growth after 90-120 minutes (**Fig. 7d**). Both the optical density and the number of viable bacteria, as determined by the colony-forming units (**Suppl. Fig. 7c**), remained fairly stable after this point, in line with a pronounced bacteriostatic activity. In combination with its T6SS-dependent presence in the culture supernatant, this effect supports the assignment of Tse1 as a T6SS-secreted effector.

## Discussion

Type VI secretion systems (T6SS) represent powerful molecular weapons in bacterial competition and virulence. Since successful T6SS-mediated attack relies on physical attachment to target cells, coordination between attachment structures and the T6SS machinery appears essential. Indeed, expression of T6SS and attachment genes, including type 1 fimbriae (T1F), is frequently co-regulated: *Klebsiella pneumoniae* employs its T6SS for interbacterial competition within host microbiota while simultaneously inducing T1F expression, which facilitates host cell adherence, invasion, and colonization (Hsieh *et al*. 2019). Similarly, T1F expression is diminished in T6SS mutants of avian pathogenic *E. coli* (De Pace *et al*. 2010), and the *Proteus mirabilis* transcription factor MrpJ coordinately regulates T6SS transcription alongside multiple fimbrial genes, all contributing to *P. mirabilis* pathogenesis (Debnath *et al*. 2018). However, in none of these cases is the precise regulatory wiring fully elucidated.

Against this backdrop, the integrated *Y. enterocolitica* T6SS/T1F system presents a particularly compelling case. Genes encoding a genetically complete T1F system are embedded within the two operons encoding a complete T6SS. Specifically, four of five genes within the cluster clearly correspond to FimA, C, D, and H, with an additional FimA-like gene potentially fulfilling the role of FimG/F - an architectural simplification that has also been observed in *Salmonella* (Zeiner *et al*. 2012). Remarkably, we found that the co-encoding of T6SS and T1F genes is present within a taxonomically broad range of bacteria of the Enterobacterales (Gammaproteobacteria) and the Burkholderiaceae (Betaproteobacteria), with isolated occurrences outside them. Among these, the Gammaproteobacteria retain the exact arrangement of both integrated T6SS/T1F operons, with a different conserved gene order in the Betaproteobacteria (**Fig 1c, Suppl. Fig. 2, Suppl. Table 2**). Most of these species are associated with plants, soil or insects, where they may compete in densely populated microbial communities. Whether the findings presented herein generalize to other, or even all, of these bacterial species remains to be determined.

Assembly and operation of T6SS come at a substantial metabolic cost (Unni *et al*. 2022; Basler 2015). This necessitates tight regulation of both expression and activity; consequently, T6SS deployment often requires the integration of multiple environmental and physiological cues. In this study, we identified a previously uncharacterized two-component system (TCS) that plays a decisive role in activating the T6SS/T1F system. This TCS consists of (i) the histidine kinase TsaS, exhibiting homology to EvgS/BvgS, histidine kinases known to function as regulators of stress response and virulence factor regulation in *E. coli* and *Bordetella*, respectively (Dupré *et al*. 2013; Johnson *et al*. 2014), and (ii) the response regulator TsaA, with homology to FimZ, which regulates attachment via expression of fimbrial genes in *Salmonella enterica* (Clegg and Hughes 2002; Baxter and Jones 2015).

We identified a single point mutation in TsaS, A578T, which strongly upregulates expression and assembly of T6SS.This mutation shifts the TsaS/TsaA system towards the active state, as evidenced by suppression of the phenotype through mutation of the phosphorylation site in the response regulator. Given that EvgS/BvgS-type kinases are bifunctional, the substitution may either enhance kinase activity or impair the phosphatase activity of TsaS; our data do not distinguish between these possibilities. Intriguingly, the TsaS/A-mediated phenotype extends far beyond T6SS activation: additional attachment-related genes are strongly upregulated (with multiple components also detectable in the secretome), while genes governing flagellar motility and chemotaxis are markedly downregulated. This pattern indicates a comprehensive phenotypic switch from a motile, single-cell lifestyle to an adhesive T6SS-positive state. Interestingly, homologs of TsaS, TsaA and TsaR are also present in *Y. pestis* CO92 and *Y. pseudotuberculosis* YPIII. However, the finding that while the T6SS/T1F cluster is expressed at 37°C, T6SS assembly is markedly impaired at this temperature indicates that - although the T6SS/T1F system and its regulation by the TsaS/A TCS system are conserved in the three human pathogenic *Yersinia* species - its native function may take place outside mammalian hosts.

Notably, our proteomics data shows that this switch exhibits remarkable specificity (**Fig. 3f**) - distinct from many previously described T6SS-activating mutations, which frequently involve global transcriptional regulators (Song *et al*. 2021; Serapio-Palacios *et al*. 2022; Kerwien *et al*. 2025; Ortiz-Jiménez *et al*. 2026). Our data shows that activation of the *Ye*T6SS/T1F is conveyed by an HTH domain-containing transcription factor encoded directly next to the gene cluster. However, while this transcription factor is essential for expression and assembly of the T6SS, its presence is not sufficient. What additional signal, present in the strain bearing the constitutively active TsaS_A578T_, might be required? The position of the activating mutation (within the PAS domain of TsaS) is compatible with integration of cell wall stress signals (Johnson *et al*. 2014; Dupré *et al*. 2013), although this cannot be substantiated with data from our conditional screen. Consistent with this regulatory complexity, T6SS expression and assembly exhibit a clear peak during exponential growth, during which an exceptionally high number of T6SS structures become visible in nearly all bacteria. **Fig. 8** shows a model for the activation and regulation of the *Ye*T6SS/T1F system incorporating these findings.

**Fig. 8:**
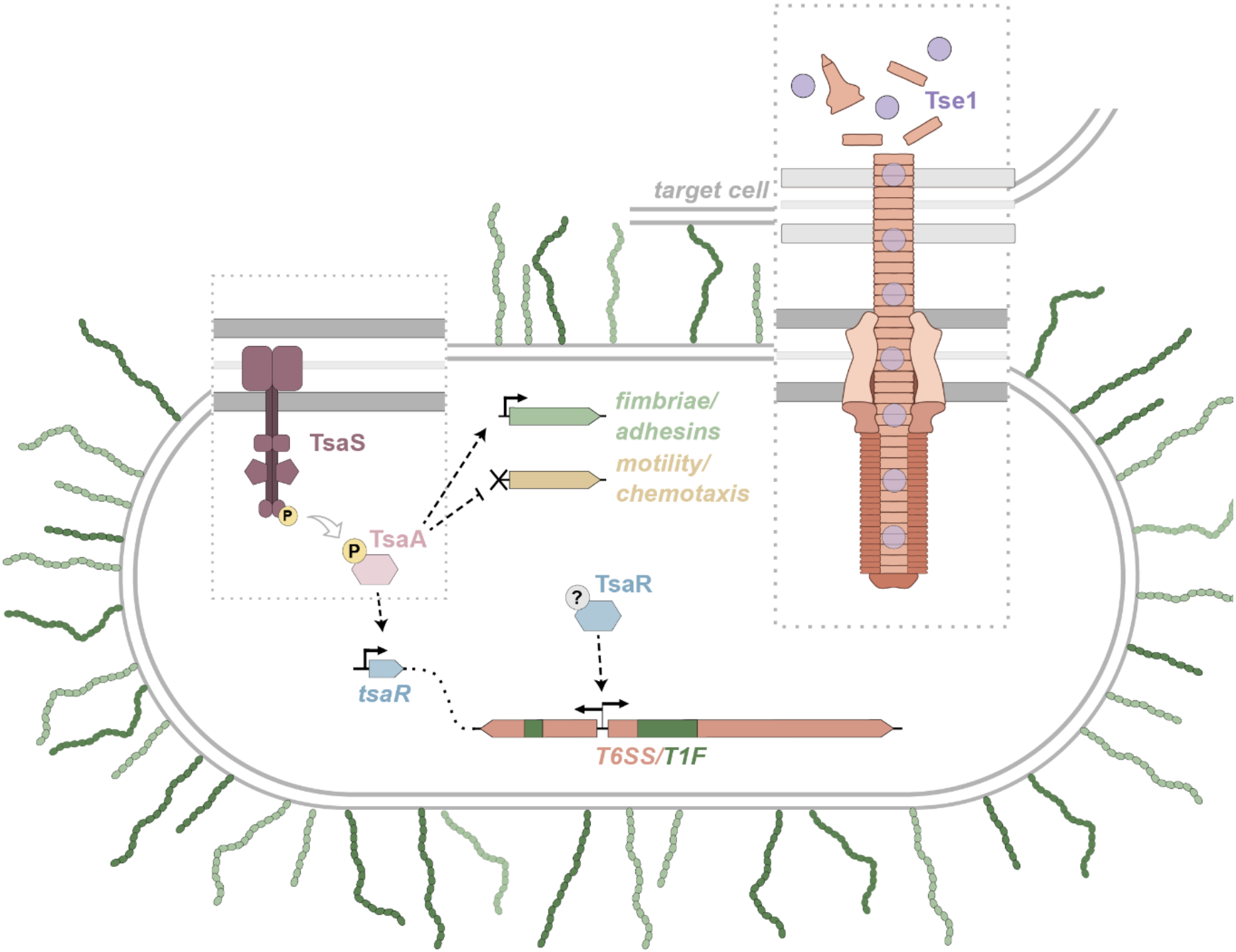
Model for the activation and regulation of the T6SS/T1F system in *Yersinia enterocolitica*. Activation of the TsaS histidine kinase by unknown signal(s) leads to the activation of its cognate response regulator TsaA, which directly or indirectly activates a transcription factor encoded upstream of the T6SS/T1F gene cluster (TsaR). Together with an additional regulatory input provided under TsaS/TsaA-active conditions, TsaR induces expression of proteins encoded in the T6SS/T1F gene cluster. T1F formation induces and/or modulates target cell attachment. Assembly of the T6SS occurs in a pH-, temperature- and growth phase-modulated manner and results in secretion of the *Ye*Tse1 effector into target cells. In addition, TsaA leads to the upregulation of further fimbriae and adhesin-associated proteins and concurrent downregulation of proteins involved in motility and chemotaxis. Taken together, the activation of the TsaS/TsaA two-component system leads to a phenotypic switch towards a more sessile and T6SS-active lifestyle.

Having established the regulatory framework and assembly dynamics of this system, we turned our attention to its effector repertoire. Our secretome analysis clearly identified one T6SS effector, Tse1, encoded next to its putative cognate immunity protein, Tsi1. The C-terminal domain of Tse1 forms a BECR-fold frequently found in bacterial RNase toxins (Zhang *et al*. 2012). Our data indicate that Tse1 is a highly potent bacteriostatic effector: Cloning was impossible in the absence of Tsi1 and even in the presence of the immunity protein, induction of expression caused a complete growth arrest in *E. coli* within 120 minutes. Tsi1, characterized by a strong negative electrostatic surface potential that can mimic nucleic acids, likely inhibits Tse1 through the confidently predicted binding to the BECR-fold RNase domain.

This initial comprehensive characterization of the T6SS/T1F system in *Yersinia* raises several compelling questions that warrant future investigation. First, the point mutation in TsaS that triggers the switch observed in this work is likely not reflecting native conditions. What is the natural activation signal for TsaS, and in which ecological niche or under what conditions is it relevant? Second, are there additional signals required for assembly (given that TsaR alone is insufficient) and activation of the T6SS, which contracted relatively infrequently at the conditions tested? Third, how conserved are the input, wiring, and output across homologous systems, and do these possess similar effectors? Future studies will hopefully address these questions and provide further important insights into the biological function and conservation of this fascinating coupled secretion/attachment system.

In summary, this study uncovers a previously unknown genetic and regulatory coordination of T6SS and attachment in a genetically integrated T6SS/T1F system conserved across a wide range of bacteria. We demonstrate that in *Y. enterocolitica*, this system is governed by a novel two-component regulatory system (TsaS/TsaA) that orchestrates a highly specific phenotypic switch from motility to sessility, accompanied by coordinated upregulation of attachment factors and downregulation of flagellar genes. The system exhibits growth phase-dependent assembly dynamics and deploys a potent RNase-fold effector (Tse1) neutralized by a dedicated immunity protein (Tsi1). Together, these findings highlight a previously unknown mechanism how bacteria co-regulate offensive weaponry with adhesive structures to effectively compete in densely populated microbial communities.

## Material and methods

### Bacterial strain generation and genetic constructs

All strains and plasmids used in this study are listed in **Suppl. Table 7**. All *Y. enterocolitica* strains are derived from the Yop-deficient MRS40 derivative IML421 (ΔHOPEMT) (Kudryashev *et al*. 2013); for brevity, this parental strain is referred to as WT throughout. As no closed genome sequence is available for this strain, the closely related Y. enterocolitica strain W22703 (GenBank CP011286.1) was used as the reference sequence throughout, and XM56 locus tags refer to this assembly. The chromosomal C-terminal *mCherry* fusion to *tssB* (TssB-mCherry), deletion mutations of *tsaR, tssE*, and the genes for the fimbrial protein F1-5, and point mutations TsaS_A578T_ and TsaA_D55N_ were introduced at the native genetic loci by allelic exchange using pKNG101-based suicide plasmids (Kaniga *et al*. 1991) delivered via conjugation with *E. coli* SM10λ*pir*. All mutations were confirmed by sequencing (Microsynth Seqlab).

For plasmid-based protein expression, the corresponding genes were cloned into the pBAD-His/B expression vector (Invitrogen). Oligonucleotides used are listed in **Suppl. Table 8**. The plasmids were introduced into the target organism by heat-shock transformation (*E. coli*) or electroporation (*Y. enterocolitica*). All plasmid constructs generated in this study were verified by sequencing (Microsynth Seqlab).

### Bacterial cultivation, T6SS activity screening and fluorescence microscopy

*E. coli* were cultivated in LB medium supplemented with 200 µg/ml ampicillin (1:100 dilution of 20 mg/ml stock solution in 50% ethanol), 10 µg/ml chloramphenicol (1:1000 dilution of 10 mg/ml stock solution in 50% ethanol) and/or 50 µg/ml streptomycin (1:100 dilution of 5 mg/ml stock solution), where required. Cultures were incubated at 37°C at 180 rpm shaking. *Y. enterocolitica* were cultivated in Brain Heart Infusion (BHI) medium supplemented with 35 µg/ml nalidixic acid (1:100 dilution of 3.5 mg/ml stock solution) and 200 µg/ml ampicillin, where required (for maintenance of pBAD-based plasmids), or 0.5% ethanol to account for the ampicillin solvent otherwise. Incubation was performed at 28°C and 180 rpm shaking.

Fluorescence microscopy was performed to investigate T6SS expression and assembly. Cultures were inoculated to an OD_600_ of 0.1 from stationary overnight cultures. Where required, protein expression from the plasmid was induced by addition of 0.2% arabinose after 1.5 h of incubation. To assess T6SS expression and assembly over time, cultures of TsaS_A578T_ were prepared as described above and cultivated for a total of 8 h at 28°C and 180 rpm. Samples were collected every 30 min up to 180 min and every 60 min afterwards, and prepared for microscopy as described below.

To screen for T6SS expression and assembly, bacteria were tested under different conditions. Besides standard incubation in BHI medium, these included incubation in LB medium (10 g/l tryptone/peptone, 5 g/l yeast extract, 10 g/l NaCl) supplemented with 50 mM HEPES and adjusted to pH 7 or pH 9, or supplemented with 50 mM MES and adjusted to pH 5. In addition, LB medium containing 0.3% or 2% NaCl was tested. Bacteria were incubated for 4.5 h at 28°C. To assess the effect of membrane or cell wall stress, polymyxin B (10 µg/ml) or ampicillin (1 µg/ml) was added after 4 h of incubation. To investigate the effect of temperature, cultures inoculated in LB medium at pH 7 were first incubated for 1.5 h at 28°C and subsequently incubated for further 3 h at 37°C or room temperature (RT, 22°C).

For microscopy, bacteria were collected by centrifugation (1 min, 8,000 x g) and concentrated ∼10-fold. 3 µl of the concentrated culture were spotted on an agarose pad (1.5% low melting agarose (Sigma-Aldrich) in microscopy medium [100 mM HEPES pH 7.2, 5 mM (NH_4_)_2_SO_4_, 100 mM NaCl, 20 mM sodium glutamate, 10 mM MgCl_2_, 5 mM K_2_SO_4_, 50 mM MES, 50 mM glycine]) on a depression slide (Marienfeld) and covered with a high precision cover slide. For imaging, a Deltavision Elite Optical Sectioning Microscope equipped with a UPlanSApo 100 ×/1.40 oil objective (Olympus) and an EDGE sCMOS_5.5 camera (Photometrics) was used. Z-stacks with 9 slices (Δz = 0.15 µm) were acquired. The mCherry signal was visualized using a mCherry filter set (excitation: 575/25 nm, emission: 625/45 nm) with 0.2 s exposure time. To track T6SS dynamics, time-lapse microscopy was performed by acquiring images in the mCherry channel every 5 s for 1 min. No z-stacks were acquired during time-lapse imaging.

The micrographs were deconvolved using softWoRx 7.0.0 (standard “conservative” settings). Images were then further processed with FIJI (ImageJ 2.14.0/1.54p Java 1.8.0_322) (Schindelin *et al*. 2012). For visualization and quantification, selected fields of view were background-corrected and adjusted to equal brightness and contrast settings. The number of cells expressing TssB-mCherry was determined using the “Find Maxima” tool in FIJI (prominence parameter set to 600); assembled T6SS sheath structures were counted manually. Five fields of view each from three different experiments were analyzed; error bars represent the standard deviation of the three biological replicates.

### Fluorescence activated cell sorting (FACS)

For the enrichment of mCherry-positive bacteria, *Y. enterocolitica tssB-mCherry* harboring a pBAD::*tsaR* plasmid was incubated at 28°C for 4.5 h as described above, with addition of 0.2% arabinose after 90 min. Bacteria were collected by centrifugation (4 min, 2,400 x g), resuspended in an equal volume of M9 medium and incubated shaking for another 30 min. Prior to sorting, fluorescence microscopy confirmed the presence of mCherry-positive bacteria within the population. Cells were then analyzed and sorted individually by fluorescence-activated cell sorting (FACS) based on mCherry fluorescence, using a BD FACSAria Fusion (BD Biosciences). Analysis revealed a small fraction (<2%) of mCherry-positive cells, and a sorting gate was manually defined around this population for subsequent isolation and downstream analysis. Sorted bacteria were diluted and 10 µl, corresponding to 50-100 bacteria, plated on LB agar plates supplemented with nalidixic acid and ampicillin. After 24h of incubation at 28°C, one of the colonies with smaller size displayed slight red color. This colony was used to inoculate a fresh 5 ml BHI culture supplemented with nalidixic acid and ampicillin, which was incubated shaking at 28°C for 16 h, at which point it was stored in a glycerol stock at -70°C and used for subsequent experiments (strain AD4626, T6SS*).

### Plate reader quantification of T6SS expression over time

For quantification of TssB-mCherry expression, cultures were inoculated to an OD_600_ of 0.1 from stationary overnight cultures, and 150 µl transferred into the wells of a transparent 96-well plate (Greiner). Bacteria were incubated at 28°C with orbital shaking in a Tecan infinite M200 Pro plate reader; growth and T6SS expression were monitored by measuring the absorbance at 600 nm and mCherry fluorescence (excitation: 545 nm, emission: 596 nm) every 10 min over a total of 10 h. Three biological replicates of three technical replicates each were analyzed. For data analysis, background-adjusted mCherry fluorescence values were normalized to the corresponding background-adjusted OD_600_ values and the normalized fluorescence values were plotted over time. Error bars represent the standard deviation of the three biological replicates.

### Bioinformatic analyses

Protein sequence similarity searches were performed using NCBI Blastp (https://blast.ncbi.nlm.nih.gov/Blast.cgi?PAGE=Proteins) (Sayers *et al*. 2025), HHpred (https://toolkit.tuebingen.mpg.de/tools/hhpred) (Zimmermann *et al*. 2018) and InterPro (https://www.ebi.ac.uk/interpro/) (Blum *et al*. 2025; Paysan-Lafosse *et al*. 2025) to obtain initial functional prediction of selected proteins. Amino acid sequence alignments were performed using ClustalOmega (https://www.ebi.ac.uk/jdispatcher/msa/clustalo) (Madeira *et al*. 2024). Structural predictions and protein-protein interaction analyses were performed using AlphaFold3 (https://alphafoldserver.com/) (Abramson *et al*. 2024). Predicted protein structures were analyzed and colored with UCSF ChimeraX 1.12 (https://www.cgl.ucsf.edu/chimerax/) (Meng *et al*. 2023).

### Identification and comparison of T6SS–T1F loci

To identify homologous loci, the ClpV sequence of *Y. enterocolitica* W22703 (XM56_07330) was used as a BLASTp query against the NCBI RefSeq protein database. Of 1,000 retrieved homologues (290 taxonomic identifiers, 41 genera, 57.9–100 % sequence identity), 200 species were selected after removal of multispecies entries and deduplication by taxonomic identifier, combining the 100 highest-scoring species with a set stratified across all genera represented. Metagenome-assembled genomes were excluded. Gene neighborhoods were first retrieved with webFlaGs (https://server.atkinson-lab.com/webflags) (Saha *et al*. 2021) using 15 flanking genes and ClpV, and in a second run the corresponding TssC sequences to complete coverage of the clusters, as anchors. Because anchor-based windows truncate the locus in species in which *clpV* lies at the array boundary, the genomic region spanning the cluster plus 60 kb on each side was subsequently retrieved for all 200 assemblies with NCBI EDirect, giving a median of 50 kb of recovered flanking sequence per side. Genes were assigned from GenBank product annotations using a curated pattern set that includes published synonyms (Cts1E/ImpE for TagJ, Cts1F for TagK, EvpB for TssC, IcmF for TssM, PapC and PapD for the fimbrial usher and chaperone) together with length constraints; cluster boundaries were defined as the longest run of assigned genes with gaps below 10 kb. Genes annotated as hypothetical proteins were assigned by position where the flanking genes and the protein length were diagnostic. Positional assignments were then verified by pairwise alignment against annotated homologues of the same gene, and assignments whose alignment covered less than half the protein length were rejected. Name-based assignments were validated against the homology clusters computed by webFlaGs at an E-value threshold of 1e-10; across 3,539 annotated genes, name-based and homology-based assignments were fully concordant, and the usher and the chaperone each formed a single homology group. We noted that in some cases, the homologs of XM56_07300 and XM56_07295 were fused. XM56_07295 proteins of 580 aa or more without an adjacent XM56_07300 were scored as fused open reading frames. A locus was scored as T6SS-T1F positive when a contiguous run of fimbrial genes containing both a chaperone and an usher lay within the T6SS cluster or within 5 kb of its boundary. The module was defined as the maximal run of adjacent fimbrial genes separated by less than 2 kb; additional fimbrial subunits elsewhere within the cluster were counted towards the module, whereas separate fimbrial operons in the vicinity were not. Loci that were fully recovered yet lacked T6SS core genes were excluded, as were duplicate entries of the same species, leaving 101 loci from isolate genomes.

### Proteomics analysis of intracellular and secreted proteins

For proteomics analysis of intracellular and secreted proteins, cultures were inoculated to an OD_600_ of 0.1 from stationary overnight cultures, and incubated for 3 h at 28°C and 180 rpm. A medium switch was performed by collecting the cultures by centrifugation (10 min, 3,500 x g), discarding the supernatant and resuspending the cell pellet in M9 medium (6 g/l Na_2_HPO_4_, 3 g/l KH_2_PO_4_, 0.5 g/l NaCl, 1 g NH_4_Cl, 1 mM MgSO_4_, 0.1 mM CaCl_2_, 0.4% glycerol, 0.5% casamino acids). After further incubation (4 h at 28°C), the OD_600_ was adjusted to the lowest OD of all compared cultures and 2 ml harvested by centrifugation at 15,000 x g for 5 min at 4°C.

To prepare secreted proteins for shotgun proteomics, 1.8 ml of the culture supernatant was transferred to a new reaction tube and 200 µl trichloroacetic acid (TCA, 100%) was added for protein precipitation over night at 4°C. Precipitated proteins were collected by centrifugation for 15 min at 15,000 x g and 4°C, washed with 200 µl acetone and dried. Proteins were reconstituted in 2 % SLS buffer (sodium lauroyl sarcosinate in 100 mM ammonium bicarbonate) and incubated at 95°C until clearance. Proteins were reduced with 5 mM Tris(2-carboxyethyl) phosphine (Thermo Fisher) at 90°C for 15 min and alkylated using 10 mM iodoacetamide (Sigma Aldrich) at 20°C for 30 min in the dark. For tryptic digestion, half of the supernatant samples were diluted 4-fold to reduce the SLS concentration and incubated with 1 µg of trypsin (Serva) at 30°C over night. After digestion, SLS was precipitated by adding a final concentration of 1.5% trifluoroacetic acid (TFA, Thermo Fisher). Peptides were desalted by using C18 solid phase extraction cartridges ((SPE) Macherey-Nagel). Cartridges were prepared with acetonitrile (ACN) and washed with 0.1% TFA. Peptides were loaded on cartridges, washed with 0.1% TFA and eluted with 50% ACN/0.1% TFA and dried.

For the analysis of intracellular proteins, the cell pellets were resuspended in 200 µl lysis buffer (2% sodium lauroyl sarcosinate (SLS), 100 mM ammonium bicarbonate) and incubated for 10 min at 99°C. To reduce the SLS concentration, 600 µl of 100 mM ammonium bicarbonate solution was added and the samples were treated with Turbo Nuclease (2.5 units/ml, Jena Biosciences) and 2 mM MgCl_2_ for 30 min at 37°C to shear the gDNA. Samples were centrifuged for 5 min at 15,000 x g and the supernatant mixed with a 6-fold excess of ice-cold acetone for protein precipitation. Samples were incubated overnight at -20°C, followed by washing the protein pellets two times with ice-cold methanol and drying at RT. Dried protein pellets were reconstituted in 2 % SLS and the amount of proteins was determined by bicinchoninic acid protein assay (Thermo Scientific). Proteins were reduced, alkylated (see above) and 50 µg digested in presence of 1 µg trypsin in 0.5 % SLS at 30°C over night. Peptide SPE was performed as described.

Secretome and total proteome peptide samples were reconstituted in 0.1 % TFA and analyzed using liquid chromatography-mass spectrometry (LC-MS) carried out on an Exploris 480 instrument connected to a Vanquish Neo and a nanospray flex ion source (all Thermo Scientific).

Secretome peptides were separated on an ACN gradient running from 4 – 25 % over 23 min and an additional increase to 40 % for 8 min at a flow rate of 300 nl/min. The separating solvents were buffer A (0.1 % formic acid) and buffer B (99.85 % ACN, 0.1 % formic acid). The data acquisition mode was set to obtain one high resolution MS scan at a resolution of 120,000 full width at half maximum (at m/z 200) followed by MS/MS scans of the most intense ions within 1 s (cycle 1s). To increase the efficiency of MS/MS attempts, the charged state screening modus was enabled to exclude unassigned and singly charged ions. The dynamic exclusion duration was set to 14 sec. The ion accumulation time was set to 50 ms (MS) and 50 ms at 17,500 resolution (MS/MS). The automatic gain control (AGC) was set to 3×10^6^ for MS survey scan and “Standard” for MS/MS scans. The quadrupole isolation was 1.4 m/z, collision was induced with an HCD collision energy of 27 %.

The total proteome peptides were LC separated with a gradient running for 45 min from 4 – 25 % ACN and to 40 % ACN for 15 min. The MS raw data was acquired in data independent acquisition (DIA) mode. The funnel RF level was set to 40. Full MS resolution was set to 120,000 at m/z 200. AGC target value for fragment spectra was set at 3.0%. 67 windows of 6 Da were used between m/z 400-800. Resolution was set to 15,000 and IT to 22 ms. Stepped HCD collision energy of 22, 26, 30 % was used. MS1 data was acquired in profile, MS2 DIA data in centroid mode.

MS raw data was then analyzed with MaxQuant 2.0.3.0 (Tyanova *et al*. 2016), using a *Y. enterocolitica* GenBank protein database based on the NCBI reference sequence NZ_CP011286.1. MaxQuant was executed in standard settings without “match between runs” option. The search criteria were set as follows: full tryptic specificity was required (cleavage after lysine or arginine residues); two missed cleavages were allowed; carbamidomethylation (C) was set as fixed modification; oxidation (M), deamidation (N,Q) as variable modifications.

Analysis of DIA data was performed using the DIA-NN version 1.9 (Demichev *et al*. 2020) using the *Y. enterocolitica* GenBank protein database to generate a dataset-specific spectral library for the DIA analysis. The neural network-based DIA-NN suite performed noise interference correction (mass correction, RT prediction and precursor/fragment co-elution correlation) and peptide precursor signal extraction of the DIA-NN raw data. The following parameters were used: Full tryptic digest was allowed with two missed cleavage sites, and oxidized methionine and carbamidomethylated cysteine residues. Match between runs and remove likely interferences were enabled. The precursor FDR was set to 1%. The neural network classifier was set to the single-pass mode, and protein inference was based on genes. Quantification strategy was set to any LC (high accuracy). Cross-run normalization was set to RT-dependent. Library generation was set to smart profiling. Maxquant and DIA-NN outputs were further evaluated using the SafeQuant script. For Maxquant analysis, LFQ values were used for further calculations. Protein intensities from DIA-NN analysis were normalized by the median protein intensity across all runs. Missing value imputation was performed using a normal distribution function as implemented in SafeQuant. Log-ratio and significance value (Student’s t-*t*est) calculation was performed as a basis for Volcano plots. The mass spectrometry proteomics data have been deposited to the ProteomeXchange Consortium via the PRIDE partner repository with the dataset identifier PXD083157.

Unless indicated otherwise, three biological replicates were analyzed. Statistical significance was assessed using a two-tailed Student’s *t*-test assuming equal variances performed on the individual log_2_ intensity values of the compared conditions. Error bars shown in Figure 2 represent the standard error of the difference between the mean log_2_ protein intensities of T6SS* and WT strains, calculated by error propagation from the biological replicates.

### Whole genome sequencing

Short-read sequencing of the wild-type strain (KP003 + pKS004) and the mutant strain (AD4626 + pKS004) was performed by Novogene using an Illumina NovaSeq platform (instrument ID: HWI ST1276) with 150-bp paired-end, PCR-free sequencing. Briefly, genomic DNA was randomly fragmented, followed by end repair, A-tailing, and ligation of Illumina sequencing adapters. Adapter-ligated fragments were size-selected and purified. Library concentration was determined using Qubit fluorometry and quantitative PCR (qPCR), and fragment size distribution was assessed using a Fragment Analyzer. Quantified libraries were pooled according to their effective concentrations and the required sequencing depth and subsequently sequenced on the Illumina platform. Raw sequencing reads were mapped to the reference genome (GenBank accession CP011286), supplemented with the pKS004 sequence, using BWA (Li and Durbin 2009). The resulting alignment files were processed and analyzed using SAMtools and BCFtools (Danecek *et al*. 2021), and genomic alignments and variants were inspected using the Integrative Genomics Viewer (IGV) (Robinson *et al*. 2011) and Mauve 2.4.0 (https://darlinglab.org/mauve/download.html). Highly repetitive regions were additionally validated by long-read sequencing performed by Microsynth Seqlab. The usher gene XM56_07345 is annotated as a disrupted pseudogene in CP011286.1; our sequencing showed an intact open reading frame in all sequenced strains used in this study, and the gene is treated as intact throughout. The raw Illumina sequencing data was deposited in the NCBI Sequence Read Archive (SRA) under BioProject PRJNA1531385.

### Transmission electron microscopy

For visualizing the *Y. enterocolitica* surface structures, transmission electron microscopy (TEM) was performed. The strains were inoculated in BHI medium containing 35 µg/ml nalidixic acid and 0.5% EtOH at an OD_600_ of 0.1 and incubated for 4.5 h at 28°C and 180 rpm shaking. Carbon coated grids (formvar carbon film on 300 mesh, PLANO S162-3) were plasma-cleaned and made hydrophilic using a PELCO easiGlow™ Glow Discharge Cleaning System (Ted Pella Inc.) and subsequently incubated for 5 min at room temperature in 50 µl of the respective cultures. The grids were washed three times with 20 µl ddH_2_O and then stained twice for 1 min each in Nano-W® Negative Stain for EM (Nanoprobes). After gently drying each specimen with Whatman paper, TEM microscopy was performed with a JEM-1400 TEM microscope (JEOL) operated at 100 kV. Three biological replicates were performed.

### Swimming motility assay

Swimming motility assays were performed as described by Ha *et al*., 2014. Overnight cultures grown in BHI medium supplemented with 35 µg/ml nalidixic acid were introduced by stabbing 1-2 mm into semi-solid agar plates containing 0.3% (w/v) agar, 1% (w/v) tryptone/peptone, 0.5% (w/v) NaCl and 0.5% (v/v) EtOH. The plates were incubated for 24 h at 28°C and the swimming diameter was measured. Three biological replicates were performed. Error bars represent the standard deviation; statistical significance was assessed using a two-tailed Student’s *t*-test.

### Anti-bacterial toxicity assay

To assess the antibacterial activities of Tse1, *E. coli* Top10 cells constitutively expressing Tsi1 from the pACYC184::*tsi1* plasmid were transformed with pBAD::*tse1* or a pBAD::*egfp* control. Stationary overnight cultures of the respective strains were adjusted to an OD_600_ of 0.01 and 150 µl transferred into the wells of a transparent 96-well plate (Greiner), which was then incubated at 37°C under orbital shaking. Growth kinetics were assessed in a Tecan infinite M200 Pro plate reader by measuring the absorbance at 600 nm every 10 min for total of 10 h. To induce Tse1 expression, 0.2% (v/v) arabinose was added to the respective wells after 1.5 h of incubation. Three biological replicates were performed with three technical replicates each. For data analysis, mean OD_600_ values for each strain were plotted over time. Error bars represent the standard deviation of the three biological replicates.

To determine the colony forming units (CFU) of *E. coli* Top10 cells expressing Tse1 or EGFP, overnight cultures were adjusted to an OD_600_ of 0.01 in LB medium containing ampicillin and chloramphenicol in flasks and incubated at 37°C for a total of 7 h. Expression of Tse1 and GFP was induced after 1.5 h of incubation with 0.2% (v/v) arabinose. Samples were taken before induction, 1 h, 3 h and 5.5 h after induction. At each time point the OD_600_ was measured and serial dilutions up to 10^-6^ were prepared. 20 µl aliquots from the 10^-2^ to 10^-6^ dilutions were plated on LB agar plates containing ampicillin and chloramphenicol and the plates were incubated overnight at 37°C. The following day, the colonies were counted and the CFU/ml calculated with the following equation:

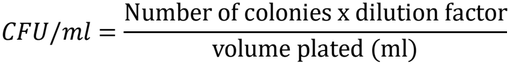

For data analysis, OD_600_ and CFU/ml values were plotted over time. Error bars represent the standard deviation of three biological replicates.

### Interbacterial competition assay

The interbacterial competition capacity of various *Y. enterocolitica* strains (attacker strains) was tested against *E. coli* Top10 (prey strain). *Yersinia* cultures were inoculated to an OD_600_ of 0.1 from stationary overnight cultures and grown for 2.5 h at 28°C in BHI medium lacking antibiotics. *E. coli* Top10 overnight cultures were collected and washed two times with BHI medium. Attacker and prey strains were mixed 10:1 in 100 µl at OD_600_ of 0.5 or 0.05, respectively, and two times 50 µl spotted on separate LB agar plates that were incubated for 5 h at 28°C. Afterwards, the bacteria were recovered from the plates, serially diluted up to 10^-6^ and the dilution steps plated on LB agar plates containing 50 µg/ml streptomycin, selecting for *E. coli* Top10. The following day, the colonies were counted and the CFU/ml calculated as described above. For data analysis, OD_600_ and CFU/ml values were plotted.

## Data availability

The mass spectrometry proteomics data have been deposited to the ProteomeXchange Consortium via the PRIDE partner repository with the dataset identifier PXD083157. The raw Illumina sequencing data has been deposited in the NCBI Sequence Read Archive (SRA) under BioProject PRJNA1531385.

## Author contributions

K.G. performed the majority of measurements and data processing and participated in bioinformatic analysis and writing the manuscript. N.R. contributed experiments on the role of the T1F components. K.P. performed initial molecular biology and strain characterization experiments for TssB-mCherry. S.G.S. performed the FACS experiment. D.S. supported and co-analyzed the whole-genome sequencing. A.T-L. supervised the TEM. T.G. performed the proteomics analyses. A.D. provided the study concept, supervision, and participated in data analysis, bioinformatic analysis and writing of the manuscript.

## Acknowledgements

The authors thank Dr. Jing Yuan, Max Planck Institute for Terrestrial Microbiology, Marburg, Germany, for very helpful discussions on two-component systems, Dr. Dirk Linke, University of Oslo, for inspiring discussions in the conception phase of this project, and Dr. Marco Herfurth, Max Planck Institute for Terrestrial Microbiology, Marburg, Germany, for initial support with the genetic co-occurrence analysis. This work was supported by the Deutsche Forschungsgemeinschaft (grant DI 1765/8-1, 564500309 to A.D.) and by the Max Planck Society in the framework of the MaxGENESYS project (D.S.).

## References

Abramson, Josh, Jonas Adler, Jack Dunger, et al. 2024. “Accurate Structure Prediction of Biomolecular Interactions with AlphaFold 3.” Nature 630 (8016): 493–500. 10.1038/s41586-024-07487-w.

Allsopp, Luke P., and Patricia Bernal. 2023. “Killing in the Name of: T6SS Structure and Effector Diversity.” Microbiology 169 (7). 10.1099/mic.0.001367.

Basler, Marek. 2015. “Type VI Secretion System: Secretion by a Contractile Nanomachine.” Philosophical Transactions of the Royal Society of London. Series B, Biological Sciences 370 (1679). 10.1098/rstb.2015.0021.

Basler, Marek, M. Pilhofer, G. P. Henderson, G. J. Jensen, and John J. Mekalanos. 2012. “Type VI Secretion Requires a Dynamic Contractile Phage Tail-like Structure.” Nature 483 (7388): 182–86. 10.1038/nature10846.

Baxter, M. Aaron, and Bradley D. Jones. 2015. “Two-Component Regulators Control hilA Expression by Controlling fimZ and hilE Expression within Salmonella Enterica Serovar Typhimurium.” Infection and Immunity 83 (3): 978–85. 10.1128/IAI.02506-14.

Blum, Matthias, Antonina Andreeva, Laise Cavalcanti Florentino, et al. 2025. “InterPro: The Protein Sequence Classification Resource in 2025.” Nucleic Acids Research 53 (D1): D444–56. 10.1093/nar/gkae1082.

Brunet, Yannick R., Leon Espinosa, Seddik Harchouni, Tâm Mignot, and Eric Cascales. 2013. “Imaging Type VI Secretion-Mediated Bacterial Killing.” Cell Reports 3 (1): 36–41. 10.1016/j.celrep.2012.11.027.

Cherrak, Yassine, Nicolas Flaugnatti, Eric Durand, Laure Journet, and Eric Cascales. 2019. “Structure and Activity of the Type VI Secretion System.” Microbiology Spectrum 7 (4). 10.1128/microbiolspec.PSIB-0031-2019.

Cianfanelli, Francesca R., Laura Monlezun, and Sarah J. Coulthurst. 2016. “Aim, Load, Fire: The Type VI Secretion System, a Bacterial Nanoweapon.” Trends in Microbiology 24 (1): 51–62. 10.1016/j.tim.2015.10.005.

Clegg, Steven, and Kelly T. Hughes. 2002. “FimZ Is a Molecular Link between Sticking and Swimming in Salmonella Enterica Serovar Typhimurium.” Journal of Bacteriology 184 (4): 1209–13. 10.1128/jb.184.4.1209-1213.2002.

Costa, Tiago R. D., Catarina Felisberto-Rodrigues, Amit Meir, et al. 2015. “Secretion Systems in Gram-Negative Bacteria: Structural and Mechanistic Insights.” Nature Reviews Microbiology 13 (6): 343–59. 10.1038/nrmicro3456.

Coulthurst, Sarah J. 2013. “The Type VI Secretion System -a Widespread and Versatile Cell Targeting System.” Research in Microbiology 164 (6): 640–54. 10.1016/j.resmic.2013.03.017.

Cruz-Bautista, Rodrigo, Beatriz Ruíz-Villafán, Alba Romero-Rodríguez, Romina Rodríguez-Sanoja, and Sergio Sánchez. 2023. “Trends in the Two-Component System’s Role in the Synthesis of Antibiotics by Streptomyces.” Applied Microbiology and Biotechnology 107 (15): 4727–43. 10.1007/s00253-023-12623-z.

Danecek, Petr, James K. Bonfield, Jennifer Liddle, et al. 2021. “Twelve Years of SAMtools and BCFtools.” GigaScience 10 (2): giab008. 10.1093/gigascience/giab008.

De Pace, Fernanda, Gerson Nakazato, Alline Pacheco, Jacqueline Boldrin De Paiva, Vanessa Sperandio, and Wanderley Dias Da Silveira. 2010. “The Type VI Secretion System Plays a Role in Type 1 Fimbria Expression and Pathogenesis of an Avian Pathogenic Escherichia Coli Strain.” Infection and Immunity 78 (12): 4990–98. 10.1128/IAI.00531-10.

Debnath, Irina, Anne M. Stringer, Sara N. Smith, et al. 2018. “MrpJ Directly Regulates Proteus Mirabilis Virulence Factors, Including Fimbriae and Type VI Secretion, during Urinary Tract Infection.” Infection and Immunity 86 (10). 10.1128/IAI.00388-18.

Demichev, Vadim, Christoph B. Messner, Spyros I. Vernardis, Kathryn S. Lilley, and Markus Ralser. 2020. “DIA-NN: Neural Networks and Interference Correction Enable Deep Proteome Coverage in High Throughput.” Nature Methods 17 (1): 41–44. 10.1038/s41592-019-0638-x.

Dupré, Elian, Alexandre Wohlkonig, Julien Herrou, Camille Locht, Françoise Jacob-Dubuisson, and Rudy Antoine. 2013. “Characterization of the PAS Domain in the Sensor-Kinase BvgS: Mechanical Role in Signal Transmission.” BMC Microbiology 13 (1): 172. 10.1186/1471-2180-13-172.

Geibel, Sebastian, and Gabriel Waksman. 2014. “The Molecular Dissection of the Chaperone–Usher Pathway.” Biochimica et Biophysica Acta (BBA) -Molecular Cell Research 1843 (8): 1559–67. 10.1016/j.bbamcr.2013.09.023.

Gerdes, Kenn. 2025. “Mono- and Multidomain Defense Toxins of the RelE/ParE Superfamily.” mBio 16 (4): e00258–25. 10.1128/mbio.00258-25.

Giese, Christoph, Chasper Puorger, Oleksandr Ignatov, et al. 2023. “Stochastic Chain Termination in Bacterial Pilus Assembly.” Nature Communications 14 (1): 7718. 10.1038/s41467-023-43449-y.

Gucinski, Grant C., Karolina Michalska, Fernando Garza-Sánchez, et al. 2019. “Convergent Evolution of the Barnase/EndoU/Colicin/RelE (BECR) Fold in Antibacterial tRNase Toxins.” Structure (London, England : 1993) 27 (11): 1660–1674.e5. 10.1016/j.str.2019.08.010.

Gueguen, Erwan, and Eric Cascales. 2013. “Promoter Swapping Unveils the Role of the Citrobacter Rodentium CTS1 Type VI Secretion System in Interbacterial Competition.” Applied and Environmental Microbiology 79 (1): 32–38. 10.1128/AEM.02504-12.

Ha, Dae-Gon, Sherry L. Kuchma, and George A. O’Toole. 2014. “Plate-Based Assay for Swimming Motility in Pseudomonas Aeruginosa.” Methods in Molecular Biology (Clifton, N.J.) 1149: 59–65. 10.1007/978-1-4939-0473-0_7.

Hospenthal, Manuela K., Tiago R. D. Costa, and Gabriel Waksman. 2017. “A Comprehensive Guide to Pilus Biogenesis in Gram-Negative Bacteria.” Nature Reviews Microbiology 15 (6): 365–79. 10.1038/nrmicro.2017.40.

Hsieh, Pei-Fang, Yi-Rou Lu, Tzu-Lung Lin, Li-Yin Lai, and Jin-Town Wang. 2019. “Klebsiella Pneumoniae Type VI Secretion System Contributes to Bacterial Competition, Cell Invasion, Type-1 Fimbriae Expression, and In Vivo Colonization.” The Journal of Infectious Diseases 219 (4): 637–47. 10.1093/infdis/jiy534.

Jaakkola, Kaisa, Panu Somervuo, and Hannu Korkeala. 2015. “Comparative Genomic Hybridization Analysis of Yersinia Enterocolitica and Yersinia Pseudotuberculosis Identifies Genetic Traits to Elucidate Their Different Ecologies.” BioMed Research International 2015: 9–11. 10.1155/2015/760494.

Johnson, Matthew D., James Bell, Kim Clarke, et al. 2014. “Characterization of Mutations in the PAS Domain of the EVGS Sensor Kinase Selected by Laboratory Evolution for Acid Resistance in Escherichia Coli.” Molecular Microbiology 93 (5): 911–27. 10.1111/mmi.12704.

Kaniga, Koné, Isabelle Delor, and Guy R. Cornelis. 1991. “A Wide-Host-Range Suicide Vector for Improving Reverse Genetics in Gram-Negative Bacteria: Inactivation of the blaA Gene of Yersinia Enterocolitica.” Gene 109 : 137–41. 10.1016/0378-1119(91)90599-7.

Kerwien, Anna, Britta Körner, Ines Meyer, et al. 2025. “T6SS4 Is Heterogeneously Expressed in Yersinia Pseudotuberculosis and Is a Target for Transcriptional and Post-Transcriptional Regulation.” PLOS Pathogens 21 (9): e1013356. 10.1371/journal.ppat.1013356.

Kudryashev, Mikhail, Marco Stenta, Stefan Schmelz, et al. 2013. “In Situ Structural Analysis of the Yersinia Enterocolitica Injectisome.” eLife 2 (Im): e00792. 10.7554/eLife.00792.

Li, Heng, and Richard Durbin. 2009. “Fast and Accurate Short Read Alignment with Burrows-Wheeler Transform.” Bioinformatics (Oxford, England) 25 (14): 1754–60. 10.1093/bioinformatics/btp324.

Madeira, Fábio, Nandana Madhusoodanan, Joonheung Lee, et al. 2024. “The EMBL-EBI Job Dispatcher Sequence Analysis Tools Framework in 2024.” Nucleic Acids Research 52 (W1): W521–25. 10.1093/nar/gkae241.

Moon, Kyung, Richard P. Bonocora, David D. Kim, et al. 2017. “The BvgAS Regulon of Bordetella Pertussis.” mBio 8 (5): e01526–17. 10.1128/mBio.01526-17.

Ortiz-Jiménez, Stephanie, Diana Sabina Carrasco-Navarro, and Jose L. Puente. 2026. “The Divergent Cts1 Type VI Secretion System Locus of Citrobacter Rodentium Is Controlled by Multiple Promoters That Are Silenced by H-NS, with CpxR Contributing to Their Activation upon Derepression.” Microbiology 172 (8). 10.1099/mic.0.001756.

Paysan-Lafosse, Typhaine, Antonina Andreeva, Matthias Blum, et al. 2025. “The Pfam Protein Families Database: Embracing AI/ML.” Nucleic Acids Research 53 (D1): D523–34. 10.1093/nar/gkae997.

Peng, Mu, Weiyuan Lin, Aifen Zhou, Zhihui Jiang, Fangzhen Zhou, and Zhiyong Wang. 2024. “High Genetic Diversity and Different Type VI Secretion Systems in Enterobacter Species Revealed by Comparative Genomics Analysis.” BMC Microbiology 24 (1): 26. 10.1186/s12866-023-03164-6.

Petty, Nicola K., Richard Bulgin, Valerie F. Crepin, et al. 2010. “The Citrobacter Rodentium Genome Sequence Reveals Convergent Evolution with Human Pathogenic Escherichia Coli.” Journal of Bacteriology 192 (2): 525–38. 10.1128/JB.01144-09.

Pukatzki, Stefan, Amy T. Ma, Derek Sturtevant, et al. 2006. “Identification of a Conserved Bacterial Protein Secretion System in Vibrio Cholerae Using the Dictyostelium Host Model System.” Proceedings of the National Academy of Sciences 103 (5): 1528–33. 10.1073/pnas.0510322103.

Robinson, James T., Helga Thorvaldsdóttir, Wendy Winckler, et al. 2011. “Integrative Genomics Viewer.” Nature Biotechnology 29 (1): 24–26. 10.1038/nbt.1754.

Russell, Alistair B., S. Brook Peterson, and Joseph D. Mougous. 2014. “Type VI Secretion System Effectors: Poisons with a Purpose.” Nature Reviews Microbiology 12 : 137–48. 10.1038/nrmicro3185.

Saha, Chayan Kumar, Rodrigo Sanches Pires, Harald Brolin, Maxence Delannoy, and Gemma Catherine Atkinson. 2021. “FlaGs and webFlaGs: Discovering Novel Biology through the Analysis of Gene Neighbourhood Conservation.” Bioinformatics 37 (9): 1312–14. 10.1093/bioinformatics/btaa788.

Sayers, Eric W., Jeffrey Beck, Evan E. Bolton, et al. 2025. “Database Resources of the National Center for Biotechnology Information in 2025.” Nucleic Acids Research 53 (D1): D20–29. 10.1093/nar/gkae979.

Schindelin, Johannes, Ignacio Arganda-Carreras, Erwin Frise, et al. 2012. “Fiji: An Open-Source Platform for Biological-Image Analysis.” Nature Methods 9 (7): 676–82. 10.1038/nmeth.2019.

Sen, Hrishiraj, Nikhil Aggarwal, Chibueze Ishionwu, et al. 2017. “Structural and Functional Analysis of the Escherichia Coli Acid-Sensing Histidine Kinase EvgS.” Journal of Bacteriology 199 (18). 10.1128/JB.00310-17.

Serapio-Palacios, Antonio, Sarah E. Woodward, Stefanie L. Vogt, et al. 2022. “Type VI Secretion Systems of Pathogenic and Commensal Bacteria Mediate Niche Occupancy in the Gut.” Cell Reports 39 (4): 110731. 10.1016/j.celrep.2022.110731.

Song, Li, Junfeng Pan, Yantao Yang, et al. 2021. “Contact-Independent Killing Mediated by a T6SS Effector with Intrinsic Cell-Entry Properties.” Nature Communications 12 (1). 10.1038/s41467-020-20726-8.

Tyanova, Stefka, Tikira Temu, and Juergen Cox. 2016. “The MaxQuant Computational Platform for Mass Spectrometry-Based Shotgun Proteomics.” Nature Protocols 11 (12): 2301–19. 10.1038/nprot.2016.136.

Unni, Rahul, Katherine L. Pintor, Andreas Diepold, and Daniel Unterweger. 2022. “Presence and Absence of Type VI Secretion Systems in Bacteria.” Microbiology 168 (4). 10.1099/mic.0.001151.

Wang, Hao-Ching, Chun-Han Ho, Kai-Cheng Hsu, Jinn-Moon Yang, and Andrew H. J. Wang. 2014. “DNA Mimic Proteins: Functions, Structures, and Bioinformatic Analysis.” Biochemistry 53 (18): 2865–74. 10.1021/bi5002689.

Wohlfarth, Jan C., Danny Ward, Joana Pereira, and Marek Basler. 2026. “The Type VI Secretion System and Associated Effector Proteins.” Nature Reviews Microbiology 24 (4): 288–303. 10.1038/s41579-025-01256-w.

Yang, Xiaobing, Junfeng Pan, Yao Wang, and Xihui Shen. 2018. “Type VI Secretion Systems Present New Insights on Pathogenic Yersinia.” Frontiers in Cellular and Infection Microbiology 8: 260. 10.3389/fcimb.2018.00260.

Zeiner, Sarah A., Brett E. Dwyer, and Steven Clegg. 2012. “FimA, FimF, and FimH Are Necessary for Assembly of Type 1 Fimbriae on Salmonella Enterica Serovar Typhimurium.” Infection and Immunity 80 (9): 3289–96. 10.1128/IAI.00331-12.

Zhang, Dapeng, Robson F. De Souza, Vivek Anantharaman, Lakshminarayan M. Iyer, and L. Aravind. 2012. “Polymorphic Toxin Systems: Comprehensive Characterization of Trafficking Modes, Processing, Mechanisms of Action, Immunity and Ecology Using Comparative Genomics.” Biology Direct 7 (1): 18. 10.1186/1745-6150-7-18.

Zimmermann, Lukas, Andrew Stephens, Seung-Zin Nam, et al. 2018. “A Completely Reimplemented MPI Bioinformatics Toolkit with a New HHpred Server at Its Core.” Journal of Molecular Biology, Computation Resources for Molecular Biology, vol. 430 (15): 2237–43. 10.1016/j.jmb.2017.12.007.

