## Supporting Information for "An integrated type VI secretion / type I fimbriae system coordinates attachment and secretion as part of a two-component-system-controlled bacterial lifestyle switch"

*Corresponding author: Andreas Diepold, andreas.diepold@kit.edu, +49-721-60845610*

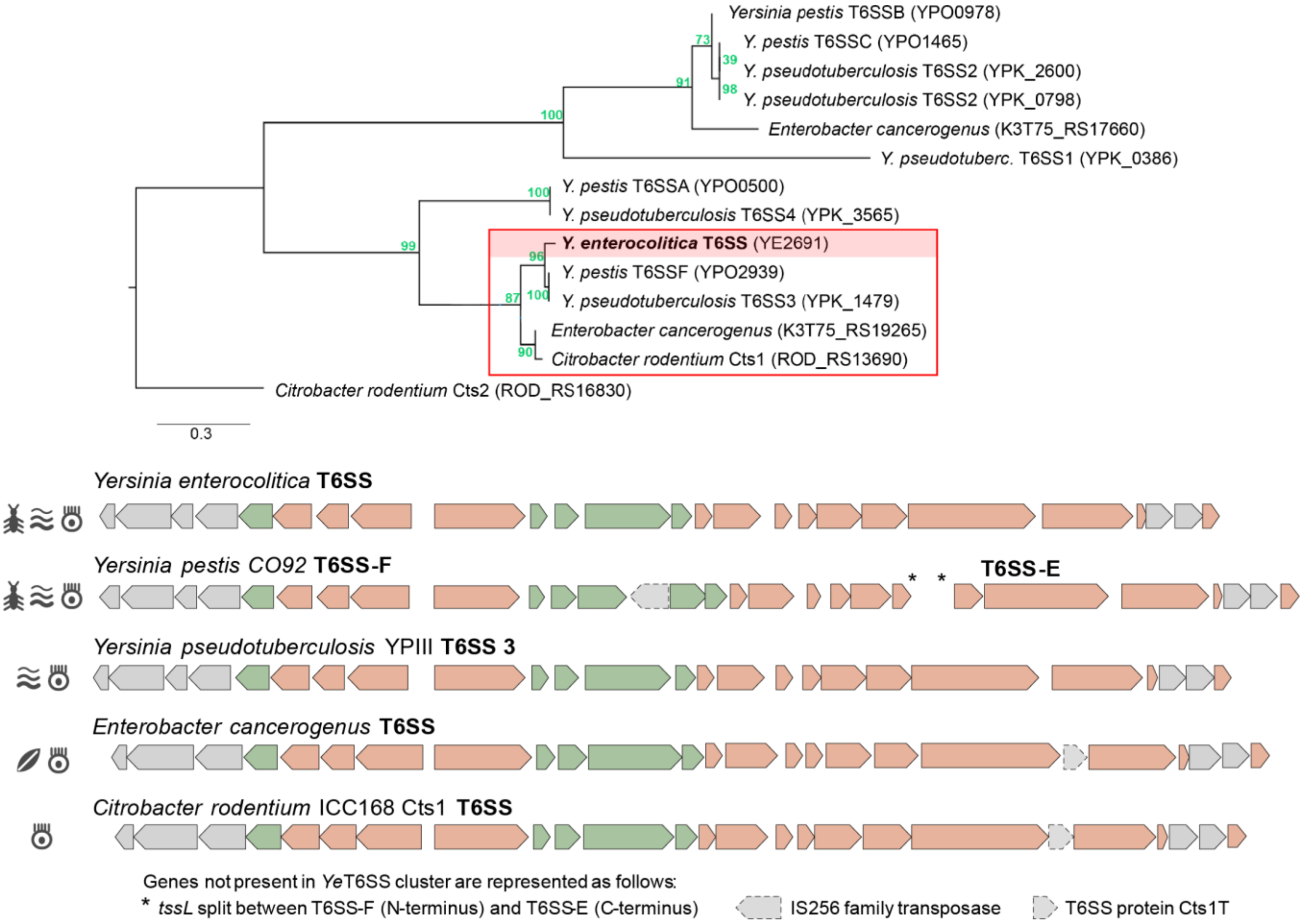



**Figure S1: Conservation of the T6SS/T1F gene cluster in pathogenic bacteria.**

Top, maximum likelihood tree of TssB sequences from *Y. enterocolitica* E40, *Y. pestis* CO92 (T6SS-F and T6SS-E), *Y. pseudotuberculosis* YPIII (T6SS-3), *E. cancerogenus* ATCC 35316 and *C. rodentium*. Tree and Felsenstein bootstrap values (green font) were generated in IQ-TREE. Bottom, schematic representation of T6SS/T1F gene clusters of the highlighted red clade are displayed at the bottom; colors and symbols as in Fig. 1. The homologs of XM56_07295 and XM56_07300 (second and third gene from the left) are fused into a single open reading frame in *E. cancerogenus* and *C. rodentium*. In *Y. pestis* CO92, the locus is split by IS insertions into two fragments; the gap is not drawn to scale, and the two *tssL* fragments and the two usher fragments are shown as separate arrows.

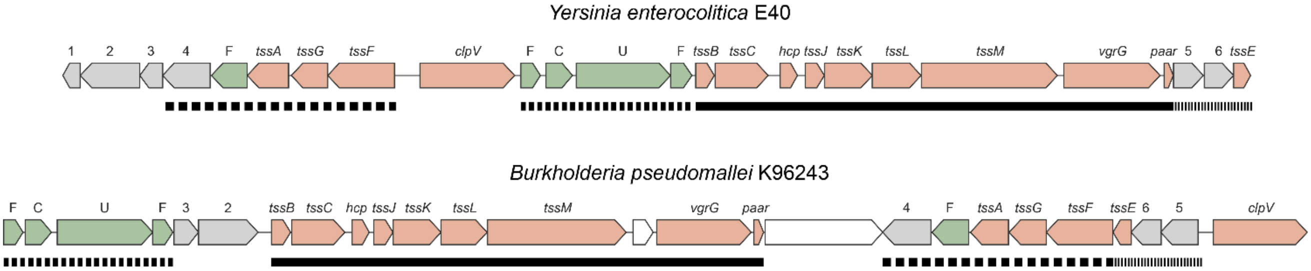


**Figure S2: Comparison of T6SS/T1F gene order in the Gammaproteobacterium *Yersinia enterocolitica* and the Betaproteobacterium *Burkholderia pseudomallei*.**

*Y. enterocolitica* equivalents or NCBI locus tags of accessory genes (see Fig. 1): 1, XM56_07290; 2, XM56_07295; 3, XM56_07300; 4, XM56_07305; 5, XM56_07400; 6, XM56_07405; C, fimbrial chaperone (F3); U, fimbrial usher (F4); F, fimbrial subunit (F1, F2, F5). Conserved multigenic fragments indicated by similarly styled lines (continuous black line, *tssB-paar*; long bars, *tssF-xm56_07305*; medium bars, *f2-f5*; short bars, *tagK-tssE*).

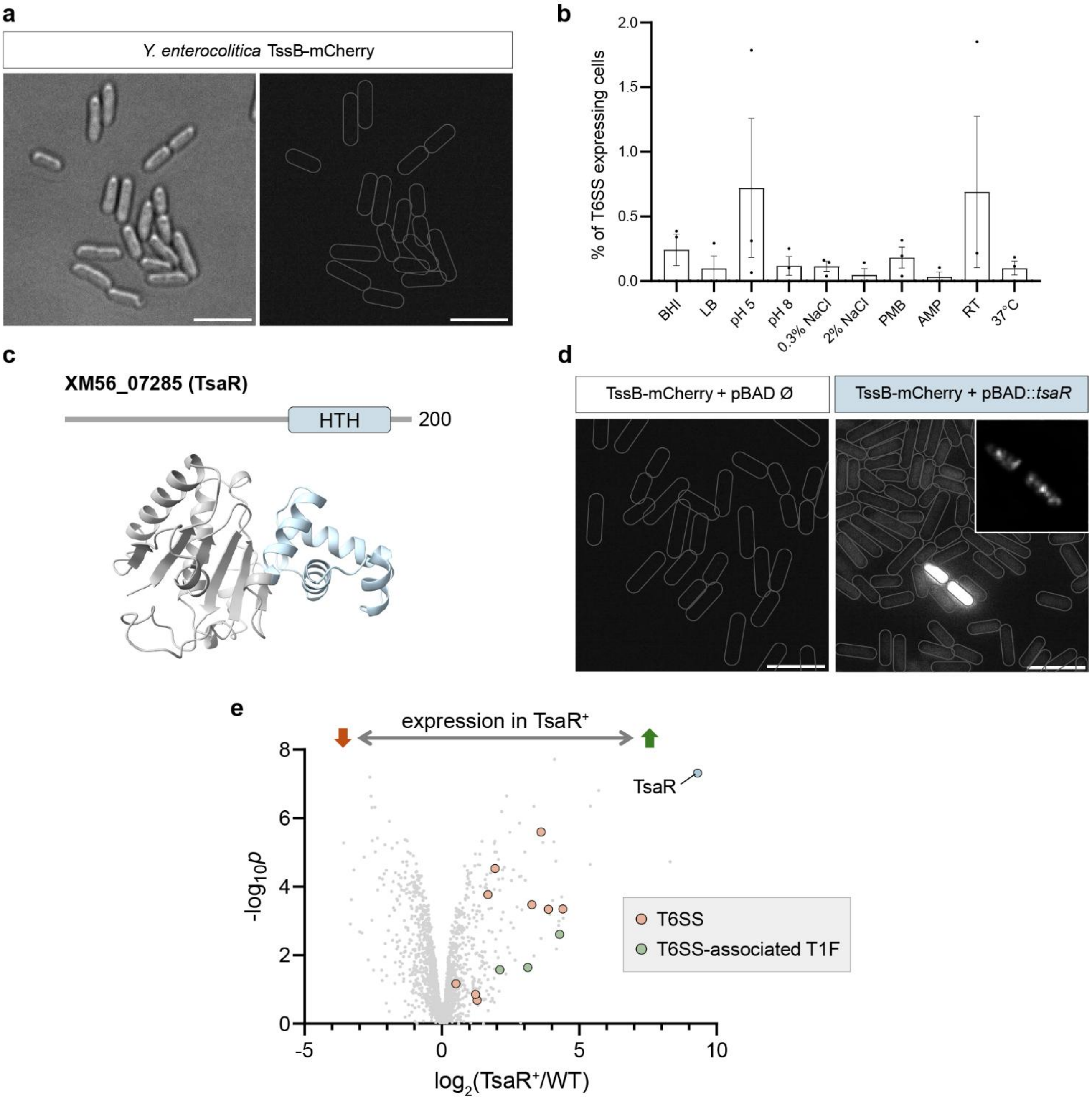


**Figure S3: The *Yersinia enterocolitica* T6SS is not expressed under standard laboratory conditions; expression and rare assembly events can be induced by an adjacent HTH motif-containing transcriptional regulator.**

**a)** Brightfield and fluorescence microscopy of *Y. enterocolitica* TssB-mCherry. No TssB-mCherry expression is observed under standard laboratory conditions. Scale bar: 5 µm. **b)** T6SS activity screening of *Y. enterocolitica* TssB-mCherry at the indicated conditions, including incubation in BHI medium, LB medium (pH 7, 1% NaCl), LB at pH 5, pH 8, with 0.3% NaCl, 2% NaCl, or upon addition of 10 µg/ml polymyxin B (PMB) or 1 µg/ml ampicillin (AMP), all at 28°C, or in LB medium cultivated at RT or 37°C. Number of T6SS expressing cells was classified in five different fields of view in three biological replicates per condition. **c)** Functional domain organization and structure prediction (Alphafold3) of the transcriptional regulator XM56_07285 harboring a C-terminal HTH DNA binding domain. **d)** Fluorescence microscopy of *Y. enterocolitica* TssB-mCherry plasmid control (pBAD Ø) or expressing TsaR *in trans* (pBAD::*tsaR*) showing upregulation of T6SS expression upon TsaR induction with 0.2% arabinose. Scale bar: 5 µm. **e)** Volcano plot of proteomics analysis showing the upregulation of T6SS/T1F components upon TsaR overexpression *in trans*. Proteins associated to arabinose metabolism were excluded from the analysis; see **Table S3** for quantitative analysis for proteins in T6SS/T1F cluster.

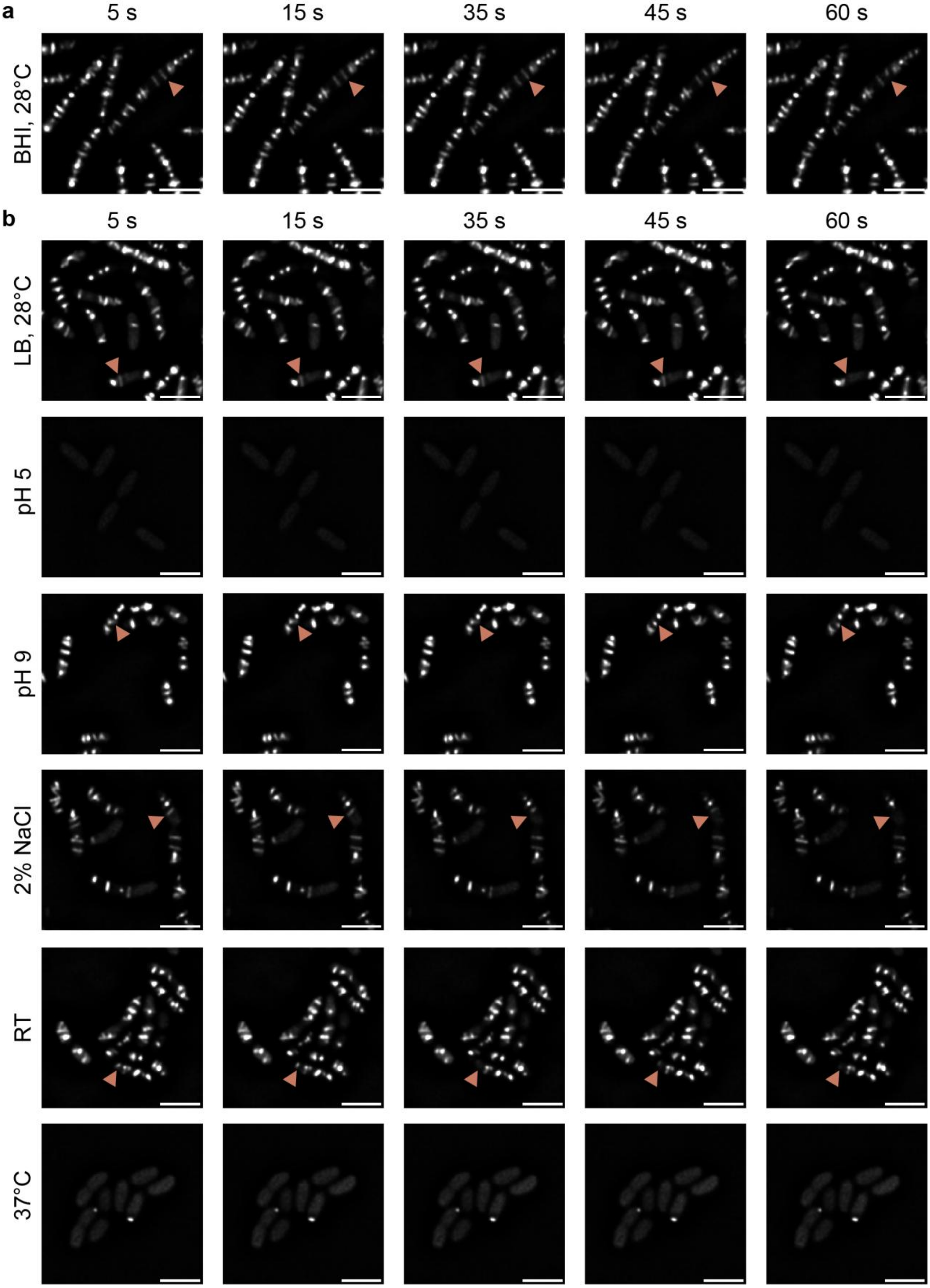



**Figure S4: Timelapse microscopy of T6SS assembly and contraction.**

**a)** Fluorescence microscopy timecourse of TssB-mCherry in $TsaS_{A578T}$ background cultivated under standard conditions (BHI, see Material and Methods for details). Scale bar: 3 µm; orange arrows indicate T6SS sheaths contracting during the timecourse. **b)** Fluorescence microscopy timecourse as in a), testing indicated different conditions in LB medium (28°C, pH 7, 1% NaCl, unless stated otherwise).

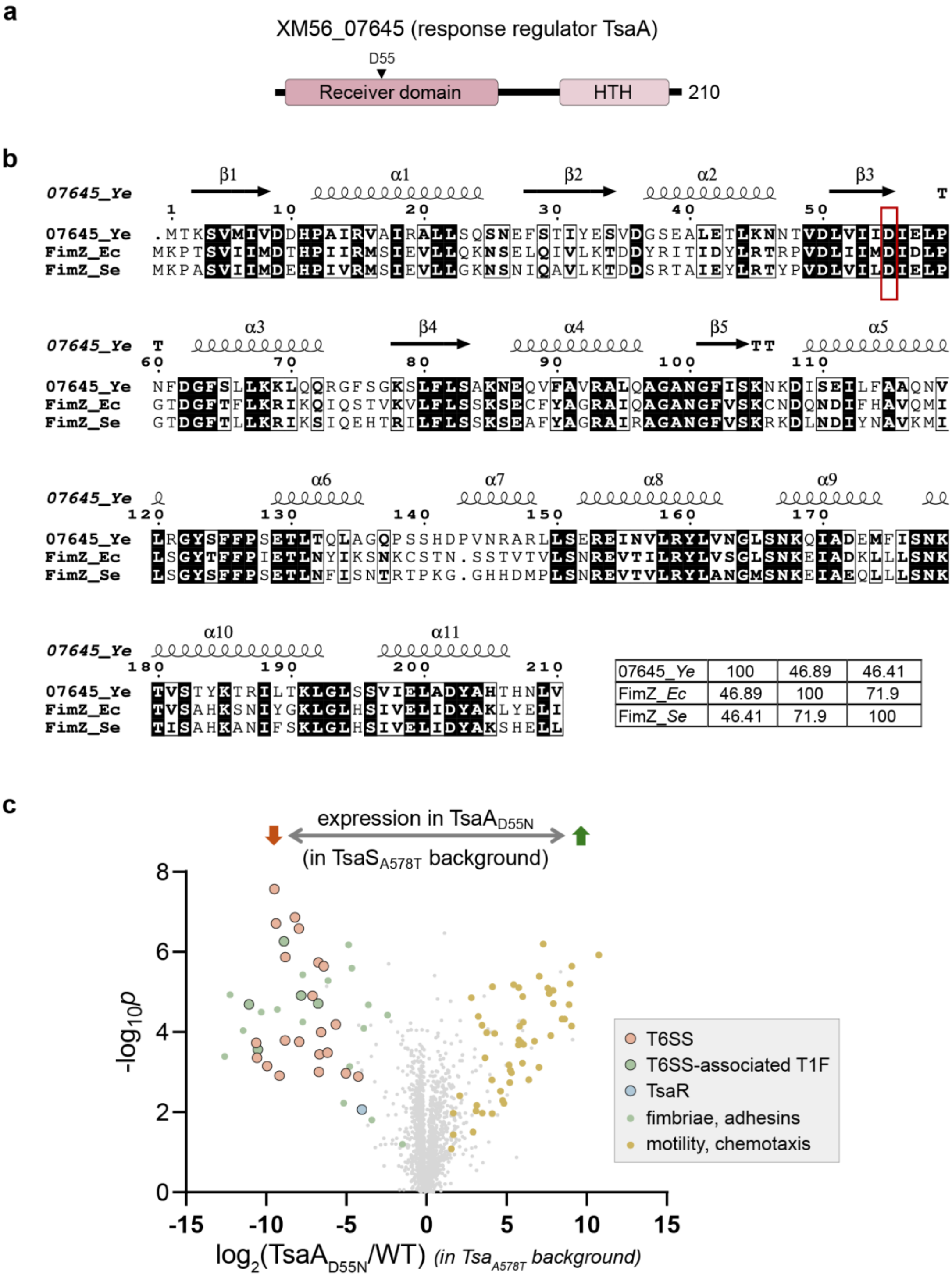



| | | | |
|---|---|---|---|
| 07645_*Ye* | 100 | 46.89 | 46.41 |
| FimZ_*Ec* | 46.89 | 100 | 71.9 |
| FimZ_*Se* | 46.41 | 71.9 | 100 |

**Figure S5: TsaA is a FimZ homolog whose phosphosite inactivation reverts the activating effect of $TsaS_{A578T}$.**

**a)** Functional domains of the response regulator-like protein TsaA predicted with InterPro. HTH, helix-turn-helix motif. **b)** Amino acid sequence alignment of *Y. enterocolitica* TsaA, *E.coli* FimZ (AIF61607.1) and *S. enterica* FimZ (WP_058650142.1) and corresponding sequence identity matrix. Red box denotes putative phosphorylation site D55/D56. **c)** Volcano plot of proteomics analysis of $TsaS_{A578T}$ $TsaA_{D55N}$ compared to $TsaS_{A578T}$ showing that inactivation of TsaA reverts the $TsaS_{A578T}$ phenotype. See **Table S5** for numerical values.

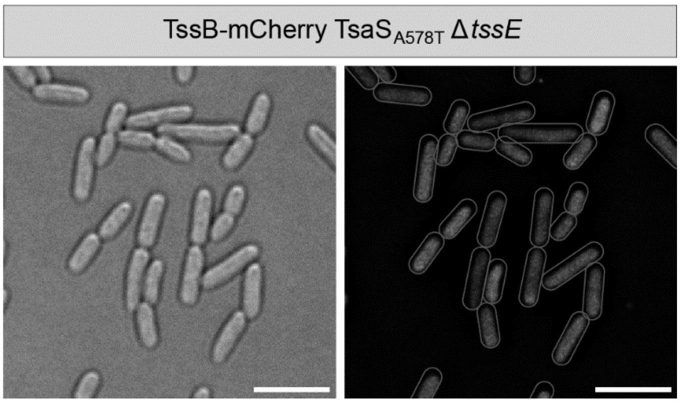


**Figure S6: TssE is required for T6SS assembly in the $TsaS_{A578T}$ background.**

Brightfield and fluorescence micrography of TssB-mCherry $TsaS_{A578T}$ Δ*tssE* showing that T6SS assembly (but not expression) is abolished in the absence of the structural T6SS component TssE. Scale bar: 5 μm.

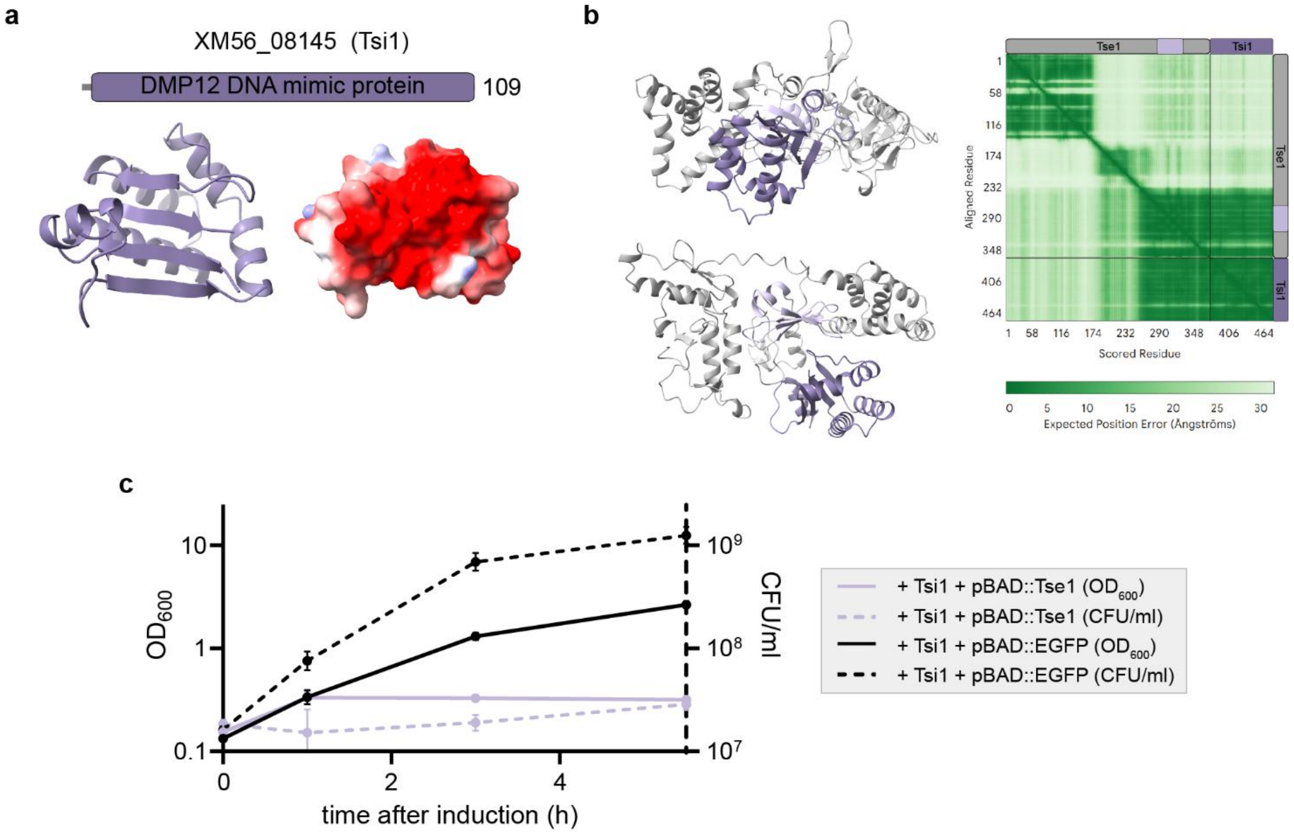


**Figure S7: The bacteriostatic T6SS effector Tse1 is predicted to interact with the DNA mimic protein Tsi1.**

**a)** Top, Interpro-predicted functional domain of Tsi1; bottom, structural prediction; right, calculated Coulombic electrostatic potential using ChimeraX; red denotes negative potential of Tsi1 surface. **b)** Alphafold3 structural modelling supports an interaction between Tse1 and Tsi1. Left, visual representation of the model in from two angles; right, predicted aligned error matrix. Colors as shown in **Fig. 7c**, BECR-like nuclease fold domain highlighted in light purple. **c)** Development of optical density ($OD_{600}$) and colony-forming units (CFU/ml) over time in indicated strains after induction of expression.

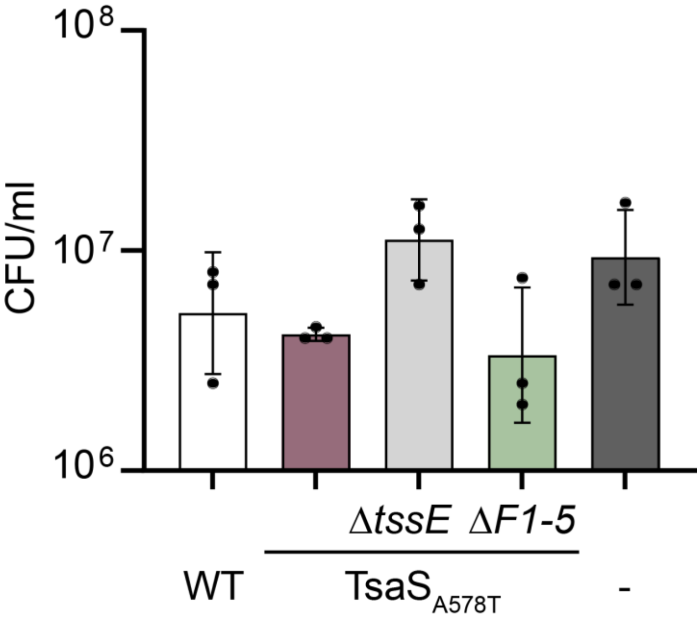


**Figure S8: T6SS/T1F expression shows a statistically non-significant effect in competition assays.**

The indicated *Y. enterocolitica* strains (WT, $TsaS_{A578T}$, and $TsaS_{A578T}$ lacking the T6SS baseplate component TssE or the fimbrial genes F1-F5 of the T6SS/T1F cluster) were co-incubated with *E. coli* Top10 on LB agar plates for 5h and the number of surviving *E. coli* was determined by dilution plating and calculation of colony forming units (CFU) per ml (see Methods for details). *E. coli* Top10 only served as a control (-). The results show a reduction of *E. coli* competing with the WT strain, which is more pronounced in competition with the $TsaS_{A578T}$ strain, and depends on the presence of TssE, but not the fimbrial genes of the cluster. $n=3$, error bars denote standard deviation. Data were log-transformed and analyzed by one-way ANOVA with pre-specified contrasts. No comparison reached $p < 0.05$ for Holm-adjusted, two-sided $p$ values.

**Table S1: BLASTp and HHPred analyses of the fimbrial proteins F1-F5.**

Top hits identified by BLASTp ClusteredNR (nr cluster seq) and HHpred database, using default parameters, with corresponding domains and scores.

| **Protein** (locus tag) | **BLASTp** | | | **HHpred** | | |
|---|---|---|---|---|---|---|
| | **Description** | **Conserved domain** | **E value** | **Hit**; Description | **Probability** | **E value** |
| **F1** (XM56_07310) | Fimbrial protein | 191-334: Fimbrial protein | 0.0 | **4XO0_A**; Protein FimH; type I pilus, catch-bond, cell adhesion, lectin | 99.84% | 9.6e-18 |
| **F2** (XM56_07335) | Fimbrial protein | 1-183: FimA | 6e-125 | **6Y7S_B**; T1F protein, A chain; FimA | 99.90% | 2.2e-20 |
| **F3** (XM56_07340) | Fimbria/pilus, periplasmic chaperone | 1-238: PRK09926 | 3e-179 | **6E14_C**; Chaperone protein FimC; pili, chaperone, usher | 99.96% | 8.3e-26 |
| **F4** (XM56_07345) | Fimbria/pilus, outer membrane usher protein | 59-888: FimD | 0.0 | **3OHN_B**; Outer membrane usher protein FimD | 100% | 1.6e-42 |
| **F5** (XM56_07350) | Fimbrial protein | 44-200: FimA | 2e-142 | **6Y7S_B**; T1F protein, A chain; FimA | 99.87% | 5.8e-19 |

### Table S2: Bacterial species co-encoding joint T6SS/T1F gene clusters

List of bacterial species where joint T6SS/T1F clusters were identified by our approach (see Methods). Gene synteny was analyzed using webFlaGs (https://server.atkinson-lab.com/webflags) (Saha et al. 2021) and NCBI EDirect. All loci that were fully recovered contain the complete set of 14 T6SS core genes; counts below 14 occur only where the locus reaches a contig end. For the accessory genes, asterisks mark loci in which the homologues of XM56_07295 and XM56_07300 are fused into a single open reading frame, which was counted as presence of both genes; 16 of the 32 incomplete sets reflect contig ends; in the remaining 16 loci one or more accessory genes were not detected. The fimbrial module comprises a chaperone, an usher and three FimA-type subunits in 98 of the 101 loci; the three exceptions carry two, four or five FimA-type subunits.

| Species | Group | # T6SS core genes | # Accessory genes | # Fimbrial genes | Location (accession, nt) |
|---|---|---|---|---|---|
| *Atlantibacter* sp. RC6 | Gamma | 14 | 6 | 5 | NZ_JACHZE010000013.1, 25178-58032 |
| *Burkholderia arboris* | Beta | 14 | 5 | 5 | NZ_JAIZQN010000023.1, 14316-47374 |
| *Burkholderia dolosa* | Beta | 14 | 5 | 5 | NZ_CP132922.1, 3197373-3229344 |
| *Burkholderia latens* | Beta | 14 | 5 | 5 | NZ_VZOJ01000026.1, 4356-37824 |
| *Burkholderia pseudomallei* | Beta | 14 | 5 | 4 | NZ_JBINZT010000002.1, 6679-38651 |
| *Burkholderia savannae* | Beta | 14 | 5 | 5 | NZ_LNJQ01000004.1, 136857-168804 |
| *Burkholderia semiarida* | Beta | 14 | 5 | 5 | NZ_JBIMPM010000023.1, 61247-94200 |
| *Burkholderia* sp. AU18528 | Beta | 14 | 5 | 5 | NZ_NKFC02000005.1, 973816-1007220 |
| *Burkholderia* sp. IDO3 | Beta | 14 | 3 | 5 | NZ_NWSG01000003.1, 30271-59565 |
| *Buttiauxella agrestis* | Gamma | 14 | 5 * | 5 | NZ_JBKGQR010000013.1, 5248-36823 |
| *Cedecea lapagei* | Gamma | 14 | 6 * | 5 | NZ_LR134201.1, 3607228-3639578 |
| *Citrobacter braakii* | Gamma | 14 | 6 | 5 | NZ_CM127095.1, 461119-493914 |
| *Citrobacter rodentium* | Gamma | 14 | 6 * | 5 | NZ_DACULX010000006.1, 4093-35783 |
| *Cronobacter dublinensis* subsp. *dublinensis* | Gamma | 14 | 6 | 5 | NZ_JAYKDI010000004.1, 20883-53853 |
| *Cronobacter malonaticus* | Gamma | 14 | 6 | 5 | NZ_JASHKK010000001.1, 177579-209971 |
| *Cronobacter sakazakii* | Gamma | 14 | 6 | 5 | NZ_QIRX01000002.1, 83469-116096 |
| *Cronobacter* sp. 153480017 3 | Gamma | 14 | 6 | 5 | NZ_JBSEYN010000002.1, 37788-70171 |
| *Dryocola boscaweniae* | Gamma | 14 | 6 * | 5 | NZ_JALHAN010000068.1, 182561-222582 |
| *Dryocola clanedunensis* subsp. *sulfonylureivorans* | Gamma | 14 | 6 * | 5 | NZ_JAERMU010000005.1, 207314-239296 |
| *Enterobacillus tribolii* | Gamma | 12 | 4 * | 5 | NZ_QRAP01000002.1, 585014-615756 |
| *Enterobacter cancerogenus* ATCC 35316 | Gamma | 14 | 6 * | 5 | NZ_GG704865.1, 612413-644259 |
| *Enterobacter cloacae* | Gamma | 12 | 4 * | 5 | NZ_JAYFUS010000022.1, 1-29168 |
| *Enterobacter ludwigii* | Gamma | 12 | 4 | 5 | NZ_JBWWTI010000007.1, 219951-249827 |
| *Enterobacter mori* | Gamma | 14 | 6 * | 5 | NZ_JBSEFU010000001.1, 605760-637557 |
| *Erwinia aphidicola* | Gamma | 14 | 6 * | 5 | NZ_JBANEK010000002.1, 153303-185711 |
| *Erwinia endophytica* | Gamma | 12 | 4 | 5 | NZ_RQVV01000007.1, 48363-78169 |
| *Erwinia mallotivora* | Gamma | 14 | 6 | 5 | NZ_VFIJ01000019.1, 46193-78979 |
| *Erwinia mediterraneensis* | Gamma | 14 | 6 | 5 | NZ_LR026978.1, 1525066-1558277 |
| *Erwinia papayae* | Gamma | 14 | 6 | 5 | NZ_CM184756.1, 2259395-2292189 |
| *Erwinia phyllosphaerae* | Gamma | 14 | 6 | 5 | NZ_JAHSPF010000006.1, 45013-77200 |
| *Erwinia psidii* | Gamma | 14 | 6 | 5 | NZ_RQRZ01000005.1, 215569-248623 |
| *Erwinia rhapontici* | Gamma | 14 | 4 | 5 | NZ_AP024329.1, 190655-221567 |
| *Erwinia sorbitola* | Gamma | 14 | 4 | 5 | NZ_CP046509.1, 158971-189792 |
| *Erwinia* sp. 009765445 | Gamma | 14 | 6 | 5 | NZ_JBYUWC010000012.1, 65758-98707 |
| *Erwinia* sp. AnSW2 5 | Gamma | 14 | 4 | 5 | NZ_JBJGXA010000001.1, 91852-122490 |
| *Erwinia* sp. HR93 | Gamma | 14 | 6 * | 5 | NZ_JAXUDP010000001.1, 2035868-2068196 |
| *Erwinia tracheiphila* | Gamma | 14 | 6 | 5 | NZ_JXNU01000003.1, 3050430-3083287 |

| | | | | | |
|---|---|---|---|---|---|
| *Ewingella americana* | Gamma | 14 | 6 | 5 | NZ_VXKG01000001.1, 761397-801104 |
| *Hafnia alvei* | Gamma | 12 | 4 * | 5 | NZ_SITJ01000059.1, 1688-31209 |
| *Intestinirhabdus alba* | Gamma | 14 | 6 * | 5 | NZ_CM202718.1, 470578-502834 |
| *Izhakiella australiensis* | Gamma | 14 | 6 | 5 | NZ_MRUL01000005.1, 103839-136511 |
| *Kosakonia oryziphila* | Gamma | 12 | 4 * | 5 | NZ_FMBC01000010.1, 1-29061 |
| *Lelliottia amnigena* | Gamma | 14 | 6 | 5 | NZ_JBUYCC010000001.1, 508502-540216 |
| *Lelliottia nimipressuralis* | Gamma | 12 | 4 | 5 | NZ_JBPJVH010000006.1, 442469-471591 |
| *Lelliottia* sp. CFBP8978 | Gamma | 14 | 6 | 5 | NZ_CM188253.1, 2037240-2069444 |
| *Lelliottia* sp. JS SCA 14 | Gamma | 14 | 4 | 5 | NZ_CP141606.1, 2324417-2355315 |
| *Lelliottia wanjuensis* | Gamma | 14 | 5 | 5 | NZ_JASSON010000028.1, 203136-234032 |
| *Morganella morganii* | Gamma | 14 | 6 | 5 | NZ_LGYC01000013.1, 183227-216761 |
| *Pantoea alhagi* | Gamma | 14 | 6 * | 5 | NZ_CP097983.1, 3762917-3796042 |
| *Pantoea ananatis* | Gamma | 14 | 6 * | 5 | NZ_JXUK01000015.1, 11817-43869 |
| *Pantoea dispersa* | Gamma | 14 | 6 | 5 | NZ_JBSPZJ010000002.1, 157748-190242 |
| *Pantoea* sp. E956 1 | Gamma | 14 | 6 * | 5 | NZ_CEUYZP010000010.1, 115996-147919 |
| *Pantoea* sp. Lu F5 004 | Gamma | 14 | 6 * | 5 | NZ_CP194946.1, 3229596-3261539 |
| *Pantoea* sp. NPDC088449 | Gamma | 14 | 6 | 5 | NZ_JBIVMT010000001.1, 247935-283762 |
| *Pantoea* sp. RCC30 1 | Gamma | 14 | 6 * | 5 | NZ_JBXUHX010000007.1, 145897-177973 |
| *Pantoea* sp. sgz302252 | Gamma | 14 | 6 | 5 | NZ_JBHDVM010000007.1, 13556-45620 |
| *Pantoea* sp. VS1 | Gamma | 14 | 6 * | 5 | NZ_NHZE01000052.1, 28327-60916 |
| *Paraburkholderia caballeronis* | Beta | 14 | 5 | 5 | NZ_SOCJ01000005.1, 60253-91179 |
| *Paraburkholderia* sp. 31 1 | Beta | 14 | 5 | 5 | NZ_VZQN01000022.1, 32276-63112 |
| *Paraburkholderia* sp. 32 | Beta | 14 | 5 | 5 | NZ_JBNDKD010000002.1, 1451720-1482555 |
| *Paraburkholderia* sp. CI2 | Beta | 14 | 5 | 5 | NZ_JACHDL010000009.1, 20132-50708 |
| *Paraburkholderia* sp. Cpub6 | Beta | 14 | 5 | 5 | NZ_JACHDM010000003.1, 204668-235190 |
| *Paraburkholderia* sp. HP33 1 | Beta | 14 | 4 | 5 | NZ_JAJEJR010000003.1, 275522-305890 |
| *Paraburkholderia* sp. MM5477 R1 | Beta | 14 | 5 | 5 | NZ_JBNDMC010000005.1, 1199375-1230156 |
| *Paraburkholderia* sp. MM6662 R1 | Beta | 14 | 5 | 5 | NZ_JBNDLV010000003.1, 1393745-1426211 |
| *Paraburkholderia* sp. RAU6 4a | Beta | 14 | 5 | 5 | NZ_JBNDKQ010000001.1, 163086-193782 |
| *Paraburkholderia* sp. SSBN10T | Beta | 14 | 3 | 5 | NZ_JBWQQI010000027.1, 67418-97606 |
| *Paraburkholderia* sp. UCT2 | Beta | 14 | 5 | 5 | NZ_VZQO01000009.1, 17977-48664 |
| *Paraburkholderia* sp. UCT31 | Beta | 14 | 5 | 5 | NZ_VZQP01000004.1, 96637-127339 |
| *Paraburkholderia* sp. WC7 3g | Beta | 14 | 5 | 5 | NZ_JBNDMA010000004.1, 264940-295450 |
| *Paraburkholderia* sp. ZP32 5 | Beta | 14 | 3 | 5 | NZ_JAJEJP010000003.1, 260902-292179 |
| *Paraburkholderia tuberum* STM678 | Beta | 14 | 5 | 5 | NZ_CADFGP010000001.1, 112165-142936 |
| *Paraherbaspirillum soli* | Beta | 14 | 4 | 7 | NZ_JBHSMT010000004.1, 19947-54907 |
| *Pseudomonas graminis* | Gamma | 12 | 2 | 5 | NZ_CDRVCL010000011.1, 143178-171591 |
| *Ralstonia* sp. 25C | Beta | 14 | 5 | 6 | NZ_CP196737.1, 1081727-1111454 |
| *Rosenbergiella epipactidis* | Gamma | 14 | 5 | 5 | NZ_JABBFQ010000003.1, 39832-71600 |
| *Rosenbergiella gaditana* | Gamma | 14 | 6 * | 5 | NZ_JABBFR010000003.1, 189114-221508 |
| *Rosenbergiella nectarea* | Gamma | 12 | 4 | 5 | NZ_FOGC01000014.1, 1-30097 |
| *Rouxiella* sp. Mn2063 | Gamma | 12 | 4 | 5 | NZ_JBMOUD010000020.1, 31855-62210 |
| *Scandinavium goeteborgense* | Gamma | 14 | 5 * | 5 | NZ_JBIVBZ010000006.1, 32020-64132 |
| *Scandinavium* sp. UTDF21 P1B | Gamma | 14 | 6 | 5 | NZ_JBFLVD010000002.1, 40985-72957 |
| *Serratia plymuthica* | Gamma | 14 | 6 * | 5 | NZ_AP035790.1, 922318-955308 |
| *Serratia proteamaculans* | Gamma | 14 | 4 | 5 | NZ_CDRVFR010000010.1, 105026-136408 |
| *Serratia* sp. 22264 | Gamma | 14 | 6 * | 5 | NZ_JBQEOY010000003.1, 72512-104827 |
| *Serratia* sp. NA 112 1 | Gamma | 12 | 4 | 5 | NZ_JBQZFO010000012.1, 113945-144040 |
| *Serratia* sp. UGAL515B 01 | Gamma | 14 | 6 | 5 | NZ_CP109901.1, 317235-377856 |
| *Siccibacter colletis* | Gamma | 14 | 5 | 5 | NZ_CP188041.1, 668623-700351 |

| | | | | | |
|---|---|---|---|---|---|
| *Siccibacter turicensis* | Gamma | 14 | 5 | 5 | NZ_CM188240.1, 3410863-3442563 |
| *Yersinia aldovae* | Gamma | 12 | 4 | 5 | NZ_CQCP01000008.1, 1-30295 |
| *Yersinia artesiana* | Gamma | 14 | 6 | 5 | NZ_CACVAC010000001.1, 234519-267838 |
| *Yersinia enterocolitica* | Gamma | 14 | 6 | 5 | NZ_CP011286.1, 1643895-1677369 |
| *Yersinia fenwicki* | Gamma | 14 | 6 | 5 | NZ_CP170755.1, 2851412-2885812 |
| *Yersinia hibernica* | Gamma | 12 | 4 | 5 | NZ_JBGEGZ010000026.1, 34306-64783 |
| *Yersinia intermedia* | Gamma | 12 | 4 | 5 | NZ_CQCT01000003.1, 1-30321 |
| *Yersinia mollaretii* | Gamma | 12 | 4 | 5 | NZ_CAWREF010000027.1, 223386-254224 |
| *Yersinia pekkanenii* | Gamma | 14 | 6 | 5 | NZ_CQAZ01000023.1, 30061-62603 |
| *Yersinia pestis* CO92 | Gamma | 14 | 6 | 5 | NC_003143.1, 3176049-3196678 and 2965142-2971691 |
| *Yersinia pseudotuberculosis* | Gamma | 14 | 6 | 5 | NZ_CPWG01000008.1, 35939-69571 |
| *Yersinia rohdei* | Gamma | 14 | 6 | 5 | NZ_CP009787.1, 3471571-3505871 |
| *Yersinia similis* | Gamma | 14 | 6 | 5 | NZ_CP007230.1, 4742487-4776587 |
| *Yersinia* sp. LJYL362 | Gamma | 12 | 4 | 5 | NZ_JBLWEX010000293.1, 9635-40211 |

**Table S3: Upregulation of T6SS/T1F protein expression by the TsaR transcriptional factor.**

$Log_2$ protein intensities from label-free proteomics analysis for all detected proteins of the T6SS/T1F cluster in WT *Y. enterocolitica* TssB-mCherry and a strain overexpressing the T6SS/T1F-adjacent transcription factor ($TsaR^+$). Yellow background denotes $p < 0.01$. # pept., number of total detected peptides.

| Uniprot Protein Identifier | Protein | $Log_2$ mean intensity | | $Log_2$ intens. ratio | $p$ value | Individual $log_2$ intensities | | | | | | |
|---|---|---|---|---|---|---|---|---|---|---|---|---|
| | | **WT** | **$TsaR^+$** | | | WT 1 | WT 2 | WT 3 | $TsaR^+$ 1 | $TsaR^+$ 2 | $TsaR^+$ 3 | **# pept.** |
| A0A0E1NDX9 | TsaR | 21.98 | 31.30 | 9.31 | 0.000 | 22.07 | 21.89 | 21.98 | 30.81 | 31.24 | 31.70 | 31 |
| A0A0E1NPE5 | XM56_07290 | 23.16 | 24.84 | 1.68 | 0.000 | 23.51 | 22.95 | 22.94 | 25.02 | 24.75 | 24.72 | 5 |
| A0A0E1NGC0 | XM56_07305 | 19.76 | 19.94 | 0.18 | 0.465 | 19.44 | 20.37 | 19.20 | 19.71 | 20.17 | 19.92 | 2 |
| A0A0E1NIY0 | F1/FimH | 17.91 | 20.02 | 2.11 | 0.027 | 19.02 | 15.85 | 17.14 | 20.48 | 19.12 | 20.13 | 1 |
| A0A0E1NL07 | ClpV | 23.92 | 27.20 | 3.28 | 0.000 | 24.21 | 24.10 | 23.28 | 27.39 | 27.58 | 26.35 | 32 |
| A0A0H3NTF9 | F2/FimA | 19.27 | 23.56 | 4.29 | 0.002 | 17.19 | 19.27 | 20.09 | 23.70 | 24.10 | 22.34 | 2 |
| A0A0E1NEX4 | F3/FimC | 23.06 | 26.18 | 3.13 | 0.023 | 18.93 | 24.60 | 17.37 | 26.34 | 26.36 | 25.78 | 9 |
| A0A0E1NFI0 | TssB | 20.65 | 24.26 | 3.61 | 0.000 | 20.57 | 20.57 | 20.80 | 24.52 | 24.32 | 23.87 | 3 |
| A0A0E1NLJ9 | TssC | 19.20 | 23.60 | 4.40 | 0.000 | 18.90 | 18.36 | 19.90 | 23.76 | 24.12 | 22.40 | 12 |
| A0A0E1NF06 | Hcp | 25.59 | 29.47 | 3.88 | 0.000 | 25.32 | 25.12 | 26.13 | 29.83 | 29.82 | 28.28 | 26 |
| A0A0E1NDW3 | TssK | 19.75 | 20.26 | 0.51 | 0.068 | 20.15 | 19.42 | 19.60 | 20.44 | 20.34 | 19.96 | 3 |
| A0A7T9XZT4 | TssL | 19.35 | 20.58 | 1.23 | 0.139 | 18.97 | 20.46 | 15.33 | 20.55 | 20.98 | 20.06 | 5 |
| A0A0H5G5Y5 | TssM | 19.59 | 20.88 | 1.29 | 0.209 | 16.04 | 19.84 | 20.39 | 21.11 | 21.47 | 19.23 | 5 |
| A0A0E1NJQ4 | XM56_07405 | 22.00 | 23.94 | 1.94 | 0.000 | 22.02 | 21.97 | 22.00 | 24.25 | 23.72 | 23.79 | 6 |

**Table S4: Differential regulation of proteins in the T6SS* strain.**

All *Y. enterocolitica* genomic proteins (GenBank accession CP011286.1) with >8-fold up- or downregulation in T6SS* vs. WT, $p < 0.01$ and number of detected peptides (# pept.) ≥ 3 are included in the list, and ordered according to their expression ratio T6SS*/WT. As one WT sample could not be sufficiently solubilized, $n$=2 for WT. NA, not detected (respective mean intensities, indicated by grey italics, use imputed values).

| Uniprot Protein Identifier | Protein | $Log_2$ mean intensity | | $Log_2$ intens. ratio | $p$ value | Individual $log_2$ intensities | | | | | # pept. |
|---|---|---|---|---|---|---|---|---|---|---|---|
| | | **WT** | **T6SS*** | | | WT 1 | WT 2 | T6SS* 1 | T6SS* 2 | T6SS* 3 | |
| F4N500 | Big-1 domain-containing protein | 18.86 | 30.19 | 11.33 | 0.000 | 18.65 | 19.04 | 29.94 | 30.35 | 30.24 | 38 |
| A0A0E1NDW3 | TssK | *20.23* | 30.09 | 9.85 | 0.001 | NA | 19.58 | 30.14 | 30.13 | 29.98 | 29 |
| A0A0E1NJ14 | Fimbrial chaperone | *20.08* | 29.62 | 9.54 | 0.000 | NA | 20.00 | 29.69 | 29.62 | 29.55 | 22 |
| A0A0E1NGC0 | XM56_07305 | 18.58 | 27.94 | 9.36 | 0.000 | 18.34 | 18.79 | 28.00 | 28.00 | 27.82 | 16 |
| A0A0H5G5Y5 | TssM | *21.47* | 30.71 | 9.23 | 0.001 | 20.69 | NA | 30.67 | 30.79 | 30.66 | 78 |
| A0A0E1NF71 | F4/FimD | 21.31 | 30.44 | 9.13 | 0.002 | 21.86 | 20.39 | 30.35 | 30.57 | 30.39 | 38 |
| A0A7T9XZT4 | TssL | *20.06* | 28.95 | 8.89 | 0.004 | 18.79 | NA | 28.87 | 29.07 | 28.92 | 23 |
| F4MWF9 | Outer membrane usher protein | *19.63* | 27.90 | 8.27 | 0.006 | NA | 18.30 | 27.89 | 27.92 | 27.90 | 25 |
| A0A0E1NJX3 | Putative fimbrial protein | 23.17 | 31.24 | 8.07 | 0.000 | 23.51 | 22.73 | 31.17 | 31.39 | 31.16 | 4 |
| A0A0E1NLJ9 | TssC | 25.86 | 33.88 | 8.02 | 0.000 | 25.66 | 26.03 | 33.99 | 33.92 | 33.72 | 54 |
| A0A0E1NL07 | ClpV | 25.07 | 32.99 | 7.92 | 0.000 | 25.04 | 25.10 | 32.97 | 33.05 | 32.95 | 81 |
| A0A0N9MT58 | VgrG | 23.52 | 31.15 | 7.63 | 0.000 | 23.32 | 23.70 | 31.11 | 31.28 | 31.06 | 36 |
| A0A7U0AUN8 | Fimbrial protein | 23.76 | 31.27 | 7.51 | 0.000 | 23.90 | 23.60 | 31.19 | 31.42 | 31.17 | 11 |
| A0A0E1NFI0 | TssB | 24.91 | 32.40 | 7.49 | 0.000 | 24.64 | 25.13 | 32.53 | 32.35 | 32.30 | 22 |
| A0A0E1NMJ5 | Beta-fimbriae major subunit | 25.93 | 33.32 | 7.39 | 0.001 | 26.14 | 25.67 | 32.88 | 33.62 | 33.36 | 11 |
| A0A0E1NEX4 | F3/FimC | 24.24 | 31.52 | 7.28 | 0.002 | 23.61 | 24.67 | 31.46 | 31.68 | 31.40 | 26 |
| F4N2N6 | Autotransporter domain protein | *20.26* | 27.49 | 7.23 | 0.000 | NA | NA | 27.37 | 27.58 | 27.52 | 17 |
| A0A0E1NIJ6 | Outer membrane usher protein | 19.37 | 26.43 | 7.06 | 0.000 | 19.49 | 19.24 | 26.37 | 26.40 | 26.52 | 9 |
| A0A7T9XZQ4 | TssJ | *21.15* | 28.13 | 6.98 | 0.000 | NA | NA | 28.07 | 28.23 | 28.09 | 10 |
| A0A0E1NF06 | Hcp | 29.42 | 36.35 | 6.93 | 0.000 | 29.31 | 29.53 | 36.26 | 36.43 | 36.34 | 45 |
| A0A7U7FZW0 | TssA | *21.29* | 28.11 | 6.82 | 0.008 | NA | NA | 28.14 | 28.14 | 28.06 | 14 |
| A0A0E1NDG7 | TssF | *21.72* | 28.38 | 6.66 | 0.001 | NA | NA | 28.31 | 28.46 | 28.37 | 27 |

| | | | | | | | | | | | |
|---|---|---|---|---|---|---|---|---|---|---|---|
| A0A0E1NPE5 | XM56_07290 | 24.49 | 30.97 | 6.48 | 0.004 | 23.61 | 25.03 | 30.93 | 30.99 | 30.99 | 17 |
| A0A0E1NJQ4 | XM56_07405 | 25.85 | 31.19 | 5.35 | 0.000 | 25.68 | 25.99 | 31.06 | 31.26 | 31.25 | 27 |
| A0A0E1NCZ7 | Beta-fimbriae major subunit | *20.23* | 25.57 | 5.34 | 0.000 | NA | NA | 25.62 | 25.58 | 25.50 | 5 |
| A0A0E1NK22 | F5/FimA | *22.66* | 27.48 | 4.82 | 0.000 | NA | NA | 27.60 | 27.24 | 27.58 | 3 |
| A0A0E1NFW0 | TssG | *20.37* | 24.80 | 4.42 | 0.006 | NA | NA | 24.35 | 24.95 | 25.00 | 6 |
| A0A0H3NND1 | XM56_07295 | *21.68* | 26.04 | 4.35 | 0.005 | NA | NA | 26.16 | 26.10 | 25.83 | 12 |
| A0A0H3P0M2 | XM56_16870 | *20.62* | 24.53 | 3.91 | 0.006 | NA | NA | 24.39 | 24.63 | 24.57 | 5 |
| A0A0N9MKF9 | PTS system subunits IIBC | 18.93 | 22.81 | 3.87 | 0.006 | 18.43 | 19.30 | 22.77 | 22.66 | 22.97 | 5 |
| A0A0E1NC86 | XM56_07400 | *21.01* | 24.81 | 3.80 | 0.008 | NA | NA | 24.53 | 25.08 | 24.77 | 7 |
| A0A0E1NGN6 | Methyl-accepting chemotaxis prot. | 27.50 | 23.11 | -4.39 | 0.002 | 27.08 | 27.82 | 23.08 | 23.12 | 23.13 | 17 |
| A0A0E1NHX4 | Put. methyl-accepting chemotaxis prot. | 26.27 | *20.94* | -5.33 | 0.004 | 25.89 | 26.58 | NA | NA | NA | 8 |
| A0A0E8LW79 | Flagellar L-ring protein | 26.71 | 21.27 | -5.44 | 0.004 | 26.23 | 27.07 | 20.88 | 21.51 | 21.35 | 7 |
| A0A0E8LVG6 | FliG | 26.33 | *20.73* | -5.60 | 0.007 | 25.60 | 26.81 | NA | NA | NA | 10 |
| F4N082 | Chemotaxis protein CheA | 27.79 | 21.86 | -5.93 | 0.004 | 27.24 | 28.19 | 22.20 | 21.57 | 21.73 | 18 |
| A0A0E1NLL8 | Flagellar hook protein 1 | 27.54 | *21.26* | -6.28 | 0.008 | 26.93 | 27.96 | NA | NA | NA | 15 |
| C9EHF3 | Flagellin | 28.46 | *21.32* | -7.13 | 0.008 | 27.95 | 28.83 | NA | NA | NA | 4 |
| A0A0E1NF18 | Methyl-accept. chemotax. prot. | 28.22 | *20.99* | -7.23 | 0.006 | 27.57 | 28.67 | NA | NA | NA | 20 |
| A0A7T9XZS5 | Tar ligand binding protein | 28.82 | *20.82* | -8.00 | 0.004 | 28.16 | 29.27 | NA | NA | NA | 16 |
| C9EHF4 | Flagellin | 32.48 | *22.16* | -10.3 | 0.002 | 31.93 | 32.87 | 22.80 | NA | NA | 34 |

**Table S5: Differential regulation of proteins in strains involved in the regulation of the T6SS/T1F system.**

All *Y. enterocolitica* genomic proteins (GenBank accession CP011286.1) with >8-fold up- or downregulation in $TsaS_{A578T}$ (indicated as HK* in table) vs. WT, $p < 0.01$ in this comparison, and number of detected peptides (# pept.) ≥ 3, and an average of at least one detected peptide per sample are included in the list, and ordered according to their expression ratio $TsaS_{A578T}$/WT. TsaR, TsaS, TsaA included for additional information. Yellow background denotes $p < 0.01$. Grey italic intensity value indicate the inclusion of imputed values where no peptide was detected in at least one of the three replicates.

| Uniprot Protein Identifier | Protein | $Log_2$ mean intensity | | | | | $Log_2$ intensity ratio | | | | *p* values | | | | # pept. |
|---|---|---|---|---|---|---|---|---|---|---|---|---|---|---|---|
| | | **WT** | **HK*** | **HK* $TsaA_{D55N}$** | **HK* dTsaR** | **HK* dTssE** | **HK* vs. WT** | **HK* $TsaA_{D55N}$ vs. WT** | **HK* dTsaR vs. HK*** | **HK* dTssE vs. HK*** | **HK* vs. WT** | **HK* $TsaA_{D55N}$ vs. WT** | **HK* dTsaR vs. HK*** | **HK* dTssE vs. HK*** | |
| A0A0E1NMJ5 | Beta-fimbriae major subunit | 21.12 | 34.80 | *22.20* | 34.60 | 34.65 | 13.68 | 1.08 | -0.20 | -0.15 | 0.000 | 0.494 | 0.407 | 0.541 | 10 |
| A0A0E1NJX3 | Putative fimbrial protein | *21.27* | 33.28 | *21.83* | 32.93 | 33.30 | 12.01 | 0.56 | -0.35 | 0.02 | 0.000 | 0.358 | 0.815 | 0.683 | 5 |
| A0A0E1NL07 | ClpV | 21.33 | 33.26 | *22.69* | 25.77 | 33.27 | 11.94 | 1.36 | -7.49 | 0.01 | 0.000 | 0.546 | 0.000 | 0.993 | 73 |
| A0A0E1NEX4 | FimC | 21.41 | 32.95 | 21.88 | 24.89 | 32.83 | 11.54 | 0.46 | -8.06 | -0.12 | 0.000 | 0.550 | 0.000 | 0.362 | 27 |
| A0A7U0AUN8 | Fimbrial protein | 21.47 | 32.75 | 20.49 | 32.36 | 32.43 | 11.28 | -0.98 | -0.40 | -0.32 | 0.000 | 0.180 | 0.012 | 0.018 | 11 |
| A0A0E1NF71 | F4/FimD | *21.48* | 32.15 | *21.61* | 22.32 | 31.98 | 10.67 | 0.13 | -9.83 | -0.17 | 0.000 | 0.968 | 0.000 | 0.086 | 48 |
| A0A0H5G5Y5 | TssM | *21.03* | 31.48 | *21.54* | 20.50 | 31.34 | 10.44 | 0.50 | -11.0 | -0.14 | 0.000 | 0.887 | 0.000 | 0.311 | 77 |
| A0A7T9XZT4 | TssL | *20.07* | 30.39 | *19.75* | 19.94 | 30.33 | 10.32 | -0.31 | -10.4 | -0.06 | 0.000 | 0.669 | 0.000 | 0.612 | 33 |
| A0A0E1NIY0 | F1/FimH | *20.99* | 31.02 | *22.12* | *21.12* | 30.92 | 10.02 | 1.13 | -9.90 | -0.09 | 0.000 | 0.099 | 0.000 | 0.318 | 14 |
| A0A0E1NDW3 | TssK | *21.30* | 31.30 | *22.12* | *21.79* | 31.08 | 10.00 | 0.82 | -9.51 | -0.22 | 0.001 | 0.652 | 0.001 | 0.072 | 24 |
| F4N500 | Big-1 domain-containing protein | *21.37* | 31.27 | *20.96* | 29.66 | 31.16 | 9.89 | -0.41 | -1.61 | -0.10 | 0.000 | 0.650 | 0.000 | 0.446 | 24 |
| A0A0E1NK86 | Tse1 | 21.37 | 30.91 | 22.09 | 30.13 | 30.99 | 9.54 | 0.72 | -0.78 | 0.08 | 0.000 | 0.210 | 0.001 | 0.196 | 35 |
| A0A0E1NLJ9 | TssC | 25.51 | 34.96 | 25.47 | 25.47 | 34.89 | 9.46 | -0.03 | -9.49 | -0.07 | 0.000 | 0.886 | 0.000 | 0.262 | 55 |
| A0A0E1NF06 | Hcp | 28.05 | 37.50 | 28.11 | 28.94 | 37.58 | 9.46 | 0.06 | -8.56 | 0.08 | 0.000 | 0.606 | 0.000 | 0.527 | 52 |
| A0A0E1NDG7 | TssF | *20.14* | 29.42 | *22.31* | *21.59* | 29.01 | 9.28 | 2.17 | -7.83 | -0.41 | 0.000 | 0.013 | 0.000 | 0.052 | 28 |
| A0A0E1NK22 | F5/FimA | *20.62* | 29.59 | *21.76* | *21.42* | 29.52 | 8.96 | 1.14 | -8.17 | -0.06 | 0.000 | 0.157 | 0.000 | 0.871 | 6 |
| F4N2N6 | Autotransporter domain protein | *20.19* | 28.48 | *20.75* | 28.41 | 28.29 | 8.29 | 0.56 | -0.07 | -0.19 | 0.000 | 0.237 | 0.776 | 0.443 | 10 |
| A0A0N9MT58 | VgrG | 24.21 | 32.43 | 24.47 | 24.70 | 32.42 | 8.22 | 0.27 | -7.73 | -0.01 | 0.000 | 0.256 | 0.000 | 0.892 | 36 |

| | | | | | | | | | | | | | | | |
|---|---|---|---|---|---|---|---|---|---|---|---|---|---|---|---|
| A0A0E1NFI0 | TssB | 24.79 | 32.94 | 24.99 | 25.02 | 33.46 | 8.15 | 0.20 | -7.92 | 0.52 | 0.000 | 0.268 | 0.000 | 0.251 | 24 |
| A0A0E1NJ14 | Fimbrial chaperone | 22.00 | 30.01 | *20.70* | 30.42 | 30.13 | 8.01 | -1.30 | 0.41 | 0.12 | 0.000 | 0.040 | 0.015 | 0.344 | 19 |
| A0A7T9XZQ4 | TssJ | *21.98* | 29.90 | *21.07* | *22.85* | 29.65 | 7.92 | -0.92 | -7.05 | -0.25 | 0.001 | 0.524 | 0.001 | 0.039 | 12 |
| A0A7U7FZW0 | TssA | *20.79* | 28.32 | *21.62* | *21.85* | 28.11 | 7.54 | 0.83 | -6.47 | -0.22 | 0.000 | 0.590 | 0.001 | 0.004 | 11 |
| A0A0E1NGC0 | XM56_07305 | *22.05* | 29.30 | *21.08* | *22.53* | 29.30 | 7.25 | -0.97 | -6.77 | 0.00 | 0.001 | 0.586 | 0.001 | 0.929 | 17 |
| F4MWF9 | Outer membrane usher protein | 21.76 | 28.83 | 22.07 | 28.84 | 28.79 | 7.08 | 0.31 | 0.01 | -0.04 | 0.000 | 0.377 | 0.922 | 0.785 | 24 |
| A0A0E1NJQ4 | XM56_07405 | 25.46 | 32.20 | 25.45 | 24.84 | 31.73 | 6.74 | -0.01 | -7.36 | -0.47 | 0.000 | 0.929 | 0.000 | 0.012 | 26 |
| A0A7T9XSL5 | XM56_07300 | *21.36* | 28.01 | *21.33* | *20.92* | 27.88 | 6.65 | -0.03 | -7.09 | -0.13 | 0.000 | 0.865 | 0.000 | 0.061 | 3 |
| A0A0E1NPE5 | XM56_07290 | 25.81 | 32.38 | 25.97 | 25.83 | 32.16 | 6.57 | 0.16 | -6.55 | -0.22 | 0.000 | 0.033 | 0.000 | 0.257 | 19 |
| A0A7T9XS16 | HTH transcriptional regulator | *21.24* | 27.65 | *21.02* | 27.71 | 27.76 | 6.41 | -0.22 | 0.06 | 0.11 | 0.000 | 0.773 | 0.648 | 0.568 | 9 |
| A0A0E1NCZ7 | Beta-fimbriae major subunit | *22.36* | 28.76 | *21.03* | 28.58 | 28.57 | 6.39 | -1.33 | -0.17 | -0.19 | 0.003 | 0.626 | 0.260 | 0.250 | 4 |
| A0A0E1NIJ6 | Outer membrane usher protein | *21.37* | 27.67 | *22.51* | 27.58 | 27.40 | 6.30 | 1.14 | -0.10 | -0.27 | 0.000 | 0.735 | 0.621 | 0.221 | 13 |
| A0A0E1NK49 | TssE | *22.28* | 28.40 | *22.74* | *22.23* | *21.75* | 6.13 | 0.46 | -6.17 | -6.65 | 0.002 | 0.425 | 0.000 | 0.000 | 11 |
| A0A0E1NC86 | XM56_07400 | *21.84* | 27.94 | *21.36* | *21.11* | 27.82 | 6.10 | -0.48 | -6.83 | -0.12 | 0.000 | 0.348 | 0.000 | 0.387 | 17 |
| A0A0H3NND1 | XM56_07295 | *21.69* | 27.72 | *21.55* | *20.71* | 27.68 | 6.03 | -0.14 | -7.01 | -0.04 | 0.000 | 0.750 | 0.000 | 0.746 | 16 |
| A0A0E1NFI9 | Putative phage membrane protein | 21.37 | 26.79 | *20.56* | *21.41* | 27.08 | 5.43 | -0.80 | -5.39 | 0.29 | 0.000 | 0.016 | 0.000 | 0.225 | 4 |
| A0A0E1NFW0 | TssG | *21.19* | 26.55 | *21.53* | *20.23* | 25.68 | 5.36 | 0.34 | -6.32 | -0.87 | 0.000 | 0.787 | 0.000 | 0.001 | 7 |
| F4MWF8 | Chaperone protein ecpD | 24.58 | 29.78 | 24.92 | 29.80 | 29.64 | 5.20 | 0.34 | 0.03 | -0.14 | 0.000 | 0.064 | 0.815 | 0.204 | 14 |
| A0A0H5HSP5 | Beta-fimbriae major subunit | *21.80* | 26.63 | *20.48* | 26.34 | 26.55 | 4.83 | -1.32 | -0.29 | -0.08 | 0.000 | 0.036 | 0.140 | 0.681 | 3 |
| A0A0E1NND1 | Putative pilus chaperone, PapD family | 24.21 | 28.98 | 24.33 | 28.97 | 28.78 | 4.76 | 0.11 | -0.01 | -0.20 | 0.000 | 0.424 | 0.968 | 0.174 | 11 |
| F4MWG0 | Fimbrial-type adhesion domain-containing protein | 23.33 | 27.62 | 23.99 | 27.72 | 27.53 | 4.29 | 0.66 | 0.11 | -0.08 | 0.000 | 0.012 | 0.471 | 0.647 | 10 |
| A0A0E1NDY6 | Uncharacterized protein | 24.58 | 28.20 | 24.73 | 28.05 | 28.17 | 3.62 | 0.15 | -0.16 | -0.04 | 0.000 | 0.553 | 0.284 | 0.826 | 5 |
| A0A0H3P0M2 | XM56_16870 | *21.40* | 24.92 | *21.70* | *21.80* | 25.09 | 3.53 | 0.30 | -3.12 | 0.16 | 0.002 | 0.618 | 0.012 | 0.578 | 5 |
| A0A7U7G265 | Putative N-acetylmannosamine-6-phosphate 2-epimerase | 25.90 | 29.33 | 26.71 | 27.20 | 28.69 | 3.43 | 0.81 | -2.13 | -0.64 | 0.000 | 0.153 | 0.034 | 0.357 | 10 |
| *A0A0E1NDX9* | *Transcription factor TsaR* | *21.96* | 24.98 | *20.94* | 21.17 | 24.80 | 3.01 | -1.02 | -3.81 | -0.17 | 0.014 | 0.416 | 0.009 | 0.422 | 3 |
| *A0A7T9XSQ9* | *TCS histidine kinase TsaS* | 23.40 | 24.40 | 23.78 | 24.21 | 24.32 | 1.00 | 0.39 | -0.19 | -0.08 | 0.009 | 0.008 | 0.478 | 0.794 | 8 |
| *A0A0E1NCI0* | *TCS response regulator TsaA* | 27.47 | 27.95 | 27.25 | 27.78 | 27.80 | 0.49 | -0.22 | -0.17 | -0.15 | 0.001 | 0.083 | 0.089 | 0.104 | 9 |

| | | | | | | | | | | | | | | | |
|---|---|---|---|---|---|---|---|---|---|---|---|---|---|---|---|
| A0A0E1NLB7 | Cyclic diguanyl.phosphodiesterase domain-containing protein | 27.07 | 23.76 | 26.77 | 26.25 | 25.59 | -3.32 | -0.30 | 2.49 | 1.84 | 0.000 | 0.086 | 0.002 | 0.321 | 7 |
| P0C2V6 | Negative regulator of flagellin synthesis | 29.74 | 26.39 | 29.86 | 26.44 | 26.36 | -3.34 | 0.13 | 0.04 | -0.03 | 0.000 | 0.045 | 0.759 | 0.925 | 14 |
| A0A0E1NE05 | Flagellar biosynthetic protein FliP | 24.18 | *20.83* | 23.97 | *20.09* | *22.07* | -3.35 | -0.21 | -0.73 | 1.25 | 0.004 | 0.507 | 0.430 | 0.283 | 4 |
| Q93P00 | Chemotaxis protein CheY | 24.49 | *21.05* | 24.71 | 20.42 | 20.59 | -3.44 | 0.22 | -0.63 | -0.46 | 0.000 | 0.539 | 0.103 | 0.181 | 3 |
| A0A0E1NC53 | Methyl-accepting chemotaxis protein | 25.34 | *21.87* | 24.96 | *23.39* | *21.87* | -3.47 | -0.38 | 1.52 | 0.00 | 0.009 | 0.438 | 0.260 | 0.959 | 14 |
| Q56887 | Flagellar biosynthesis protein FlhA | 25.65 | 22.18 | 25.42 | 22.30 | 22.42 | -3.48 | -0.23 | 0.12 | 0.25 | 0.000 | 0.357 | 0.788 | 0.130 | 7 |
| F4N3A8 | Protein TonB | 24.73 | *21.25* | 24.64 | 24.37 | *21.43* | -3.48 | -0.09 | 3.12 | 0.18 | 0.001 | 0.824 | 0.016 | 0.940 | 8 |
| A0A0E1NJD7 | Phosphate starvation-inducible protein PhoH | 27.31 | 23.73 | 26.59 | 25.70 | 26.99 | -3.57 | -0.72 | 1.96 | 3.26 | 0.001 | 0.347 | 0.249 | 0.080 | 8 |
| A0A0E1NHQ7 | Molybdopterin biosynthesis protein MoeB | 28.46 | 24.83 | 28.67 | 28.42 | 25.08 | -3.63 | 0.21 | 3.59 | 0.25 | 0.000 | 0.223 | 0.000 | 0.281 | 6 |
| A0A0E1NI28 | Aromatic amino acid lyase | 22.74 | *19.10* | 22.19 | 19.30 | 20.99 | -3.64 | -0.56 | 0.20 | 1.89 | 0.001 | 0.422 | 0.346 | 0.284 | 4 |
| Q93P01 | Protein phosphatase CheZ | 28.14 | 24.45 | 28.05 | 24.73 | 24.56 | -3.69 | -0.09 | 0.28 | 0.11 | 0.000 | 0.587 | 0.060 | 0.459 | 6 |
| A0A0E1NAR6 | TerB N-terminal domain-containing protein | 24.33 | *20.63* | 24.43 | *22.22* | *21.70* | -3.71 | 0.09 | 1.59 | 1.07 | 0.004 | 0.682 | 0.073 | 0.197 | 8 |
| A0A0E1NB28 | Flagellar transcriptional regulator FlhD | 25.74 | *21.87* | 25.37 | 21.41 | *21.71* | -3.87 | -0.37 | -0.47 | -0.16 | 0.008 | 0.181 | 0.982 | 0.993 | 5 |
| A0A0E1NJX5 | Flagellar hook-associated protein FlgL | 25.89 | *21.84* | 25.61 | *21.73* | *20.54* | -4.04 | -0.28 | -0.12 | -1.31 | 0.000 | 0.185 | 0.486 | 0.046 | 5 |
| A0A0H5FM68 | Uncharacterized protein | 26.89 | *22.68* | 26.73 | *21.25* | *20.41* | -4.22 | -0.17 | -1.43 | -2.26 | 0.000 | 0.406 | 0.046 | 0.007 | 15 |
| F4N3A5 | Protein fecR | 25.07 | 20.84 | 24.78 | 24.01 | 21.58 | -4.23 | -0.29 | 3.17 | 0.74 | 0.003 | 0.575 | 0.015 | 0.326 | 7 |
| A0A0E1NDB0 | Chemotaxis protein CheW | 29.37 | 25.11 | 29.24 | 25.10 | 24.88 | -4.26 | -0.13 | -0.01 | -0.23 | 0.000 | 0.677 | 0.959 | 0.350 | 10 |
| A0A0E1NFR4 | Flagellar FliJ protein | 26.52 | *22.22* | 26.31 | *21.00* | *21.67* | -4.30 | -0.21 | -1.23 | -0.56 | 0.001 | 0.275 | 0.156 | 0.553 | 4 |
| A0A7T9XWZ0 | HAMP domain-containing protein | 26.60 | *21.84* | 26.51 | *21.67* | *22.20* | -4.76 | -0.09 | -0.17 | 0.36 | 0.000 | 0.760 | 0.737 | 0.863 | 12 |
| A0A0E1NKD9 | Putative methyl-accepting chemotaxis protein | 26.64 | *21.83* | 26.46 | *21.33* | *21.54* | -4.81 | -0.18 | -0.49 | -0.28 | 0.003 | 0.708 | 0.786 | 0.723 | 13 |
| A0A0E1NJZ6 | Flagella synthesis protein FlgN | 27.09 | *22.21* | 26.96 | *20.79* | *21.71* | -4.88 | -0.12 | -1.42 | -0.50 | 0.005 | 0.706 | 0.428 | 0.914 | 8 |

| | | | | | | | | | | | | | | | |
|---|---|---|---|---|---|---|---|---|---|---|---|---|---|---|---|
| Q56893 | Flagellar basal body rod protein FlgB | 26.65 | *21.52* | 26.36 | *21.13* | *22.01* | -5.13 | -0.29 | -0.39 | 0.49 | 0.005 | 0.320 | 0.903 | 0.689 | 9 |
| F4N3J0 | Flagellar brake protein YcgR | 26.42 | *21.27* | 26.43 | 20.92 | *21.12* | -5.15 | 0.01 | -0.35 | -0.15 | 0.001 | 0.895 | 0.775 | 0.960 | 9 |
| A0A0E1NK07 | Protein-glutamate methylesterase/glutaminase | 28.57 | 23.37 | 28.41 | 23.87 | 23.98 | -5.19 | -0.15 | 0.50 | 0.61 | 0.004 | 0.367 | 0.408 | 0.406 | 25 |
| Q56894 | Flagellar basal-body rod protein FlgC | 26.94 | *21.53* | 26.74 | *21.39* | *20.86* | -5.42 | -0.21 | -0.14 | -0.66 | 0.001 | 0.522 | 0.726 | 0.682 | 6 |
| A0A0E1N9S9 | Flagellar basal-body rod protein FlgF | 27.14 | *21.57* | 26.81 | *20.50* | *21.73* | -5.57 | -0.33 | -1.07 | 0.17 | 0.001 | 0.248 | 0.256 | 0.651 | 11 |
| Q56892 | Flagella basal body P-ring formation protein FlgA | 26.57 | *20.99* | 26.30 | *20.14* | *20.77* | -5.59 | -0.28 | -0.85 | -0.22 | 0.001 | 0.338 | 0.410 | 0.970 | 4 |
| A0A0E1N9J2 | Putative methyl-accepting chemotaxis protein | 27.87 | 22.26 | 27.71 | 24.31 | 22.02 | -5.61 | -0.16 | 2.05 | -0.24 | 0.000 | 0.457 | 0.021 | 0.217 | 20 |
| A0A0E1NEL1 | RNA polymerase sigma factor FliA | 28.37 | *22.55* | 28.32 | 22.51 | *22.24* | -5.83 | -0.06 | -0.04 | -0.31 | 0.000 | 0.759 | 0.944 | 0.538 | 16 |
| A0A485DM78 | Putative NAD(P)H nitroreductase | 27.65 | 21.81 | 25.71 | 25.37 | 21.66 | -5.84 | -1.94 | 3.56 | -0.15 | 0.001 | 0.063 | 0.155 | 0.991 | 7 |
| F4N332 | Methyl-accepting chemotaxis protein II | 28.22 | *22.27* | 28.08 | *22.97* | *21.87* | -5.95 | -0.14 | 0.71 | -0.39 | 0.000 | 0.750 | 0.269 | 0.313 | 21 |
| A0A0E1ND35 | Flagella biosynthesis protein FliZ | 27.47 | *21.49* | 27.27 | 22.08 | *20.16* | -5.97 | -0.19 | 0.59 | -1.33 | 0.000 | 0.526 | 0.137 | 0.048 | 10 |
| A0A0E1NBJ5 | Flagellar basal-body rod protein FlgG | 27.02 | *21.00* | 26.75 | *22.09* | *20.87* | -6.02 | -0.27 | 1.09 | -0.13 | 0.000 | 0.264 | 0.512 | 0.873 | 7 |
| A0A0E1NC21 | Flagellin lysine-N-methylase | 26.64 | *20.59* | 26.65 | *22.16* | *21.62* | -6.05 | 0.01 | 1.57 | 1.03 | 0.000 | 0.991 | 0.044 | 0.383 | 11 |
| A0A485DNZ4 | Putative chemotaxis protein | 27.93 | *21.87* | 27.85 | *22.01* | *21.60* | -6.07 | -0.08 | 0.14 | -0.27 | 0.001 | 0.695 | 0.627 | 0.897 | 18 |
| A0A0E1NCV6 | Flagellar motor protein MotA | 27.52 | *21.42* | 27.42 | *21.80* | *21.81* | -6.11 | -0.10 | 0.38 | 0.40 | 0.000 | 0.581 | 0.497 | 0.544 | 9 |
| A0A0E1NGJ7 | Lipoprotein | 27.02 | *20.89* | 26.90 | *21.50* | *22.58* | -6.13 | -0.13 | 0.61 | 1.69 | 0.000 | 0.789 | 0.203 | 0.351 | 13 |
| F4N5S4 | Flagellar assembly protein FliH | 28.24 | *22.07* | 27.99 | *20.84* | *20.83* | -6.17 | -0.25 | -1.23 | -1.24 | 0.000 | 0.315 | 0.095 | 0.067 | 10 |
| A0A0E8LW79 | Flagellar L-ring protein | 29.58 | 23.41 | 29.45 | 24.48 | 22.81 | -6.17 | -0.13 | 1.07 | -0.60 | 0.000 | 0.514 | 0.023 | 0.299 | 9 |
| F4N3A1 | Exported Zinc protease | 25.67 | *19.48* | 25.28 | 23.31 | *20.98* | -6.20 | -0.39 | 3.84 | 1.50 | 0.000 | 0.209 | 0.143 | 0.026 | 17 |
| A0A0E1NHX4 | Putative methyl-accepting chemotaxis protein | 28.04 | *21.59* | 27.98 | *21.89* | *21.88* | -6.45 | -0.06 | 0.30 | 0.28 | 0.001 | 0.742 | 0.527 | 0.777 | 11 |
| A0A0E1NEQ8 | Basal-body rod modification protein FlgD | 28.52 | *22.04* | 28.40 | *21.57* | *21.46* | -6.48 | -0.12 | -0.48 | -0.58 | 0.002 | 0.671 | 0.710 | 0.812 | 8 |

| | | | | | | | | | | | | | | | |
|---|---|---|---|---|---|---|---|---|---|---|---|---|---|---|---|
| F4MZ39 | Virulence factor | 28.04 | *21.38* | 27.95 | *22.00* | *20.43* | -6.65 | -0.09 | 0.61 | -0.96 | 0.000 | 0.705 | 0.617 | 0.231 | 20 |
| A0A0E1NLL8 | Flagellar hook-assoc. protein 1 | 28.68 | *21.89* | 28.63 | *22.29* | *21.52* | -6.80 | -0.06 | 0.41 | -0.36 | 0.000 | 0.812 | 0.672 | 0.589 | 18 |
| A0A0H5JLG9 | Flagellar P-ring protein | 28.07 | *20.94* | 27.96 | *20.93* | *22.19* | -7.13 | -0.11 | -0.01 | 1.25 | 0.001 | 0.898 | 0.672 | 0.103 | 12 |
| A0A0E1NGN6 | Methyl-accepting chemotaxis protein | 30.57 | 23.36 | 30.40 | 23.72 | 23.67 | -7.21 | -0.16 | 0.36 | 0.30 | 0.000 | 0.653 | 0.028 | 0.595 | 31 |
| A0A0E8LVG6 | Flagellar motor switch protein FliG | 29.06 | *21.72* | 29.01 | 21.89 | *21.99* | -7.34 | -0.04 | 0.17 | 0.27 | 0.000 | 0.923 | 0.427 | 0.844 | 19 |
| A0A0H3NNT7 | Flagellar motor rotation protein MotB | 26.93 | 19.21 | 26.87 | *20.40* | *19.91* | -7.72 | -0.06 | 1.19 | 0.70 | 0.000 | 0.793 | 0.045 | 0.547 | 18 |
| F4N082 | Chemotaxis protein CheA | 29.27 | *21.46* | 29.04 | 22.57 | 21.23 | -7.80 | -0.22 | 1.11 | -0.24 | 0.000 | 0.242 | 0.344 | 0.552 | 22 |
| A0A0E1NDL7 | Flagellum-specific ATP synthase | 29.19 | *21.20* | 29.12 | *21.36* | *21.35* | -7.99 | -0.06 | 0.16 | 0.15 | 0.000 | 0.796 | 0.824 | 0.535 | 26 |
| A0A0E1NC65 | Flagellar motor switch protein FliM | 28.42 | *20.40* | 28.31 | *21.44* | *20.90* | -8.01 | -0.10 | 1.03 | 0.49 | 0.000 | 0.609 | 0.255 | 0.359 | 17 |
| A0A0E1NHR9 | Flagellar M-ring protein | 29.98 | *21.96* | 29.72 | *22.54* | *21.68* | -8.02 | -0.26 | 0.58 | -0.28 | 0.000 | 0.239 | 0.249 | 0.558 | 33 |
| A0A0H5H5P0 | Putative virulence factor | 28.55 | *20.03* | 28.40 | 21.06 | *22.03* | -8.51 | -0.15 | 1.03 | 2.00 | 0.000 | 0.520 | 0.057 | 0.350 | 18 |
| A0A7T9XZS5 | Tar ligand binding domain-containing protein | 30.26 | *21.66* | 30.12 | *21.23* | *22.79* | -8.60 | -0.14 | -0.43 | 1.13 | 0.000 | 0.511 | 0.486 | 0.774 | 28 |
| A0A0E1NF18 | Methyl-accepting chemotaxis protein | 29.78 | 21.04 | 29.67 | 21.53 | 20.89 | -8.74 | -0.11 | 0.49 | -0.15 | 0.000 | 0.660 | 0.461 | 0.992 | 24 |
| F4N5Q7 | Flagellar hook-assoc. protein 2 | 29.25 | 20.24 | 29.20 | 21.44 | 20.17 | -9.00 | -0.05 | 1.20 | -0.07 | 0.000 | 0.823 | 0.056 | 0.852 | 26 |
| A0A0E1NMS7 | Flagellar hook-length control protein FliK | 29.09 | *20.06* | 28.97 | 22.22 | 19.48 | -9.03 | -0.11 | 2.16 | -0.58 | 0.000 | 0.616 | 0.107 | 0.279 | 21 |
| A0A0H5H4E8 | Putative virulence factor | 29.88 | *20.71* | 29.84 | 19.83 | *21.87* | -9.17 | -0.04 | -0.88 | 1.17 | 0.000 | 0.818 | 0.364 | 0.193 | 43 |
| C9EHF3 | Flagellin | 30.64 | *21.34* | 30.42 | *21.20* | *21.39* | -9.30 | -0.22 | -0.14 | 0.05 | 0.000 | 0.389 | 0.560 | 0.820 | 6 |
| A0A0E1NMC8 | Flagellar hook protein FlgE | 31.19 | *21.83* | 30.89 | 24.52 | *21.71* | -9.36 | -0.30 | 2.69 | -0.12 | 0.000 | 0.182 | 0.007 | 0.955 | 20 |
| C9EHF4 | Flagellin | 33.55 | 22.46 | 33.21 | 23.80 | 24.55 | -11.1 | -0.34 | 1.34 | 2.09 | 0.000 | 0.100 | 0.021 | 0.529 | 40 |

**Table S6: Differential T6SS-dependent secretion of proteins.**

All *Y. enterocolitica* genomic proteins (GenBank accession CP011286.1) with >8-fold up- or downregulation in the secretome of $TsaS_{A578T}$ (indicated as HK* in table) vs. WT, $p<0.01$ in this comparison, and number of detected peptides (# pept.) ≥ 3, and an average of at least one detected peptide per sample are included in the list, and ordered according to their secretion ratio $TsaS_{A578T}$/WT. Yellow background denotes $p < 0.01$. Grey italic intensity values indicate the inclusion of imputed values where no peptide was detected in at least one of the three replicates.

| Uniprot Protein Identifier | Protein | $Log_2$ mean intensity | | | $Log_2$ intensity ratio | | *p* values | |
|---|---|---|---|---|---|---|---|---|
| | | **WT** | **HK*** | **HK* dTssE** | **HK*** | **HK* dTssE** | **HK*** | **HK* dTssE** |
| **A0A0E1NF06** | **Hcp** | ***21.95*** | **35.11** | **31.61** | **13.16** | **-3.50** | **0.000** | **0.005** |
| A0A0E1NJX3 | Putative fimbrial protein | *21.99* | 34.73 | 34.10 | 12.74 | -0.63 | 0.000 | 0.679 |
| A0A0E1NMJ5 | Beta-fimbriae major subunit | *24.52* | 36.89 | 36.59 | 12.37 | -0.30 | 0.002 | 0.687 |
| A0A7U0AUN8 | Fimbrial protein | *23.79* | 35.80 | 35.41 | 12.01 | -0.39 | 0.001 | 0.666 |
| A0A0E1NCZ7 | Beta-fimbriae major subunit | *21.15* | 32.74 | 32.90 | 11.59 | 0.16 | 0.000 | 0.875 |
| A0A0E1NL07 | ClpV | *20.96* | 32.08 | 32.45 | 11.12 | 0.36 | 0.000 | 0.857 |
| A0A0E1NEX4 | FimC | *21.50* | 29.31 | 28.71 | 7.81 | -0.60 | 0.000 | 0.296 |
| A0A0E1NK22 | F5/FimA | *21.08* | 27.87 | 27.34 | 6.78 | -0.53 | 0.000 | 0.505 |
| A0A0H5HSP5 | Beta-fimbriae major subunit | *21.56* | 28.09 | 27.68 | 6.54 | -0.42 | 0.001 | 0.625 |
| A0A0E1NIY0 | F1/FimH | *21.09* | 26.93 | 26.30 | 5.84 | -0.63 | 0.000 | 0.233 |
| F4N500 | Big-1 domain-containing protein | *20.68* | 26.41 | 26.29 | 5.73 | -0.12 | 0.000 | 0.634 |
| A0A0E1NF71 | F4/FimD | *20.71* | 26.28 | 26.07 | 5.57 | -0.21 | 0.001 | 0.682 |
| F4N2N6 | Autotransporter domain-containing protein | *20.58* | 26.09 | 26.19 | 5.51 | 0.10 | 0.000 | 0.845 |
| A0A0E1NJ14 | Fimbrial chaperone | *20.88* | 26.31 | 26.35 | 5.43 | 0.04 | 0.000 | 0.408 |
| A0A0E1NLJ9 | TssC | *21.35* | 26.74 | 26.55 | 5.39 | -0.20 | 0.000 | 0.534 |
| A0A0E1NFI0 | TssB | *21.01* | 25.92 | 26.30 | 4.91 | 0.38 | 0.001 | 0.311 |
| **A0A0E1NK86** | **Tse1** | ***21.46*** | **26.05** | **22.30** | **4.59** | **-3.75** | **0.008** | **0.009** |
| A0A0N9MT58 | VgrG | *20.99* | 25.39 | 25.66 | 4.40 | 0.27 | 0.001 | 0.963 |
| A0A0E1NNA7 | M48 family metallopeptidase | *21.75* | 25.87 | 25.56 | 4.12 | -0.31 | 0.000 | 0.529 |
| A0A0E1NPE5 | XM56_07290 | *20.73* | 24.77 | 24.93 | 4.05 | 0.16 | 0.004 | 0.896 |

| | | | | | | | | |
|---|---|---|---|---|---|---|---|---|
| F4MWF8 | Chaperone protein ecpD | *21.73* | 25.63 | 25.71 | 3.90 | 0.07 | 0.004 | 0.952 |
| A0A0E1NJQ4 | XM56_07405 | *21.48* | 25.06 | 25.01 | 3.58 | -0.05 | 0.003 | 0.851 |
| A0A7U7FXY0 | Biopolymer transport protein ExbB | 24.19 | *21.18* | *21.08* | -3.01 | -0.10 | 0.001 | 0.701 |
| A0A0E1NGN6 | Methyl-accepting chemotaxis protein | 24.89 | *21.37* | *21.41* | -3.52 | 0.04 | 0.004 | 0.732 |
| A0A0H5GIK7 | Peptidoglycan hydrolase FlgJ | 25.38 | *21.59* | *21.84* | -3.79 | 0.25 | 0.001 | 0.817 |
| A0A0E1NF18 | Methyl-accepting chemotaxis protein | 25.18 | *20.73* | *21.27* | -4.45 | 0.54 | 0.000 | 0.145 |
| A0A0E1NMC8 | Flagellar hook protein FlgE | 27.82 | *21.59* | *21.23* | -6.23 | -0.35 | 0.001 | 0.623 |
| A0A0E1N9S9 | Flagellar basal-body rod protein FlgF | 27.90 | *21.13* | *21.06* | -6.77 | -0.07 | 0.001 | 0.703 |
| A0A0H5FM68 | Uncharacterized protein | 28.26 | *21.42* | *21.14* | -6.85 | -0.28 | 0.001 | 0.933 |
| A0A0E1NJX5 | Flagellar hook-associated protein FlgL | 29.27 | *21.99* | *20.56* | -7.28 | -1.42 | 0.000 | 0.002 |
| A0A0E1NBJ5 | Flagellar basal-body rod protein FlgG | 29.24 | *21.41* | *21.29* | -7.83 | -0.12 | 0.000 | 0.698 |
| A0A0E1NEQ8 | Basal-body rod modification protein FlgD | 29.32 | *21.29* | *20.38* | -8.03 | -0.92 | 0.000 | 0.187 |
| A0A0E1NLL8 | Flagellar hook-associated protein 1 | 30.21 | *22.11* | *20.75* | -8.10 | -1.36 | 0.000 | 0.153 |
| A0A0E1NMS7 | Flagellar hook-length control protein FliK | 29.65 | *21.49* | *21.36* | -8.16 | -0.13 | 0.000 | 0.552 |
| Q56894 | Flagellar basal-body rod protein FlgC | 29.91 | *21.54* | *21.98* | -8.37 | 0.44 | 0.000 | 0.387 |
| A0A0E1NFT3 | Flagellar hook-basal body complex protein FliE | 30.12 | *21.40* | *21.39* | -8.72 | -0.01 | 0.000 | 0.868 |
| Q56893 | Flagellar basal body rod protein FlgB | 30.02 | *21.29* | *21.54* | -8.73 | 0.25 | 0.000 | 0.786 |
| C9EHF3 | Flagellin | 32.11 | *23.03* | *20.99* | -9.09 | -2.03 | 0.001 | 0.411 |
| C9EHF4 | Flagellin | 34.09 | 24.54 | 23.12 | -9.55 | -1.43 | 0.004 | 0.855 |
| F4MYX2 | FlxA protein | 31.46 | *21.88* | *21.45* | -9.58 | -0.43 | 0.000 | 0.358 |
| F4N5Q7 | Flagellar hook-associated protein 2 | 31.66 | *21.90* | *21.14* | -9.77 | -0.75 | 0.000 | 0.605 |
| P0C2V6 | Negative regulator of flagellin synthesis | 33.95 | *23.10* | *22.42* | -10.85 | -0.68 | 0.001 | 0.857 |

**Table S7: Strains and plasmids used in this study.**

| Strain | Genotype | Reference |
| --- | --- | --- |
| MRS40 | Wild-type *Y. enterocolitica* E40, $Nal^R$, *ΔblaA* | (Sory et al. 1995) |
| IML421 | MRS40 $yopO_{Δ12-427}$ $yopE_{21}$ $yopH_{Δ11-352}$ $yopM_{23}$ $yopP_{23}$ $yopT_{135}$ | (Iriarte and Cornelis 1998) |
| KP003 | IML421 *tssB-mCherry* | This study |
| AD4626 | KP003 T6SS-positive strain selected in FACS (T6SS*) | This study |
| KG012 | KP003 $tsaS_{A578T}$ | This study |
| KG019 | KG012 $tsaA_{D55N}$ | This study |
| KG028 | KG012 *ΔtsaR* | This study |
| KG020 | KG012 *ΔtssE* | This study |
| NR007 | KG012 *ΔF1-5* | This study |

| Plasmid | Genotype | Reference |
| --- | --- | --- |
| pBAD His B | pBR322-derived expression vector, $Amp^R$ | Invitrogen |
| pKS004 | pBAD::*tsaR* (XM56_07285) | This study |
| pAD875 | pBAD::*tse1* (XM56_08150) | This study |
| pACYC184 | Expression vector | New England Biolabs |
| pAD877 | pACYC184::*tsi1* (XM56_08145) | This study |
| pAD492 | pBAD::EGFP | (Wimmi et al. 2024) |
| pKNG101 | oriR6K sacBR+ oriTRK2 strAB+ (suicide vector for homologous recombination) | (Kaniga et al. 1991) |
| pKNG101::*tssB-mCherry* | Suicide vector for inserting mCherry behind *tssB* (XM56_07355) | This study |
| pKNG101::$TsaS_{A578T}$ | Suicide vector for substituting alanine 578 to threonine in TsaS (XM56_07640) | This study |
| pKNG101::$TsaA_{D55N}$ | Suicide vector for substituting aspartate 55 to asparagine in TsaA (XM56_07645) | This study |
| pKNG101::Δ*tsaR* | Suicide vector for a clean deletion of the *tsaR* ORF (XM56_07285) | This study |
| pKNG101::Δ*tssE* | Suicide vector for a clean deletion of the *tssE* ORF (XM56_07410) | This study |
| pKNG101::ΔF1 | Suicide vector for deleting F1 in YeT6SS/T1F operon 1 | This study |
| pKNG101::ΔF2-5 | Suicide vector for deleting F2-5 in YeT6SS/T1F operon 2 | This study |

**Table S8: Oligonucleotides used in this study.**

| Oligo name | Sequence (5’ → 3’) |
| --- | --- |
| AD512 GFP_fwd | GACTTCATGAGCGTGAGCAAGGGCGAGGAG |
| AD513 GFP_rev | GACTGAATTCTTACTTGTACAGCTCGTCCATGC |
| AD1057 tssB-mCherry_1_fwd | GACTGGGCCCGAAAGCAATGAAACCACGAGT |
| AD1058 tssB-mCherry_1_rev | ACTGAGATCTACCACCAGAGCCGCCCGACCCACCCTGTGGAGCATCAGCAGCG |
| AD1059 tssB-mCherry_2_fwd | GGCGGCTCTGGTGGTAGATCTCAGTGGTCTCCAATTGCCACAGTAAGATTGATTAAGAAGAGAA |
| AD1060 tssB-mCherry_2_rev | GACTTCTAGACCAGGCACTTTCCAGAGACT |
| AD1061 ΔtssE_1_fwd | GACTGGGCCCCGCTGATGTTCAATTAATGACGA |
| AD1062 ΔtssE_1_rev | AACTAACGCGCGTTAATTAGCCTGTTCGTCAAATCCA |
| AD1063 ΔtssE_2_fwd | CAGGCTAATTAACGCGCGTTAGTTAAAGAGGT |
| AD1064 ΔtssE_2_rev | GACTTCTAGATGTTCTCACCAGATGACCGT |
| AD1145 tsaR_fwd | GACTCCATGGGGTTAAGTGTAGCGATTACAACCCA |
| AD1146 tsaR_rev | GACTGAATTCAGATACAAATGAAAACGGCTTCT |
| AD1557 ΔF2-5_1_fwd | GACTGGGCCCCTGTTAACCAGCAATGTGGGTAG |
| AD1558 ΔF2-5_1_rev | CTCTATACCAGCAGTTGCTCTAACGACAGTACCATTTGAGGCTGC |
| AD1559 ΔF2-5_2_fwd | GCAGCCTCAAATGGTACTGTCGTTAGAGCAACTGCTGGTATAGAG |
| AD1560 ΔF2-5_2_rev | CATGCTCTAGACGCTATATTCAGTCGCAGCAGCG |
| AD1566 ΔF1_2_rev | GCTCTAGACGAAGAAGGTGCATTGGAAGAAGCCAC |
| AD1579 ΔF1_1_fwd | GACTGGGCCCGGTAAAAGGCGTGGACATC |
| AD1580 ΔF1_1_rev | GTAGTTAGCCATGACAAGGACGCTCAATATCGCCAGTGCGACAC |
| AD1581 ΔF1_2_fwd | GTGTCGCACTGGCGATATTGAGCGTCCTTGTCATGGCTAACTAC |
| AD2238 tse1_fwd | TATAGGTCTCCCATGAGTCTTAGCTTGCCCGG |
| AD2239 tse1_rev | TATACTCGAGACGGTAATTGATTTCATTTCTTATTCTCCT |
| AD2241 tsi1_fwd | GACTGGATCCTTGACTGATCATGAAATCAATTACCGTACCTGTAAGC |
| AD2242 tsi1_rev | GACTGTCGACGCCAGCCAACAGAAGTTTACTT |
| AD2441 tsaS_A578Tsubs_fwd | TATAGGGCCCTGATGGCATTTGCTATCAGCC |
| AD2442 tsaS_A578Tsubs_rev | ATATTCTAGAAGCCAGCCACCGAGC |
| AD2488 tsaA_D55Nsubs_1_fwd | GTGGGGCCCGCATCGGCAGTTGCG |
| AD2489 tsaA_D55Nsubs_1_rev | TTGGCAGTTCAATATTGATAATAACCA |
| AD2490 tsaA_D55Nsubs_2_fwd | TGGTTATTATCAATATTGAACTGCCAA |
| AD2491 tsaA_D55Nsubs_2_rev | CTCTCTAGAACAACAAACGAGCCCGATT |
| AD2517 ΔtsaR_1_fwd | GTGGGGCCCGTACAGTCCATCGTATTACTGCC |
| AD2518 ΔtsaR_1_rev | TAAGGGACATTTAAATTTGCAATGTATTGCCCGCA |
| AD2519 ΔtsaR_2_fwd | ACATTGCAAATTTAAATGTCCCTTATTTTTACTCACTATCCT |
| AD2520 ΔtsaR_2_rev | CTCTCTAGAATTTGATAATCTGCATTGTTCATAGTTGAG |

### Supporting Information References


Iriarte, Maite, and Guy R. Cornelis. 1998. “YopT, a New Yersinia Yop Effector Protein, Affects the Cytoskeleton of Host Cells.” *Molecular Microbiology* 29 (3): 915–29. https://doi.org/10.1046/j.1365-2958.1998.00992.x.

Kaniga, K., I. Delor, and G. R. Cornelis. 1991. “A Wide-Host-Range Suicide Vector for Improving Reverse Genetics in Gram-Negative Bacteria: Inactivation of the blaA Gene of Yersinia Enterocolitica.” *Gene* 109 (1): 137–41. https://doi.org/10.1016/0378-1119(91)90599-7.

Saha, Chayan Kumar, Rodrigo Sanches Pires, Harald Brolin, Maxence Delannoy, and Gemma Catherine Atkinson. 2021. “FlaGs and webFlaGs: Discovering Novel Biology through the Analysis of Gene Neighbourhood Conservation.” *Bioinformatics* 37 (9): 1312–14. https://doi.org/10.1093/bioinformatics/btaa788.

Sory, Marie-Paule, A. Boland, I. Lambermont, and Guy R. Cornelis. 1995. “Identification of the YopE and YopH Domains Required for Secretion and Internalization into the Cytosol of Macrophages, Using the cyaA Gene Fusion Approach.” *Proceedings of the National Academy of Sciences of the United States of America* 92 (26): 11998–2002.

Wimmi, Stephan, Moritz Fleck, Carlos Helbig, et al. 2024. “Pilotins Are Mobile T3SS Components Involved in Assembly and Substrate Specificity of the Bacterial Type III Secretion System.” *Molecular Microbiology* 121 (2): 304–23. https://doi.org/10.1111/mmi.15223.
